# Positive assortment can impair the evolution of public goods

**DOI:** 10.64898/2026.11.30.770341

**Authors:** Marco Archetti

## Abstract

Positive assortment, the tendency of cooperators to interact with each other, is the standard explanation for cooperation: kin selection and spatial structure both work by bringing cooperators together, and relatedness is the usual measure of how much they do. This view rests largely on models with linear benefits, in which every act of cooperation has the same effect. Most biological public goods, however, are nonlinear: their benefit requires a minimum number of producers, levels off, or becomes harmful in excess. I show that for such goods assortment can hinder cooperation, and give an exact condition for when it does. Even when every additional producer increases the benefit, higher relatedness can work against cooperation when groups are founded by a few individuals or, in social insects, by a queen with few mates: if the good needs a minimum share of producers, one founder fewer makes invasion harder or lowers the stable frequency of producers, without eliminating them. It cannot when groups are clonal or grow by reproduction and immigration; but the same relatedness then sustains very different costs, in proportion to relatedness in the first case and to its square root in the second. When the good is harmful in excess, assortment can reduce cooperation even when more production would be best for the group, or increase it beyond what is best. Relatedness alone therefore does not predict how much cooperation evolves: one also needs to know how the benefit changes with the number of producers and how groups form.

**Significance Statement:** Cooperation is thought to evolve more easily when cooperators live together, as relatives or in clusters of cells, and relatedness measures how much they do. This idea comes from models in which every act of help adds the same benefit. Many goods differ: microbial enzymes and tumour growth factors work only when enough cells produce them, and some become harmful when too many do. Then living together can make cooperation rarer, even when every additional producer helps, or push it beyond what is good for the group; where it helps, equal relatedness can sustain very different costs. Relatedness alone cannot predict the outcome: it also matters how the benefit depends on the number of producers and how groups form.

## Introduction

That positive assortment promotes cooperation is one of the most widely shared ideas in social evolution (1–5). Kin selection, limited dispersal and spatial structure all work because they make cooperators interact with other cooperators more often than random grouping would, so that the benefits of cooperation fall disproportionately on cooperators. The idea is stated for cooperation in general, but it was established mostly in additive games such as the prisoner’s dilemma, in which every act of cooperation costs a fixed amount and benefits others by a fixed amount. In these games pairwise relatedness summarizes population structure, and more of it always helps cooperation unless relatives compete with each other (1, 6–8).

Many public goods are not additive. Their benefit often requires a minimum number of producers, levels off when producers are many, or both (Fig. 1B): digestive enzymes and siderophores secreted by microbes, growth factors produced by cancer cells, cooperative hunting, group defence and alarm calls in animals, and collective action in human groups (9–13). With such benefits cooperation does not need assortment: producers and non-producers can coexist in groups formed at random. This was shown in population genetics fifty years ago (9, 14) and again in evolutionary game theory (13, 15–18), where the gradient of selection turned out to be a polynomial in Bernstein form whose coefficients are the gains from switching from defection to cooperation (19–21). This made the games analytically tractable for any shape of the benefit, where before only special cases had been solved, and it is what makes the present analysis of assortment possible.

**Fig. 1.**
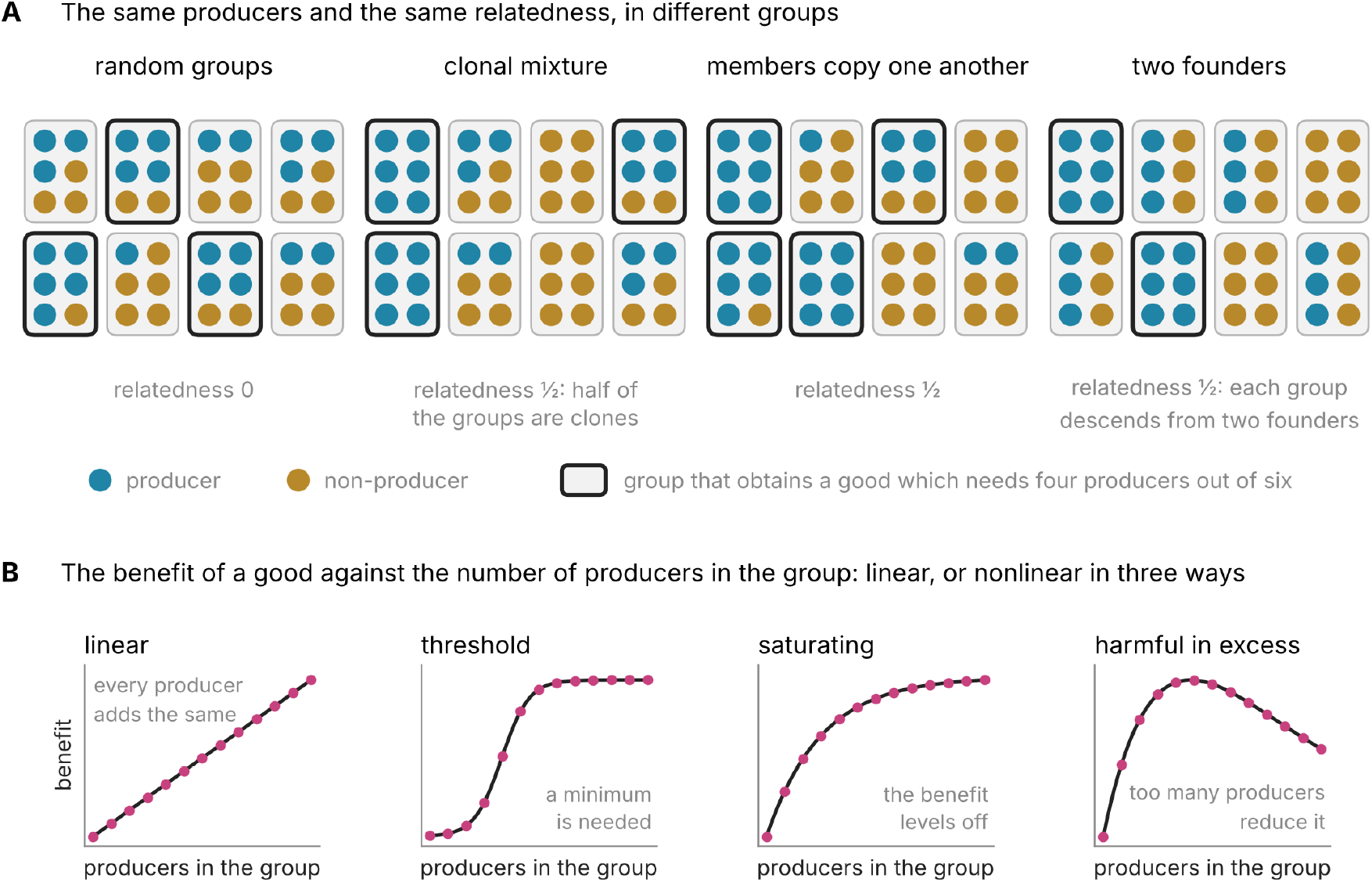
Relatedness does not say how groups are formed, and benefits are seldom linear. (A) Eight groups of six in a population in which half of the individuals are producers, formed in four ways (a drawing: the numbers of groups of each composition are whole numbers close to the frequencies of each structure). In random groups relatedness is zero. In the other three it is ½: in a clonal mixture half of the groups are clones and the others are formed at random; in beta-binomial groups members copy one another’s type; with two founders each group consists of the offspring of two individuals. The same producers, at the same relatedness, are distributed differently, and a good that needs four producers out of six (outlined groups) reaches different numbers of groups. (B) Four shapes of the benefit of a public good against the number of producers in the group. With a linear benefit every producer adds the same amount; with the others the amount depends on how many producers the group already has, and so on how producers are distributed among groups.

That assortment is not needed does not tell us whether it helps. A line of population-genetic work asked exactly this. Levitt (22) noted that with nonlinear fitness functions altruism could be stable among half sibs but not among full sibs. Karlin and Matessi (23–25) showed, in kin groups with diploid genetics, that higher relatedness can make altruism harder to evolve, violating what they called the Hamilton Property, and Matessi (26) explained why: with nonlinear fitness, the averages of the benefit and the cost of altruism depend on relatedness. These results concerned increasing benefits defined on large groups, explicit genetics, and only invasion and fixation, and their definition of altruism excluded thresholds and goods that are harmful in excess. They did not change the common view. Inclusive-fitness models of mixed strategies cannot show the effect: there relatedness multiplies averages whose weights do not depend on it, so it always helps as long as an extra producer never lowers the payoff of the others (27). Models of pure strategies under weak selection can, through higher-order association (28), but have not asked when assortment helps. Isolated exceptions have been found in particular settings: spatial structure can inhibit cooperation in the snowdrift game (29) and in multiplayer games on lattices (30). But these are limited to specific games and structures, the second only in simulations. None gives exact, general conditions for when assortment helps a public good and when it hinders it.

Here I show that assortment can hinder cooperation when public goods are nonlinear, and derive exact, general conditions for when it does. Selection on producers can be written as a sum over the steps of the benefit, each weighted by how much being a producer raises the chance that one’s group reaches that step; in random groups these weights are the Bernstein polynomials. Assortment changes the weights, and it can never reduce cooperation, for any benefit that never decreases, if and only if it raises every weight. Clonal groups and groups that grow by reproduction and immigration always meet this condition. Groups founded by a few individuals, and colonies of a queen with few mates, need not: there higher relatedness can work against cooperation even when every additional producer helps. For a good that needs a minimum share of producers, one founder fewer moves one of the two equilibria against producers, raising the frequency they must reach to spread or lowering the frequency at which they settle, though it never eliminates them. When the good is harmful in excess, assortment can eliminate producers or push production beyond what is best for the group. And where assortment helps, relatedness does not say by how much: the largest cost that a threshold good can bear grows in proportion to relatedness in clonal groups, but with its square root when relatedness is spread over all groups, which can be several times more. Relatedness alone is therefore not a reliable guide.

## Results

### Selection is a weighted sum of the steps of the benefit

A large population contains producers (cooperators) at frequency *x*. Individuals form groups of size *n*; a group with *j* producers gives each member a benefit *b*(*j*), and each producer pays a cost *c*. I write Δ*b*_j_ = *b*(*j* + 1) − *b*(*j*) for the increments of the benefit. Group members are exchangeable, so population structure is described by the distribution of the number of producers in a group. Pairwise relatedness *r* is the correlation between the types of two members of a group, and the probabilities that three or more members share a type give higher-order association (28). In most models of group formation the number of producers is a mixture of binomials (31): a local frequency *p* is drawn from a distribution with mean *x*, each member is a producer with probability *p*, and *r* = Var(*p*)/[*x*(1 − *x*)]. The results below do not require this. Let *K*_C_ and *K*_D_ be the numbers of producers among the *n* − 1 partners of a producer and of a non-producer. Under the replicator dynamics, d*x*/d*t* = *x*(1 − *x*)Δ(*x*), with gradient of selection

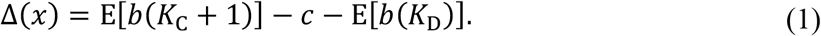

I use three families of population structure with the same mean *x* (Materials and Methods): clonal mixtures, in which a fraction *r* of groups are clones and the rest are formed at random; beta-binomial groups, formed as in a Pólya urn, in which members copy each other’s type, with relatedness ρ; and founder groups, started by *f* individuals and made of their offspring, with relatedness 1/*f*, the model of Cohen and Eshel (9) (Fig. 1A).

Writing the benefit as a sum of steps shows that, for any exchangeable population structure (*SI Appendix*, Proposition 1),

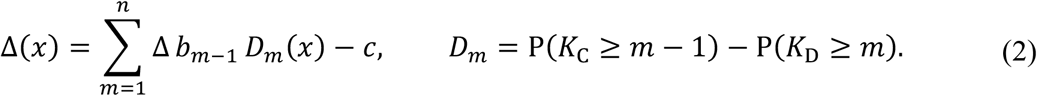

The weight *D*_m_ is the increase, due to being a producer, in the probability that one’s group has at least *m* producers. In random groups it is the Bernstein basis polynomial *p*_m−1,n−1_(*x*), the probability of being pivotal, and Eq. 2 is the Bernstein form of the gradient (19–21). The weights sum to 1 + (*n* − 1)*r*, so for a linear benefit Eq. 2 is Hamilton’s rule for a public good. With a nonlinear benefit, assortment changes not only the total weight but also how it is spread over the increments: this is Matessi’s observation (26) in exact form.

### An exact criterion for when assortment helps

This gives an exact criterion. Compare two population structures with the same frequency of producers. The first selects more strongly for producers than the second, for every benefit that never decreases and every cost, if and only if it gives every weight *D*_m_ at least as large a value (*SI Appendix*, Theorem 1).

The proof is one line in each direction: Eq. 2 gives the sufficiency, and a threshold benefit, *b*(*j*) = 1 for *j* ≥ *m* and 0 otherwise, gives the necessity. The theorem does not require the cost of producing to be positive at every group composition, so it covers thresholds and the volunteer’s dilemma, in which the good requires a minimum number of volunteers and a pivotal producer gains from producing. The familiar intuition, that the partners of producers are more cooperative and those of non-producers less so, is sufficient but not necessary: beta-binomial groups meet the criterion at every relatedness although these partners are not stochastically ordered in most cases (2,103 of 3,000 random comparisons; *SI Appendix*). When the criterion holds along a family of structures, the frequencies at which producers increase can only expand, stable mixtures move up, tipping points move down, and whole trajectories are ordered (*SI Appendix*, Corollary 1).

Clonal mixtures and beta-binomial groups meet the criterion at every level of relatedness. In clonal mixtures *D*_m_ = *r* + (1 − *r*)*p*_m−1,n−1_(*x*). In beta-binomial groups, with *s* = (1 − ρ)/ρ, the gradient has the closed form

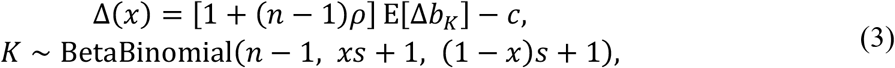

Hamilton’s factor times an average of the increments with weights that depend on relatedness, and every *D*_m_ increases strictly with ρ (*SI Appendix*, Propositions 2 and 3). So in these structures more assortment never reduces cooperation when the benefit never decreases, whether it is a threshold, an S-shaped curve or a saturating one. Assortment raises every weight, and most, in relative terms, those of the compositions far from the typical one (Fig. 2 *A* and *B*), and it does so at every frequency of producers (Fig. 2 *C* and *D*). In random groups the weights vanish as groups grow; with assortment they do not: in clonal mixtures every weight approaches *r*, and in beta-binomial groups the weights approach a profile that does not depend on group size (Fig. 2 *E* and *F*).

**Fig. 2.**
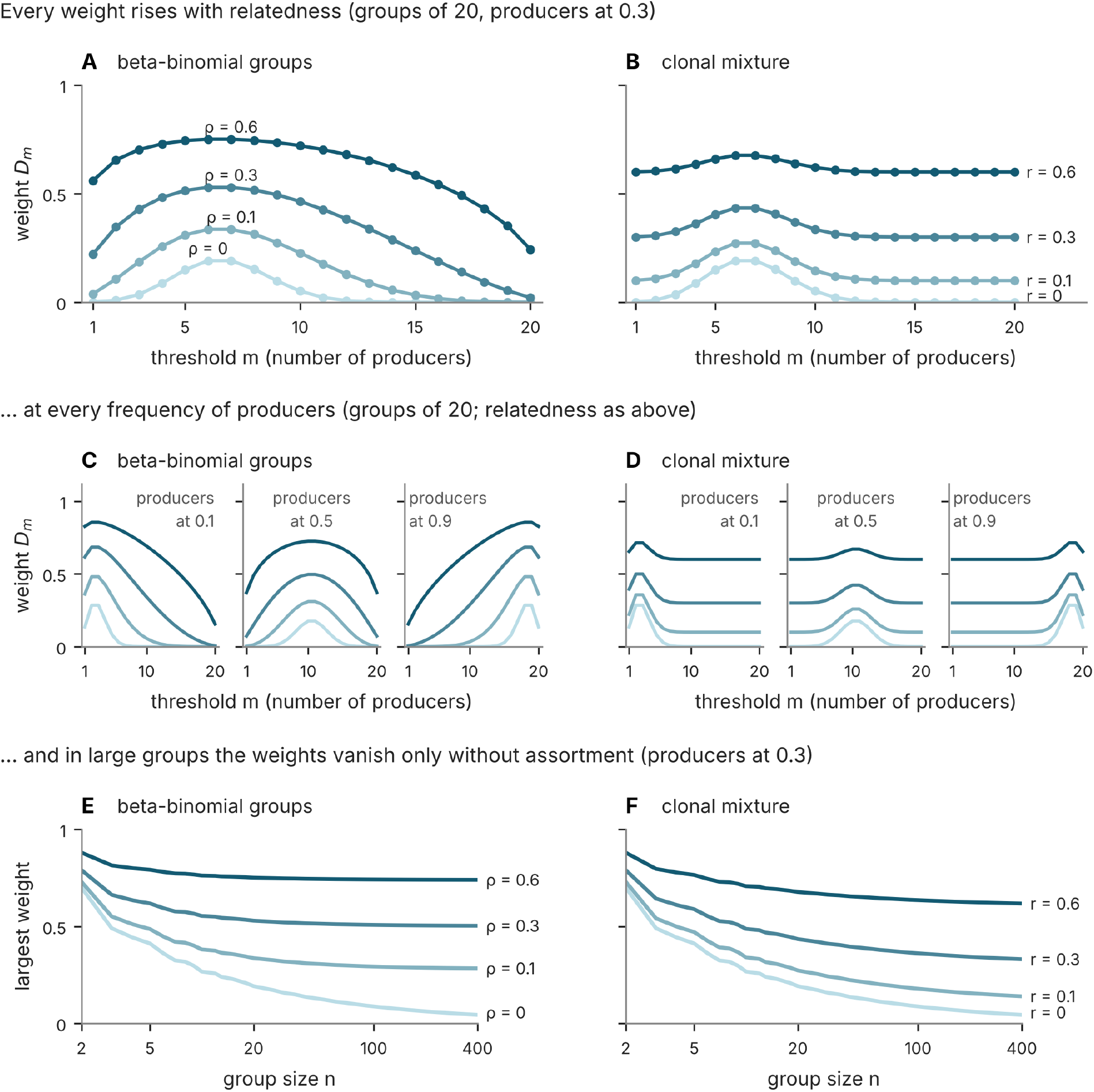
Weights *D*_m_ of the increments of the benefit in the gradient of selection (Eq. 2), in beta-binomial groups with relatedness ρ (left) and in clonal mixtures with a fraction *r* of clonal groups (right). (*A*, *B*) Weights for *n* = 20 and *x* = 0.3. In random groups (ρ = *r* = 0) the weights are the Bernstein basis. All weights rise with assortment, and tend to 1 as relatedness tends to 1. (*C*, *D*) The same at three other frequencies of producers, *x* = 0.1, 0.5 and 0.9; curves as in *A* and *B*. (*E*, *F*) The largest of the weights against group size, for *x* = 0.3 and the same four levels of relatedness. In random groups it falls as the inverse square root of group size (0.41, 0.19, 0.09 and 0.04 in groups of 5, 20, 100 and 400); in beta-binomial groups it approaches a positive limit, and in clonal mixtures it approaches *r*.

### Higher relatedness can hurt in groups founded by a few individuals

Assortment can also hurt, and the more surprising of the two ways in which it does comes first: the benefit never decreases, so more producers always help, yet higher relatedness can select less strongly for them. Founder groups are the natural case in which the criterion fails even though the benefit never decreases. With *n* = 40 and *x* = 0.3, for example, the weight *D*_25_ falls by 0.011 when the number of founders goes from three to two. The reason is clearest in large colonies. If *b*(*j*) = φ(*j*/*n*), with φ continuous at the points *j*/*f*, then as *n* → ∞ (*SI Appendix*, Proposition 7)

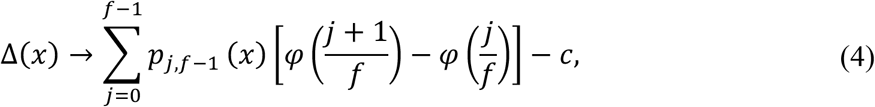

the gradient of a well-mixed game with *f* players: each founder lineage acts as one player. Fewer founders mean higher relatedness, but also a smaller game played on a coarser grid. For a smooth benefit this helps cooperation; for a steep one it need not, because the threshold falls between different grid points (Fig. 3). Suppose the good needs just under two thirds of the group to be producers (Fig. 3*A*). With three founders, a producer’s group reaches this if at least one of the other two founders is a producer, and a non-producer’s group only if both are; with two founders, a producer’s group reaches it only if the other founder is a producer, and a non-producer’s group never does. When fewer than half of the population are producers, the producer’s advantage is smaller with two founders than with three, although relatedness is higher. The advantage is 2*x*(1 − *x*) with three founders and *x* with two (Fig. 3*B*), so when producers are rare it is half as large at the higher relatedness.

**Fig. 3.**
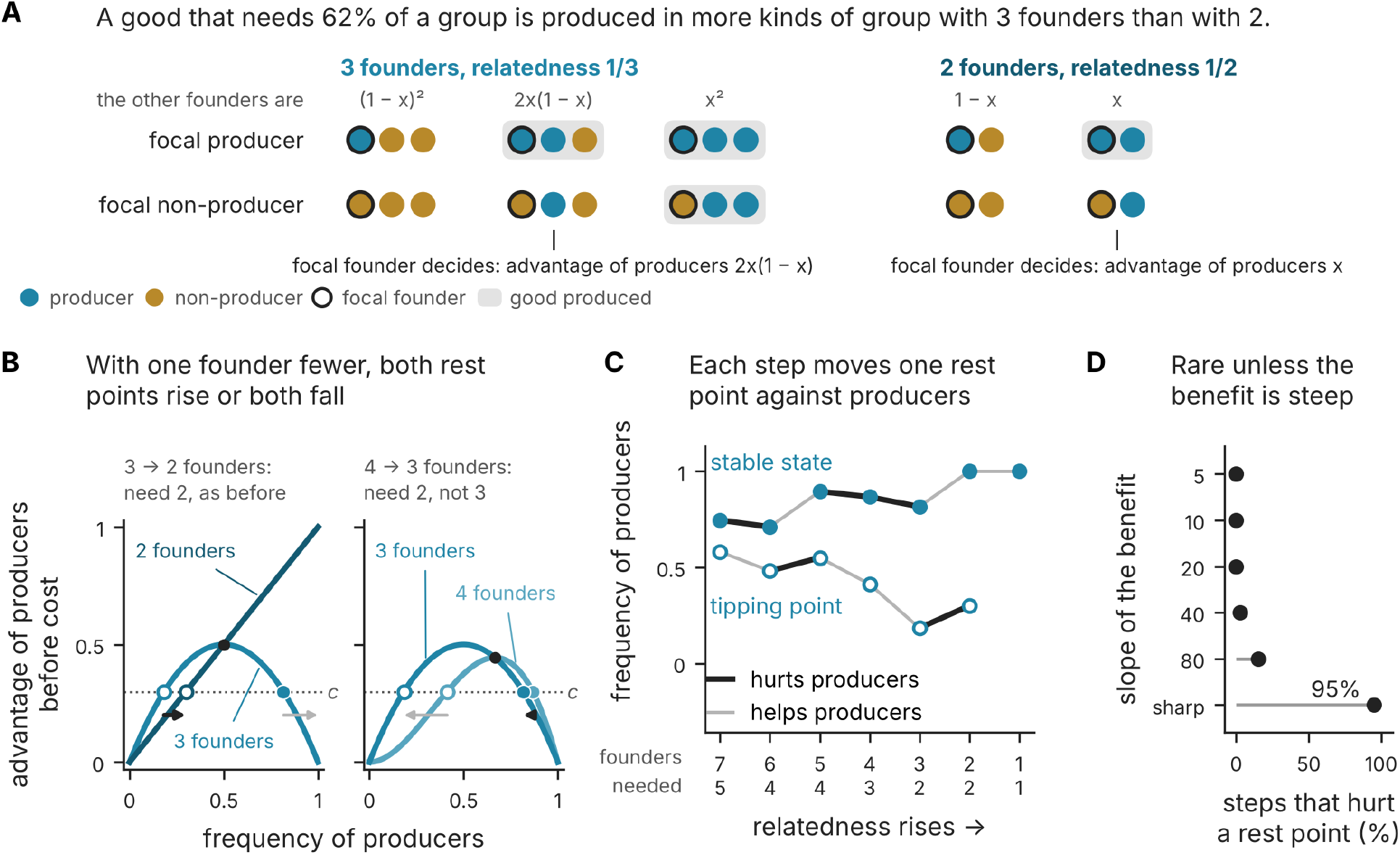
Higher relatedness can weaken selection for producers when the benefit never decreases. (A) A good that is produced when at least 62% of a large group are producers (just under two thirds): the groups of a focal producer and of a focal non-producer for each composition of the other founders (with its probability at producer frequency *x*), with three founders and with two. (B) Advantage of producers before the cost (the sum in Eq. 4) for consecutive numbers of founders, for a threshold at 62% of the group. Left: three founders and two, which both need two producer founders. Right: four founders, which need three, and three, which need two. Dotted line: *c* = 0.3. Open circles: tipping points; filled circles: stable mixtures (with two founders, producers fix above the tipping point). Black dot: the only frequency at which the two curves meet, where the advantage with the larger number of founders is largest. Arrows: change of each rest point with one founder fewer, dark when it is against producers. (*C*) Stable state (filled) and tipping point (open) for seven to one founders, same threshold and cost, with the number of producer founders that the good needs. With eight or more founders producers are lost; with one they increase from any frequency. Dark segments: one founder fewer lowers the stable state or raises the tipping point. (*D*) Share of comparisons between consecutive numbers of founders (2–30) in which one founder fewer did so, for logistic benefits by slope and for a sharp threshold (midpoints 0.2–0.8, *c* = 0.02–0.2; 363–503 comparisons for each slope, and for the sharp threshold the 316 in which the threshold is not a multiple of 1/*f* or 1/(*f* − 1)).

With a threshold at 62% of the group, going from three founders to two raises the tipping point from 0.18 to 0.30, going from five to four lowers the stable frequency of producers from 0.90 to 0.87, and going from six to five raises the tipping point from 0.48 to 0.55 (Fig. 3*C*). Over logistic benefits with slope σ, one founder fewer lowered the stable mixture in 45 of 2,255 comparisons and raised the tipping point in another 45 of the 1,792 with a tipping point for both numbers of founders, never eliminating producers, and all 90 cases had *f* − 1 < σ/(2 ln 9): the benefit must rise from 10% to 90% of its range within less than one founder’s share of the group. For a sharp threshold this always holds, and the effect follows a rule (*SI Appendix*, Proposition 8). The advantage of producers with *f* founders and with *f* − 1 founders is the same at only one frequency, the one at which it is largest with *f* founders, which lies between the tipping point and the stable mixture. If the good needs as many producer founders with one founder fewer as it did before, both rest points rise, so the tipping point moves against producers; if it needs one fewer, both fall, so the stable mixture does (Fig. 3*B*). One founder fewer therefore moves exactly one of the two rest points against producers (Fig. 3*C*), the stable mixture in a share of the steps that equals, in the long run, the threshold as a fraction of the group, and the tipping point in the others; it can only help when one producer founder is enough or when every founder must be a producer. In a scan of sharp thresholds the rule held in all 300 comparisons to which it applies, and in 16 others, in which one producer founder was enough or every founder had to be a producer, one founder fewer moved neither rest point against producers (Fig. 3*D*). The changes are small, with a median of 0.009 and a maximum of 0.09 in the frequency of producers. The rule does not cover a threshold that is an exact multiple of one founder’s share of the group, 1/*f* or 1/(*f* − 1): a large group with just that many producer founders then reaches the threshold only half the time (*SI Appendix*, section S6). In the scan this was so in 191 further comparisons, and one founder fewer moved a rest point against producers in 80 of them, again without eliminating producers. The colonies must also be large, because sampling members from the founders smooths the step: the smallest colony in which a weight falls when one founder is removed has 36 members for three founders against two, and about 24 more for each additional founder. For every colony size, founder groups are exactly a game with *f* players and modified gains, so they have at most *f* − 1 interior rest points (*SI Appendix*, Proposition 10).

The mechanism is not limited to groups founded by a few individuals: it applies whenever the composition of large groups is set by a few lineages. In social insects, the workers of a colony are daughters of one queen and of the males she mated with, and fewer mates mean higher relatedness among workers. In a haplodiploid model (*SI Appendix*), monogamy never did worse than two mates for any threshold benefit, but from three mates down one mate fewer could raise the tipping point or lower the stable mixture. With a threshold at 76% of the workers and a cost of 0.2, for example, the tipping point is 0.51 with three mates and 0.57 with two in colonies of 5,000 workers; the effect appears from about 600 workers, and for smooth benefits only when they are very steep. Assortment generated by group fission, in contrast, met the criterion in every case examined: when groups grow and split at random, with or without immigration, no weight fell (*SI Appendix*). Impairment with a benefit that never decreases therefore has specific requirements, a steep benefit and large groups whose composition is set by a few lineages, as in colonies founded by a few individuals or by a queen with few mates, nests with several foundresses, and infections or metastases seeded by a few cells. Where these are met it is the usual effect of one founder fewer and not an exception, but it changes the strength of selection and the position of the rest points; it did not eliminate producers.

### Assortment can reduce cooperation when the good is harmful in excess

That too much of a good thing is harmful is not surprising; what is not obvious is how assortment acts before that limit. When the good works best with an intermediate number of producers, some increments are negative, and assortment raises their weights too. As relatedness tends to 1, every weight tends to 1 and Δ → *b*(*n*) − *b*(0) − *c* (*SI Appendix*, Proposition 5): complete assortment keeps cooperation only if a group of producers is fitter than a group of non-producers. In clonal mixtures this comparison decides the effect of assortment at every level: at every interior rest point, and for every *r* < 1 (*SI Appendix*, Theorem 2),

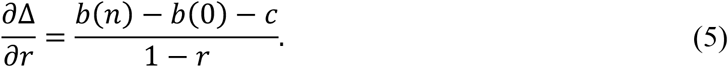

Hence if *b*(*n*) − *c* < *b*(0), more assortment moves every stable mixture down and every tipping point up, until they merge or reach the boundary and cooperation is lost; if *b*(*n*) − *c* > *b*(0), it does the opposite. A single comparison, which can be measured with pure cultures, thus decides the direction of the effect at every level of assortment, not only at complete assortment. In beta-binomial groups the effect is local: assortment adds most weight to the increments far from the typical composition (*SI Appendix*, Proposition 6), so weak assortment can help and stronger assortment hurt: the direction of the effect cannot be read from its end points.

Fig. 4 shows three examples. For a good that works only with 3–5 producers in groups of 12, clonal assortment lowers the stable mixture and raises the tipping point until cooperation is lost near *r* = 0.82; in beta-binomial groups the tipping point disappears at weak assortment, but the stable frequency of producers falls from 0.31 to 0.26 at ρ = 0.5 and to 0.20 at ρ = 0.7. For a benefit that peaks and then declines mildly, with *b*(*n*) − *b*(0) > *c*, assortment raises the frequency of producers, up to fixation. For a benefit that declines strongly, clonal assortment eliminates producers just above *r* = 0.9, and in beta-binomial groups their frequency first rises slightly (0.295 to 0.314 at ρ = 0.3) and then falls (0.24 at ρ = 0.9).

**Fig. 4.**
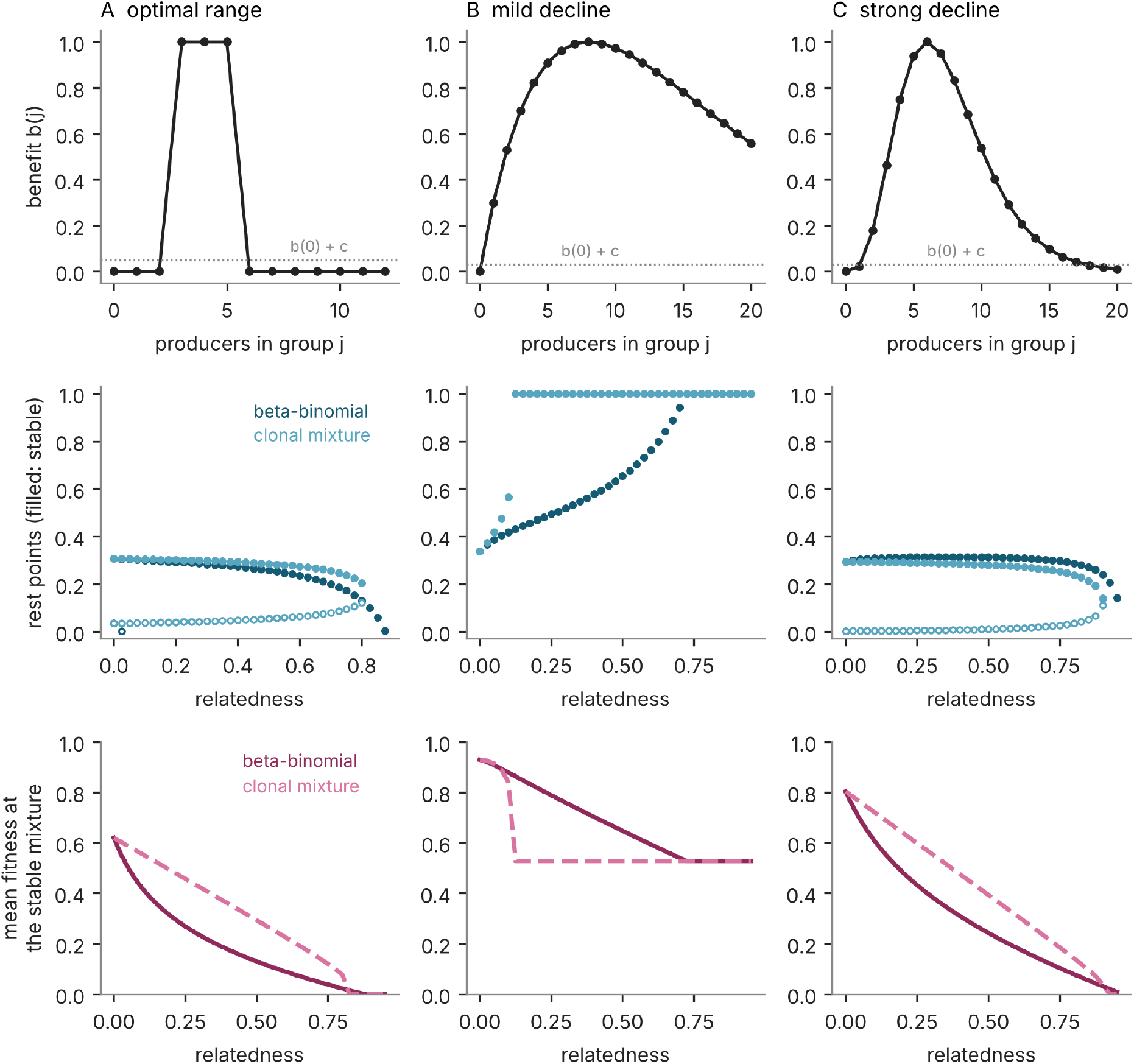
Benefits that decline beyond an optimum. Top: the benefit *b*(*j*); the dotted line is *b*(0) + *c*. Middle: rest points against relatedness in beta-binomial groups (dark blue) and clonal mixtures (light blue); filled symbols are stable, open symbols unstable. Bottom: mean fitness at the stable mixture, beta-binomial (solid) and clonal (dashed). (*A*) Good effective only with 3–5 producers out of 12, *c* = 0.05. (*B*) Mild decline: Ricker benefit *b*(*j*) = (*u*/*u*\*)^k^ exp[*k*(1 − *u*/*u*\*)], *u* = *j*/*n*, with *k* = 1, *u*\* = 0.4, *n* = 20, *c* = 0.03; in beta-binomial groups *x* = 1 is stable from ρ ≈ 0.72, with the dark symbols under the light ones. (*C*) Strong decline: *k* = 4, *u*\* = 0.3, *n* = 20, *c* = 0.03.

Mean fitness falls with assortment in all three examples: from 0.62 to 0.13 (ρ = 0.5), from 0.93 to 0.53 and from 0.80 to 0.03 (ρ = 0.9). In the second example assortment raises the frequency of producers and lowers mean fitness: more cooperation makes everyone worse off. In random groups the slope of mean fitness at a stable mixture is (*n* − 1)*c* > 0, so more producers would raise mean fitness, and in this sense selection stops short. In clonal mixtures the slope at a rest point is (*n* − 1)[*c* − *r*(*b*(*n*) − *b*(0))] (*SI Appendix*, Proposition 9): when *r*[*b*(*n*) − *b*(0)] > *c*, fewer producers would raise mean fitness, and selection overshoots.

Goods harmful in excess are not hypothetical. Invertase in yeast yields most growth when producers and non-producers coexist (32); the acidity produced by glycolysis helps cancer cells but poisons them in excess (33); and virulence factors can kill a host before the pathogen is transmitted. With the self-poisoning benefit of the Warburg effect (33) (*SI Appendix*), glycolytic cells settle at 0.32 in random groups. Clonal assortment eliminates them already by *r* ≈ 0.06. In beta-binomial groups weak assortment helps (0.39 at ρ = 0.05), but stronger assortment lowers their frequency (0.30 at ρ = 0.3, 0.17 at ρ = 0.5) and eliminates them near ρ = 0.63, while the mean fitness of the tumour cells, after a slight rise under very weak assortment, falls from 0.93 to 0.17.

### The same relatedness can sustain very different costs

Even where assortment always helps, relatedness does not say by how much. Consider a good that is produced only if at least a fraction *h* of the group are producers, with a benefit of 1. Its gradient is the weight on that single step minus the cost, so producers can persist only if the cost is below the largest value that the weight takes, *c*_max_. In a clonal mixture this is exactly *r* + (1 − *r*)*M*, where *M* ≈ 1/√(2π(*n* − 1)*h*(1 − *h*)) is its value in random groups, so in large groups *c*_max_ tends to *r*. In beta-binomial and founder groups it is close to 1/√(2π*n*_e_*h*(1 − *h*)), with *n*_e_ = 1/[*r* + (1 − *r*)/(*n* − 1)], and in large groups it tends to √(*r*/(2π*h*(1 − *h*))): it grows with the square root of relatedness (Fig. 5*A*; *SI Appendix*, section S6.3). With *h* = 0.3, groups of 400 and *r* = 0.02, the largest cost is 0.063 in a clonal mixture and 0.131 in beta-binomial groups or with 50 founders. In large groups with *r* = 0.01 it is 0.010 in a clonal mixture against 0.087 in both, almost nine times higher. In groups of 100 the difference is smaller, because random groups already sustain a cost of 0.087, but it remains: with *r* = 0.01 the largest cost is 0.096 in a clonal mixture and 0.123 in beta-binomial groups or with 100 founders (Fig. 5*B*). Relatedness spread over the members of every group sustains much higher costs than the same relatedness concentrated in a few clonal groups.

**Fig. 5.**
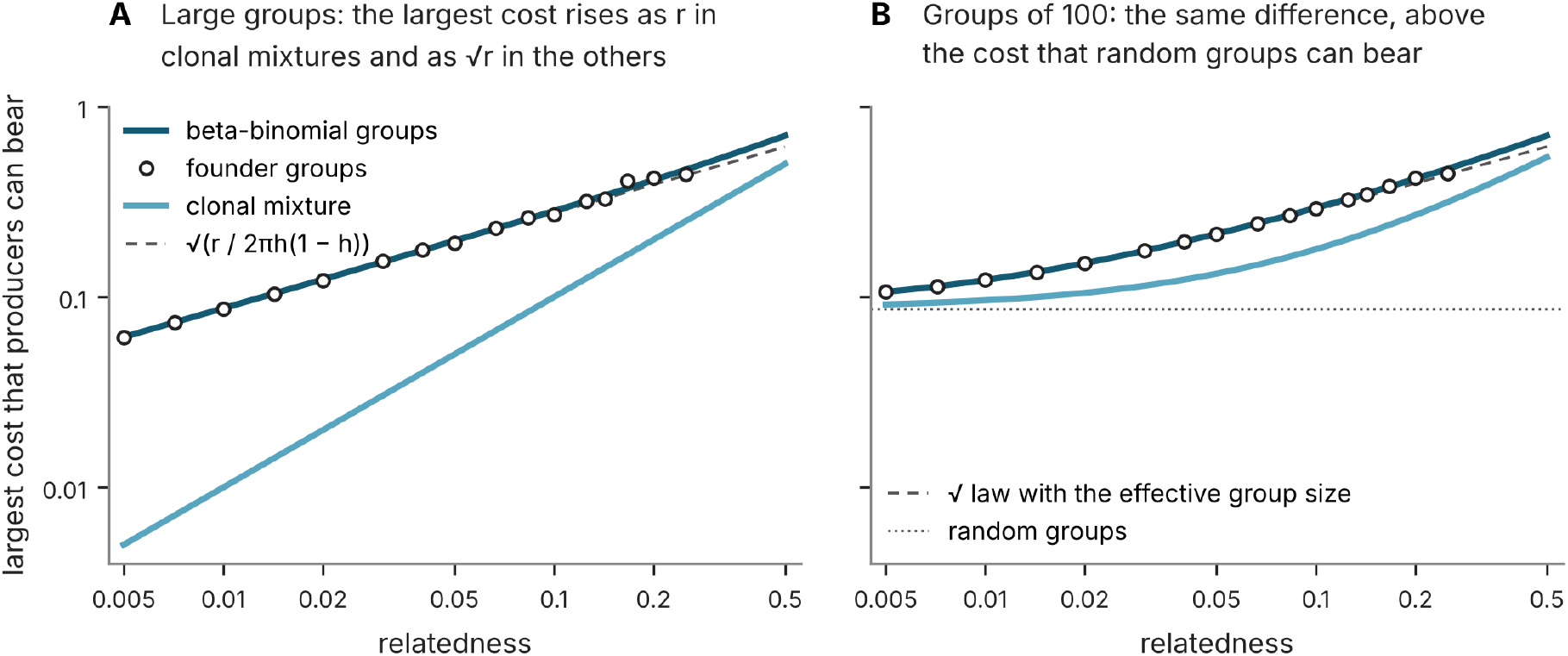
The same relatedness can sustain very different costs. Largest cost at which the producers of a threshold good persist (the largest value, over the frequencies of producers, of the weight on the threshold), against relatedness, for a good produced when at least 30% of the group are producers. (*A*) Large groups: clonal mixtures, in which the largest cost equals *r*; beta-binomial groups; and groups with 4 to 200 founders (relatedness 1/*f*). Dashed line: √(*r*/(2π*h*(1 − *h*))). (*B*) Groups of 100 (31 producers needed). Dotted line: random groups. Dashed line: 1/√(2π*n*_e_*h*(1 − *h*)), with *n*_e_ the effective number of independent partners (*SI Appendix*, section S6.3).

### Relatedness as a weight is not assortment

In mixed-strategy models relatedness weights the payoffs of partners, whose behaviour is independent of the focal individual’s. For the volunteer’s dilemma with *k* volunteers needed and loss *L*, the gradient is *L*[1 + (*n* − 1)*r*]*p*_k−1,n−1_(*z*) − *c* (11, 27, 34): relatedness only scales it up, so it always helps. With assortment, the probability that the good is produced at a rest point is P(*K*_D_ ≥ *k*) + *xc*/*L* (*SI Appendix*, Proposition 4). At the same relatedness the two models disagree: with *n* = 10, *c*/*L* = 0.2 and *r* = 0.2, 25% volunteers produce the good in 95% of groups with mixed strategies, but 33% volunteers produce it in only 87% of beta-binomial groups, because volunteers are clumped in some groups and absent from others. More generally, the gradient of the mixed-strategy model is κβ − γ, where β and γ are the average benefit and cost functions of Karlin and Matessi (23, 27), with weights that do not depend on relatedness: a small change in a mixed strategy changes how often a behaviour is expressed, not how producers are distributed across groups, which is Matessi’s ‘weak penetrance’ (26).

## Discussion

With linear benefits, assortment always helps cooperation, and is necessary for it whenever the cost exceeds the benefit a producer gives itself (14). Nonlinear benefits break both properties at once. That cooperation in nonlinear public goods *does not need* assortment has been known since 1976; the new results above show that assortment can also be *counterproductive*, and state exactly when. Assortment helps cooperation when the benefit never falls and the population structure raises every weight; it can hurt when relatedness comes from a few founders or a few mates, although the benefit never falls, and when the good is harmful in excess. And where it helps, the same relatedness can sustain very different costs, depending on how it is distributed among groups. Fig. 6 summarises these results.

**Fig. 6.**
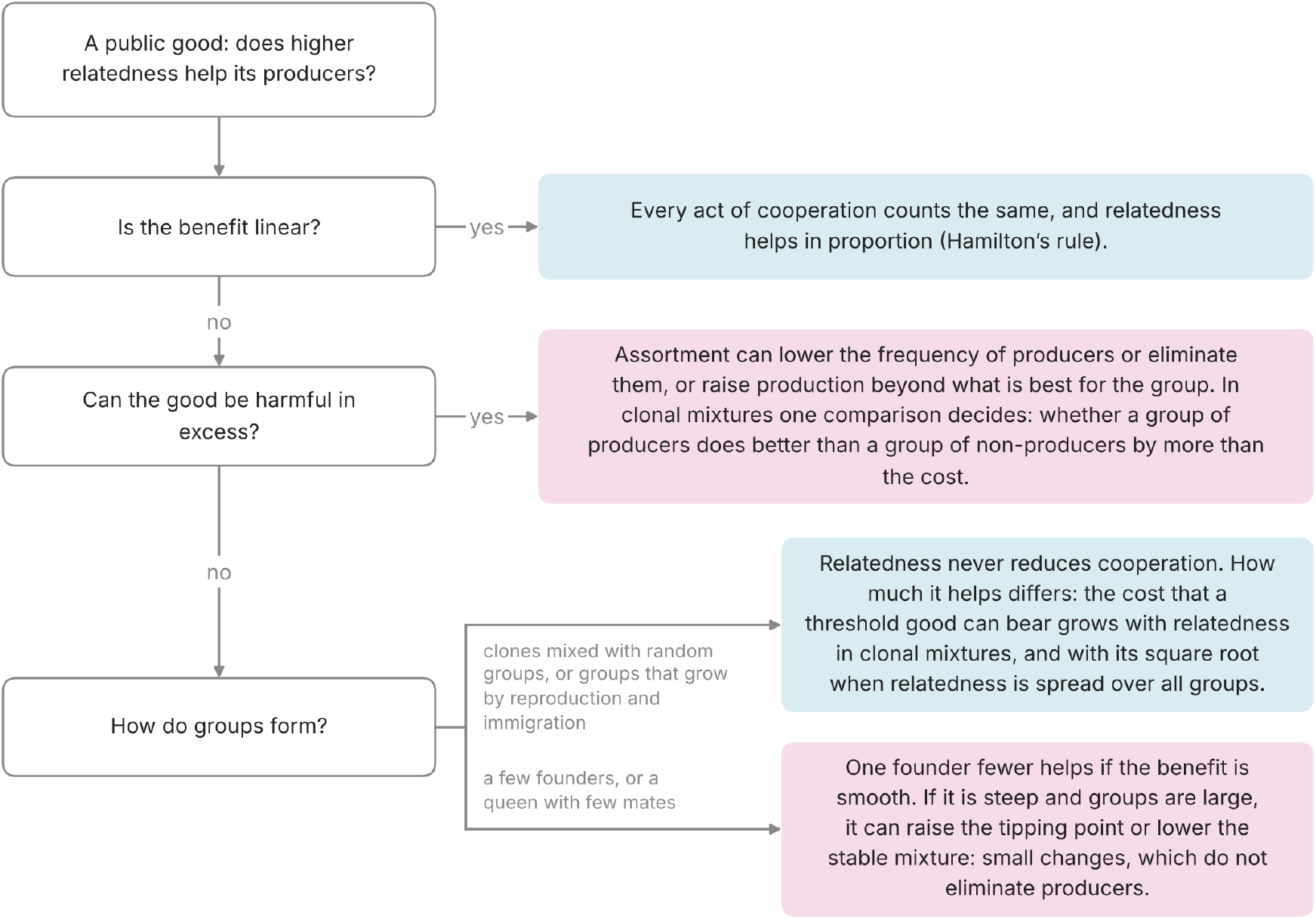
When higher relatedness helps the producers of a public good: a summary. Each question (white boxes) separates cases treated in the Results. Blue: relatedness never reduces cooperation. Pink: it can. Why has the general question remained open, when special violations of the Hamilton Property were found forty years ago (23–25)? Their main example is a case of the criterion: the benefit increases, so the violation must come from the population structure, and it does (*SI Appendix*, Section S9). The early results were published in population genetics, depended on diploid genetics and penetrance, and could be read as technicalities. Their definition of altruism excluded thresholds and goods harmful in excess, where the effects are clearest. Inclusive-fitness models of mixed strategies, the most used since then, cannot show the effect when benefits are positive (27). Ohtsuki (28) showed that games among relatives need the whole series of higher-order associations; the criterion here says which changes in that series help, for every non-decreasing benefit and without weak selection: those that raise every weight. The literature on nonlinear public goods answered the weaker question, that assortment is not needed (13). And counterexamples were attributed to other causes: the snowdrift game (29), the structure of graphs (30), competition among relatives (6). The view that assortment promotes cooperation was derived from additive games, and the methods used since preserve the conditions under which it holds, so it was rarely put to a test that it could fail (*SI Appendix*, Section S12.1).

I have spoken of cooperation and producers, not of altruism. A producer is always less fit than the non-producers in its own group, but at a threshold a pivotal producer gains from producing, so producers are not always altruists in the strict sense used by Hamilton and by Karlin and Matessi (1, 23). The label does not change the problem. Biology and medicine care about how much of a good is produced, by microbes secreting enzymes or by cancer cells secreting growth factors, and about whether population structure raises or lowers that amount. The strict definition of altruism excluded precisely the cases in which public goods are most interesting, thresholds and goods harmful in excess, and that exclusion is part of why the earlier results on impairment never reached the literature on public goods.

The evidence that assortment promotes cooperation is good, but of a particular kind. In birds, cooperative breeding is associated with high relatedness within families (35). In microbes, higher relatedness selects for more siderophore production (36), public goods are confined within clonal microcolonies (37, 38), spatial range expansion favours cooperators in yeast (39, 40), variation in group composition lets producers increase overall (41), and high relatedness keeps cheaters in check in social amoebae (42); local competition can cancel the effect (36). Almost all these tests use goods whose benefit rises and levels off, compare high with low relatedness, and record the frequency of producers, not the productivity of the group. This is the case in which the criterion says that assortment must help, so the evidence supports the common view where it should hold, and leaves both routes to impairment untested (*SI Appendix*, Section S10).

The results suggest direct tests, which are described in more detail, with others, in *SI Appendix*, Section S11. The cheapest measurement is the comparison of pure cultures of producers and non-producers, *b*(*n*) − *c* against *b*(0), which decides the effect of clonal assortment. For invertase in yeast, growth is maximal at an intermediate frequency of producers (32) but a population of producers probably grows better than one of non-producers, so clustering should raise the frequency of producers while it may lower the yield of the population; optogenetic control of invertase production sets the spatial pattern of producers at a fixed frequency (43), which is the comparison the theory makes. Droplets or microwells seeded with a fixed number of cells, grown and pooled, reproduce the founder model; with a good switched on steeply by quorum sensing, two founders should do worse than three when producers are rare. Tumour spheroids seeded from one, two or three cells of producer and non-producer lines test the Warburg case and steep growth-factor benefits (12, 33), and metastases seeded by clusters of several clones (44) are a natural instance of founder groups. In tumours, treatments that change the clustering of producer cells could have effects opposite to those expected from kin selection. Infections founded through bottlenecks (45) are a further candidate. Social insects are a natural test of the founder route: with steep collective benefits in large colonies, the model predicts that two mates can do worse than three but one never worse than two, and colonies with controlled numbers of patrilines, as made in honey bees, where genetic diversity prevents excessive collective responses (46), make the prediction testable.

Pairwise relatedness misleads because it is a single number. It fixes the total advantage that assortment gives to producers, the factor 1 + (*n* − 1)*r* of Hamilton’s rule, but not how that advantage is spread over groups with few or many producers. With an additive benefit only the total matters; with a nonlinear benefit the spread matters too, so a population with higher relatedness can select less strongly for cooperation than one with lower relatedness (*SI Appendix*, Section S12.6). The analysis assumes groups of fixed size with interchangeable members, a large population, two types and a fixed process of group formation; it does not include competition among relatives (6), conditional behaviour, the evolution of assortment itself, or explicit spatial dynamics (*SI Appendix*, Section S12.7).

Kin selection is not in question: relatedness matters because it determines who interacts with whom, and in additive games it is all that matters. But without additivity, relatedness changes not only how much weight selection gives to cooperation but where it falls, and most public goods are not additive. For them the questions are how producers are distributed across groups and whether the good can be overproduced, and pairwise relatedness answers neither. Bringing producers together helps cooperation as long as two things hold: more producers never make the good worse, and, whatever number of producers the good needs, bringing producers together widens the gap between producers and non-producers in the chance that their group reaches that number. When too much of the good is harmful, or when groups are founded by a handful of individuals or colonies by a queen with few mates, bringing producers together can reduce cooperation, or push it beyond what is good for the group.

## Materials and Methods

### Population structures

In a clonal mixture, a group is clonal with probability *r* (all producers with probability *x*, all non-producers otherwise) and formed at random otherwise. In beta-binomial groups μ is a beta distribution with parameters *xs* and (1 − *x*)*s*, *s* = (1 − ρ)/ρ, so that pairwise relatedness is ρ; this is the distribution of a Pólya urn in which each new member copies the type of a random earlier member or is drawn from the population. In founder groups, *f* founders are drawn at random and the *n* members are random offspring of the founders, so that the local frequency is *F*/*f* with *F* binomial (*f*, *x*), and relatedness is 1/*f*. The partners of a producer follow the binomial mixture over *p*μ(d*p*)/*x*, and those of a non-producer over (1 − *p*)μ(d*p*)/(1 − *x*).

### Proofs and further analyses

The criterion and its proof are in *SI Appendix*, section S3; the volunteer’s dilemma is in section S4; benefits that decline beyond an optimum in section S5; founder groups, colonies of a queen with several mates and group fission in section S6; provision and mean fitness in section S7; the results that depend on the Bernstein form in section S8; and the reproduction of Matessi & Karlin (1986), with the closed form of the critical ratio, in section S9.

### Numerical analysis

Rest points were found as sign changes of Δ on a grid of 2,000–4,000 frequencies, refined by bisection, and classified by the sign of the slope; mean fitness is E[*b*(*J*)] − *cx*, with *J* the number of producers in a group. Identities and theorems were checked on random benefit functions and population structures (*SI Appendix*). The numerical results were checked with independently written code. The Matessi–Karlin model was reproduced by iterating the genotype recursion from a rare non-altruist allele, with renormalization, and finding the critical benefit-to-cost ratio by bisection (*SI Appendix*).

### Data, Materials, and Software Availability

The code that reproduces every figure and every number in the main text and the *SI Appendix* is available in the Supplementary Material.

## Acknowledgments

I thank Carlo Matessi for comments on an earlier paper, which suggested separating altruism from other forms of cooperation and drawing attention to nonlinear effects that make altruism more common at lower relatedness.

## Supplementary Information

### S1. Previous work

Hamilton (1964) already noted that limited dispersal raises competition among relatives as well as relatedness, a point later shown to cancel the benefit of relatedness exactly in simple models (Taylor 1992; Wilson et al. 1992). But his derivation assumed that the fitness effects of social acts add up, which excludes the route by which nonlinear benefits can make relatedness counterproductive. The results below do not contradict Hamilton: they concern a case he set aside by assumption.

Table S1 summarises previous results. Three lines of work are relevant. In this section, and in Section S9, each earlier model is described in its authors’ own notation, which in places differs from that of the rest of the paper: for example, *N* is the size of the group, *B* and *C* are the benefit and cost functions of Karlin & Matessi and β and γ their averages, while in the volunteer’s dilemma *a* is the loss and γ the probability of not volunteering.

#### Fitness functions and the Hamilton Property (1975–1988)

Levitt (1975) described the effect of altruism within sibships by two general functions, the expected fitness of an altruist and of a non-altruist in a sibship with a given fraction of altruists. He derived exact conditions for the stability of fixation in nine genetic models, showed that under a set of assumptions on these functions the conditions are ordered roughly as Hamilton’s rule predicts, and noted that when they fail one can construct cases in which altruism is stable among half sibs but not among full sibs.

Matessi & Jayakar (1976) considered altruists (A) and non-altruists (B) interacting in groups of size *N* before dispersing to mate at random, with fitness φ_A_(*x*) and φ_B_(*x*) in a group with *x* altruists. With groups formed at random, the population-level fitness of altruists is the expectation of φ_A_(*X* + 1), and that of non-altruists the expectation of φ_B_(*X*), where *X* is binomial with *N* − 1 trials: the selection gradient is a binomial average of the gains from switching, the Bernstein form without the name. From the first and last gains they derived when altruism is favoured when rare and when common, and for linear fitness they obtained four regimes (dominance of either type, coexistence, bistability). They modelled phenotypic assortment as an increase in the variance of group composition, with a ‘two-stage binomial’ example that is a mixture of binomials, and showed that with linear fitness positive assortment makes altruism easier. Cohen & Eshel (1976), independently, wrote selection in randomly founded colonies in the same binomial form, derived the same end-point conditions and found, in a model of fig wasps in which the females can leave the fig only if at least *K* males dig an exit, an unstable and a stable interior equilibrium, the bistable case of threshold public goods games.

Karlin & Matessi (1983) and Matessi & Karlin (1984) extended the approach to kin groups with explicit one-locus genetics, including dominance and incomplete penetrance, and showed that for a wide class of group-formation rules group composition is a mixture of binomials. They defined the cost and benefit of altruism in a group with *x* altruists from the fitness functions,

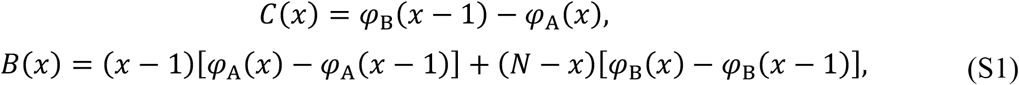

and their population averages γ(θ) and β(θ), binomial averages of *C*(*k* + 1) and *B*(*k* + 1) over *k* ∼ Bin(*N* − 1, θ), that is, Bernstein polynomials. Hamilton’s rule gives the exact conditions for invasion and fixation only when the fitness functions are linear and parallel. The weaker property that more relatedness makes altruism easier, which Matessi & Karlin (1986) named the Hamilton Property, holds under sufficient conditions on the shape of the benefit but can fail: Karlin & Matessi (1983) gave the first explicit example, a strongly concave benefit, and Matessi & Karlin (1986) showed, in groups of siblings joined by unrelated intruders, that strongly concave or strongly convex benefits violate it even under weak selection. Matessi (1988) explained why: with nonlinear fitness the conditions can be written as B̄/C̄ > 1/*r*, but B̄ and C̄ are averages of the benefit and cost functions with weights that depend on *r*, so raising *r* can make the condition harder to satisfy. He also distinguished ‘weak penetrance’ (a mutant expresses a fixed behaviour with small probability), under which Hamilton’s rule is recovered, from ‘weak effects’ (a behaviour always expressed, with small fitness effects), under which it is not.

These models are multiplayer: fitness depends on the composition of a whole group, and in the model used for the violations every recipient gains *b*·*h*(θ), where θ is the expected fraction of altruists in the group, while altruists pay a constant cost *c*; a fraction *a* of altruists receives no benefit. With *a* = 0, as in the main example of Matessi & Karlin (1986), this is a nonlinear public goods game; the examples of 1983 and 1984 are stated for the whole family, which includes *a* = 1 (model I of Charlesworth 1978), in which altruists receive nothing. The results did not change the common view, perhaps because they differ from public goods games in four ways. The benefit is specified at the population level, as a function of θ, not as a benefit of the number of producers in a finite group, so the models are effectively for large groups. The benefit is increasing, and the definition of altruism, with positive cost and benefit at every composition, excludes thresholds and the volunteer’s dilemma (where the pivotal contributor has a negative cost) and goods that are harmful in excess (negative benefit). Relatedness comes from diploid genetics and kin structure, not from phenotypic assortment, and the violations depend on these features. And only invasion and fixation are analysed. We reproduced Figure 1 of Matessi & Karlin (1986) numerically (Section S9): when intruders never express altruism and the benefit is sufficiently concave, the critical benefit-to-cost ratio for stable fixation of altruism can rise with the proportion of siblings in the group, but when intruders carrying the altruist genotype also express it the ratio falls; the violation comes from the coupling between relatedness and the fraction of altruists in the group.

#### Mixed strategies and weak selection (2009–2015)

Archetti (2009a) studied the volunteer’s dilemma between relatives with mixed strategies: each individual ignores with probability γ, and relatedness *r* weights partners’ payoffs, while partners’ strategies are drawn independently of the focal’s. The mixed equilibrium is γ* = {*c*/(*a*[1 + *r*(*N* − 1)])}^1/(N−1)^, so relatedness increases volunteering. Peña et al. (2015) derived the selection gradient of *n*-player games with mixed strategies under weak selection in spatially structured populations; population structure enters through the pairwise scaled relatedness κ, which accounts for competition among relatives, and Archetti’s result is a special case. Their gradient is a Bernstein polynomial with coefficients *d*_k_ + κ*e*_k_, and these coefficients are the cost and benefit functions of Karlin & Matessi: *d*_k_ = −*C*(*k* + 1) and *e*_k_ = *B*(*k* + 1). Hence

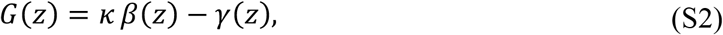

a Hamilton’s rule whose averaging weights depend on the resident strategy *z* but not on κ. This is why increasing κ never reduces selection for helping when *e*_k_ ≥ 0 (Peña et al. 2015): a small change in a mixed strategy is a case of Matessi’s weak penetrance. Models of this kind, including Archetti (2009b), cannot show that relatedness reduces cooperation unless the benefit is negative somewhere or relatedness comes with competition. For the *k*-volunteer case, which Archetti (2009b) solved numerically, equation (S2) gives a closed form; with *z* = 1 − γ the probability of volunteering,

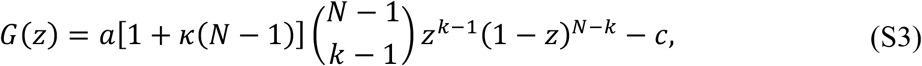

so relatedness scales up a hump-shaped curve, moving the unstable rest point down and the stable one up. Equation (S3) is the equation that Archetti (2009b) solved numerically (Section S4.1).

#### Higher-order association and spatial structure

Ohtsuki (2014) showed that in *n*-player games among relatives the *n*-tuple genetic association of group members is generally needed, and that lower-order association is enough only for a special class of games, related to the degree of the game. The kin structures of Matessi and Karlin (full sibs, half sibs, haplodiploid sisters) are examples of groups that differ in higher-order association, not only in pairwise relatedness. Two results from spatial models also run against the common view: spatial structure often inhibits cooperation in the snowdrift game (Hauert & Doebeli 2004), and in multiplayer games, although analytical approximations suggest that graphs promote cooperation for a large class of games, simulations show that graphs with many loops can make the conditions for cooperation more stringent (Peña et al. 2016). In continuous public goods games, by contrast, higher relatedness promotes cooperation (Coder Gylling & Brännström 2018).

#### Nonlinear public goods in well-mixed groups

In groups formed at random, cooperation in nonlinear public goods does not need assortment (Motro 1991; Bach et al. 2006; Hauert et al. 2006; Archetti & Scheuring 2011, 2012). Cuesta et al. (2007) noted that the gradient of selection is a polynomial in Bernstein form, and Archetti (2013) used this form to analyse nonlinear public goods; Peña et al. (2014) and Archetti (2018) developed the general theory of Bernstein polynomials for evolutionary games. None of these works models assortment, so they are not listed in Table S1. The present paper extends the Bernstein form to structured populations.

A pattern emerges. The idea that assortment promotes cooperation was established in additive games, in which cooperation is strictly altruistic. The known exceptions come from games in which it is not (the snowdrift game, threshold and nonlinear public goods), from competition among relatives, or from genetic structure that couples relatedness to the expression of cooperation.

**Table S1.** Models of cooperation with relatedness or assortment. ‘Group-level outcomes’ means that the probability of provision of the good or mean fitness is analysed, in addition to the frequency of cooperation. The Hamilton Property (Matessi & Karlin 1986) is the property that increasing relatedness makes altruism easier to evolve.

| **Study** | **Strategies; selection** | **How assortment or relatedness enters** | **Benefits; what is analysed** | **Group-level outcomes** | **Can assortment or relatedness reduce cooperation?** |
|---|---|---|---|---|---|
| Levitt 1975 | Pure; diploid and haplodiploid genetics; any selection strength | Full and half sibships (large) | General fitness functions of the fraction of altruists; fixation only | No | Yes, stated without example: altruism can be stable among half sibs but not among full sibs |
| Matessi & Jayakar 1976 | Pure; any selection strength | Random groups; phenotypic assortment as extra variance (two-stage binomial); full-sib groups | General fitness for random groups (binomial averages); linear fitness for assortment and sibs; invasion, fixation, four regimes | No | No: positive assortment helps (linear fitness only) |
| Cohen & Eshel 1976 | Pure; haploid; any selection strength | Random founder groups of fixed (binomial) or Poisson size | General colony growth; invasion, fixation, interior equilibria; threshold and convex examples | No | Not addressed (groups formed at random) |
| Karlin & Matessi 1983; Matessi & Karlin 1984 | Pure; one-locus diploid or haplodiploid genetics, dominance, penetrance; any selection strength | Kin groups as mixtures of binomials | Cost and benefit functions derived from fitness; benefit an increasing function of the expected fraction of altruists; invasion and fixation | No | Yes: the Hamilton Property can fail for strongly concave benefits (first explicit example in 1983) |
| Matessi & Karlin 1986 | As above | Sibs mixed with unrelated intruders | Public good when *a* = 0; saturating or accelerating benefit; invasion and fixation | No | Yes: fails for strongly concave or convex benefits, also under weak selection |
| Matessi 1988 | Review | General | General argument | No | Explains why: the weights that average cost and benefit depend on relatedness |
| Eshel & Cavalli-Sforza 1982; Bergstrom 2003 | Pure; two-player | Probability of an assortative encounter | Two-player games | No | No |
| Ohtsuki et al. 2006 | Pure; graphs; weak selection | Graph structure | Two-player donation game | No | No: cooperation favoured if *b*/*c* exceeds the number of neighbours |
| Taylor 1992; West et al. 2002; Lehmann & Rousset 2010 | Inclusive fitness; weak selection | Relatedness from limited dispersal, with local competition | Mostly additive effects | No | Only through competition among relatives – excluded here |
| Hauert & Doebeli 2004 | Pure; simulations on lattices | Spatial structure | Two-player snowdrift game | No | Yes: spatial structure often inhibits cooperation |
| Archetti 2009a,b | Mixed; first-order inclusive fitness | Partners’ payoffs weighted by *r* | Volunteer’s dilemma; *k*-volunteer case numerical; no stability check | Probability that nobody volunteers | No |
| Ohtsuki 2014 | Pure; family-structured population | *n*-tuple genetic association | Any *n*-player game; ‘degree of the game’ | No | Not addressed |
| Peña et al. 2015 | Mixed; weak selection | Pairwise scaled relatedness (includes competition) | Any *n*-player game; Bernstein form; convergence stability | No | Only through competition among relatives – excluded here |
| Peña et al. 2016 | Pure; graphs; weak selection | Structure coefficients | Any *n*-player game | No | Lattices can make conditions more stringent |
| Coder Gylling & Brännström 2018 | Continuous investment | Assortment parameter | Nonlinear public goods | No | No |
| This paper | Pure; any selection strength | Any exchangeable group formation (pairwise and higher-order association) | Any *n*-player game, including thresholds and non-monotone benefits; Bernstein form; all rest points | Yes | Yes: an exact general condition under which it cannot, and the two ways in which it can |

### S2. Model

#### S2.1 Groups and assortment

A large population contains cooperators at frequency *x* and defectors at frequency 1 − *x*. In every generation individuals form groups of size *n*, interact, and then disperse and reproduce. A group with *j* cooperators produces a benefit *b*(*j*) that every member receives, and each cooperator pays a cost *c*. We write Δ*b*_j_ = *b*(*j* + 1) − *b*(*j*) for the increments of the benefit.

We assume that group members are exchangeable: the probability of a group composition does not depend on the order in which members are listed. Population structure is then described by the distribution of the number *J* of cooperators in a group, with E[*J*] = *nx*. Its pairwise relatedness is the correlation between the types of two members of the same group,

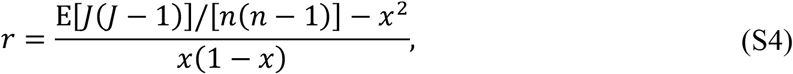

and the probabilities that three or more members share a type, which also follow from the distribution of *J*, give the higher-order association of Ohtsuki (2014). In most models of group formation, including the three families of Section S2.2, *J* is a mixture of binomials: *J* is binomial with *n* trials and probability *p*, where the local frequency *p* is drawn from a distribution μ on [0, 1] with mean *x*. By de Finetti’s theorem (Aldous 1985) this holds whenever the group can be seen as part of an unbounded exchangeable sequence, for example when its members are drawn independently from a local pool. It need not hold for a finite group: exactly one cooperator placed at random in a group of three is exchangeable, but is not a mixture of binomials, and the splitting of finite groups in Section S6.2 gives mixtures of hypergeometric distributions. For a mixture of binomials, *r* = Var(*p*)/[*x*(1 − *x*)], and random groups correspond to μ concentrated at *x* (*r* = 0). The results of Sections S2.3 and S3 use only the distribution of *J*, not the mixture representation.

Let *K*_C_ and *K*_D_ be the numbers of cooperators among the *n* − 1 partners of a cooperator and of a defector. A random cooperator is in a group with *j* cooperators with probability proportional to *j* P(*J* = *j*), and a random defector with probability proportional to (*n* − *j*) P(*J* = *j*), so P(*K*_C_ = *k*) = (*k* + 1) P(*J* = *k* + 1)/(*nx*) and P(*K*_D_ = *k*) = (*n* − *k*) P(*J* = *k*)/[*n*(1 − *x*)]. For a mixture of binomials, *K*_C_ is a binomial mixture over the size-biased distribution *p*μ(d*p*)/*x*, and *K*_D_ over (1 − *p*)μ(d*p*)/(1 − *x*). The fitness of cooperators and defectors is *W*_C_ = E[*b*(*K*_C_ + 1)] − *c* and *W*_D_ = E[*b*(*K*_D_)], and the frequency of cooperators follows the replicator dynamics ẋ = x(1 − x)Δ(x), with gradient of selection Δ(*x*) = *W*_C_ − *W*_D_.

#### S2.2 Three families of population structure

We use three one-parameter families, all mixtures of binomials, which have the same mean *x* but differ in the shape of μ.

1. **Clonal mixture.** With probability *r* a group is founded by a single individual and all members share its type; otherwise members are drawn at random. Pairwise relatedness is *r*.
2. **Beta-binomial groups.** μ is a beta distribution with mean *x* and parameters *xs* and (1 − *x*)*s*, where *s* = (1 − ρ)/ρ. Pairwise relatedness is ρ. This is the distribution of a Pólya urn, in which each new member copies the type of a random earlier member or is drawn from the population (the member that joins *i* others copies with probability *i*/(*s* + *i*), which is ρ for the second member).
3. **Founder groups.** A group is founded by *f* individuals drawn at random, and its members are random offspring of the founders, so *p* = *F*/*f* with *F* binomial (*f*, *x*). Pairwise relatedness is 1/*f*. This is the founder model of Cohen & Eshel (1976): colonies of bacteria, cells or insects started by a few founders.

#### S2.3 The gradient as a weighted sum of increments

Writing *b* as *b*(0) plus a sum of steps, *b*(*j*) = *b*(0) + Σ_m≥1_ Δ*b*_m−1_ 1{*j* ≥ *m*}, gives the basic identity of the paper.

**Proposition 1.** For any population structure,

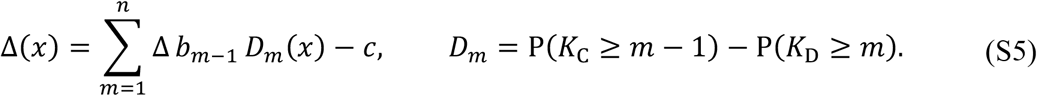

*Proof.* E[*b*(*K*_C_ + 1)] = *b*(0) + Σ_m_ Δ*b*_m−1_ P(*K*_C_ + 1 ≥ *m*) and E[*b*(*K*_D_)] = *b*(0) + Σ_m_ Δ*b*_m−1_ P(*K*_D_ ≥ *m*). ∎

The weight *D*_m_ is the increase, caused by being a cooperator, in the probability that one’s group has at least *m* cooperators. It has three properties. (i) In random groups *K*_C_ and *K*_D_ are both binomial (*n* − 1, *x*), and *D*_m_ = *p*_m−1,n−1_(*x*), the Bernstein basis: equation (S5) reduces to the Bernstein form of the gradient (Archetti 2013; Peña et al. 2014; Archetti 2018), with *D*_m_ the probability of being pivotal. (ii) Summing over *m*, Σ_m_ *D*_m_ = 1 + (*n* − 1)*r*. (iii) Hence, for a linear benefit (Δ*b*_j_ = δ for all *j*), Δ = δ[1 + (*n* − 1)*r*] − *c*, Hamilton’s rule for a public good in which each cooperator gives δ to every member. With nonlinear benefits, assortment changes not only the total weight 1 + (*n* − 1)*r* but also how it is distributed over the increments, which is Matessi’s (1988) observation in exact form. These identities hold to machine precision in numerical checks for all three families.

### S3. When assortment cannot reduce cooperation

**Theorem 1.** Consider two population structures A and B with the same frequency of cooperators *x*. Then Δ_A_(*x*) ≥ Δ_B_(*x*) for every non-decreasing benefit *b* and every cost *c* if and only if *D*_m_^A^(*x*) ≥ *D*_m_^B^(*x*) for every *m* = 1, …, *n*.

*Proof.* By Proposition 1, Δ_A_ − Δ_B_ = Σ_m_ Δ*b*_m−1_ (*D*_m_^A^ − *D*_m_^B^), with non-negative increments. If every *D*_m_ is larger in A the sum is non-negative. Conversely, if *D*_m_^A^ < *D*_m_^B^ for some *m*, the threshold benefit *b*(*j*) = 1{*j* ≥ *m*} gives Δ_A_ < Δ_B_. ∎

A sufficient condition is that cooperators’ partners are more cooperative and defectors’ partners less cooperative in A, in the sense of stochastic order; it is not necessary. Beta-binomial groups satisfy the condition of Theorem 1 at every relatedness (Proposition 3), but in most cases not stochastic order: in 2,103 of 3,000 random comparisons the partners of cooperators or of defectors were not stochastically ordered, so the weaker condition is the one that matters. The theorem does not require the cost of producing to be positive at every composition, so it covers thresholds and the volunteer’s dilemma, which the definition of altruism of Karlin & Matessi (1983) excluded. If the condition holds along a family of structures, more assortment raises the gradient at every frequency, with the following consequences.

**Corollary 1.** Let *b* be non-decreasing, and let a family of population structures indexed by *t* satisfy the condition of Theorem 1 at every *x* whenever *t* increases, with Δ_t_(*x*) continuously differentiable in *x* and *t*. (i) The set of frequencies at which cooperators increase, {*x* : Δ_t_(*x*) > 0}, can only grow with *t*; in particular, once *x* = 0 is unstable (Δ_t_(0) > 0) it stays unstable, and once *x* = 1 is stable (Δ_t_(1) > 0) it stays stable. (ii) At a simple interior rest point *x*_t_ (Δ_t_(*x*_t_) = 0 and ∂Δ/∂*x* ≠ 0), d*x*_t_/d*t* = −(∂Δ/∂*t*)/(∂Δ/∂*x*), so a stable rest point (∂Δ/∂*x* < 0) cannot move down and an unstable one (∂Δ/∂*x* > 0) cannot move up. (iii) From any initial frequency, the frequency of cooperators at every later time is at least as high with more assortment, and so is the rest point it converges to.

*Proof.* By Theorem 1, Δ_t′_(*x*) ≥ Δ_t_(*x*) for *t*′ > *t* and every *x*, which gives (i) and ∂Δ/∂*t* ≥ 0; (ii) is the implicit function theorem. For (iii), the right-hand sides of the two replicator equations satisfy *x*(1 − *x*)Δ_t′_(*x*) ≥ *x*(1 − *x*)Δ_t_(*x*) and are Lipschitz in *x*, so the comparison theorem for scalar differential equations orders the solutions with the same initial condition; every solution converges to a rest point because the dynamics are one-dimensional. ∎

**Proposition 2 (clonal mixture).** *D*_m_ = *r* + (1 − *r*)*p*_m−1,n−1_(*x*), so Δ(*x*) = *r*[*b*(*n*) − *b*(0)] + (1 − *r*)*B*(*x*) − *c*, where *B*(*x*) = Σ_j_ *p*_j,n−1_(*x*)Δ*b*_j_ is the benefit part of the gradient in random groups. Every *D*_m_ increases with *r*.

*Proof.* A cooperator is in a clonal group with probability *r*, where *K*_C_ = *n* − 1, and otherwise in a random group; a defector is in a clonal group with probability *r*, where *K*_D_ = 0. ∎

**Proposition 3 (beta-binomial groups).** With *N* = *n* − 1 and *k* = *m* − 1,

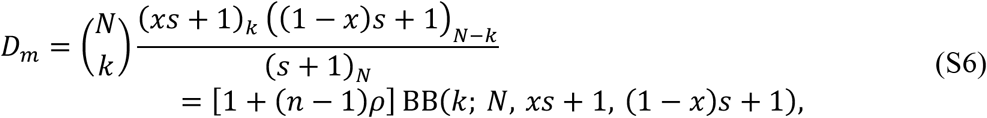

where (·)_k_ is the rising factorial and BB is the beta-binomial probability. Every *D*_m_ increases strictly with ρ, for every *n*, *x* and *m*. Hence the gradient is

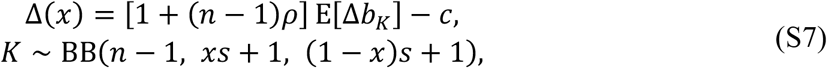

Hamilton’s factor 1 + (*n* − 1)ρ times an average of the increments with weights that depend on ρ; as ρ → 0, *K* becomes binomial (*n* − 1, *x*) and equation (S7) becomes the Bernstein form.

*Proof.* Let μ be the beta density with parameters *xs* and (1 − *x*)*s*. The partners of a cooperator are binomial mixtures over *p*μ/*x* and those of a defector over (1 − *p*)μ/(1 − *x*). Writing *T*(*p*) = P(Bin(*N*, *p*) ≥ *k* + 1), so that P(Bin(*N*, *p*) ≥ *k*) = *T* + *p*_k,N_, gives *D*_m_ = ∫ μ[(*p* − *x*)*T*/(*x*(1 − *x*)) + *p*·*p*_k,N_/*x*] d*p*. Since (*p* − *x*)μ = −[*p^xs^*(1 − *p*)^(1−*x*)*s*^]′/[*s* Beta(*xs*, (1 − *x*)*s*)] and *T*′ = *N p*_k,N−1_, integration by parts turns both terms into beta integrals of *p^xs^*^+*k*^(1 − *p*)^(1−*x*)*s*+*N*−*k*−1^, which sum to equation (S6). For monotonicity, d ln *D*_m_/d*s* = Σ_i≤k_ 1/(*s* + *i*/*x*) + Σ_j≤N−k_ 1/(*s* + *j*/(1 − *x*)) − Σ_l≤N_ 1/(*s* + *l*). Of the *N* numbers *i*/*x* and *j*/(1 − *x*), at most ⌊*tx*⌋ + ⌊*t*(1 − *x*)⌋ ≤ ⌊*t*⌋ are below any *t*, so the *l*-th smallest is at least *l*, and strictly larger for some *l*. Hence the derivative is negative: *D*_m_ increases as *s* falls, that is, as ρ rises. ∎ (Checked numerically on 20,000 random cases with *n* up to 60.)

So in clonal mixtures and in beta-binomial groups, more assortment can never reduce cooperation when the benefit never decreases. This includes all S-shaped and threshold benefits. The 400 random cases of our first exploration, which found no exception, are instances of Proposition 3. Main-text Fig. 2 shows how the weights change: in random groups they are concentrated around the typical composition (*n* − 1)*x*, where a cooperator is most likely to be pivotal; assortment raises all of them, and raises most, in relative terms, those far from the typical composition.

For the volunteer’s dilemma (one volunteer is enough, with loss *L* if nobody volunteers; *a* in Archetti 2009a), only Δ*b*_0_ = *L* is non-zero, and equation (S7) gives Δ = *L*[1 + (*n* − 1)ρ] ((1 − *x*)*s* + 1)_n−1_/(*s* + 2)_n−1_ − *c*. It has the same Hamilton factor as the mixed-strategy result of Archetti (2009a) and Peña et al. (2015), *L*[1 + (*n* − 1)*r*](1 − *z*)^n−1^ − *c*, with the probability that no partner volunteers computed for beta-binomial groups instead of independent partners. The two are compared at the same relatedness in Section S4.3.

### S4. The volunteer’s dilemma revisited

#### S4.1 Mixed strategies

Archetti (2009a,b) found the mixed equilibrium of the volunteer’s dilemma between relatives by equating the payoffs of volunteering and not volunteering, each computed as the focal individual’s payoff plus *r* times the payoffs of its partners, with partners volunteering independently with probability *z*. When *k* volunteers are needed and a loss *L* is suffered by everyone if fewer volunteer, switching from not volunteering to volunteering changes the focal individual’s own payoff by *L* times the probability that it is pivotal (exactly *k* − 1 of its *n* − 1 partners volunteer), minus *c*, and the payoff of each of its *n* − 1 partners by *L* times the same probability. The equality of the two payoffs is therefore *G*(*z*) = 0 with

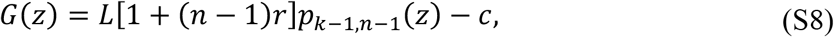

which is equation (S3) of Section S1 (with κ = *r*); the numerical solutions of Archetti (2009b) are its roots. For *k* = 1, *G* decreases in *z*, so the interior equilibrium *z*\* = 1 − {*c*/(*L*[1 + (*n* − 1)*r*])}^1/(n−1)^ is unique and convergence stable whenever *c* < *L*[1 + (*n* − 1)*r*]. For 2 ≤ *k* ≤ *n* − 1, *G* is hump-shaped with its maximum at *z* = (*k* − 1)/(*n* − 1); *z* = 0 is stable, and there are two interior equilibria, the lower unstable and the upper stable, if *c* < *L*[1 + (*n* − 1)*r*]*M*_n,k_, where *M*_n,k_ = *p*_k−1,n−1_((*k* − 1)/(*n* − 1)) is the peak of the binomial probability. Relatedness multiplies the hump, so it moves the unstable equilibrium down and the stable one up: in this model relatedness always helps, as expected from Section S1.

#### S4.2 Pure strategies with assortment

With cooperators (volunteers) and defectors and any exchangeable group structure, the only non-zero increment is Δ*b*_k−1_ = *L*, so by Proposition 1

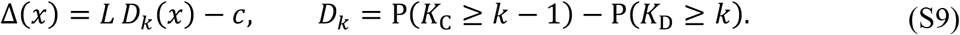

For *k* = 1, *D*_1_ = P(*K*_D_ = 0), the probability that a defector has no volunteer among its partners, and the equilibrium is where this probability equals *c*/*L*. In beta-binomial groups equation (S7) gives Δ = *L*[1 + (*n* − 1)ρ]((1 − *x*)*s* + 1)_n−1_/(*s* + 2)_n−1_ − *c*, decreasing in *x*, so the interior equilibrium is unique and stable; in clonal mixtures *D*_1_ = *r* + (1 − *r*)(1 − *x*)^n−1^, and volunteering goes to fixation once *r* ≥ *c*/*L*.

**Proposition 4 (provision in threshold games).** In any exchangeable group structure, at an interior rest point of the *k*-volunteer game the probability that the good is produced is P(*J* ≥ *k*) = P(*K*_D_ ≥ *k*) + *x c*/*L*. For *k* = 1 this is 1 − (1 − *x*)*c*/*L*. *Proof.* P(*J* ≥ *k*) = *x* P(*K*_C_ ≥ *k* − 1) + (1 − *x*) P(*K*_D_ ≥ *k*) = P(*K*_D_ ≥ *k*) + *x D*_k_, and *D*_k_ = *c*/*L* at a rest point. ∎ (Checked numerically for *k* = 1, 4, 8.)

#### S4.3 Relatedness in mixed strategies is not assortment in pure strategies

Table S2 compares the two treatments at the same relatedness, for *n* = 10 and *c*/*L* = 0.2. Relatedness raises both the frequency of volunteers and the provision of the good in every case, as Theorem 1 requires. But at the same relatedness the two treatments differ. In beta-binomial groups with *r* up to 0.5, pure strategies give more volunteers and less provision than the mixed-strategy model: with *r* = 0.2, 33% volunteers produce the good in 87% of groups, while 25% volunteers produce it in 95% of groups in the mixed-strategy model. In the mixed-strategy model relatedness only weights partners’ payoffs, and volunteers are spread independently over groups; with assortment they are clumped, so some groups have several volunteers, which is wasteful, and others have none. The difference is not always in this direction. In clonal mixtures there are fewer volunteers than in the mixed-strategy model at *r* = 0.05 and 0.1 (18.5% against 19.8%, and 21.7% against 22.1%), and from *r* = 0.2 = *c*/*L* volunteering goes to fixation and the good is always produced, as it is in beta-binomial groups at *r* = 0.8. Treating relatedness as a weight on payoffs therefore does not predict how well a population of relatives provides a threshold good: it overestimates provision as long as volunteers and non-volunteers coexist, and underestimates it once assortment takes volunteers to fixation.

**Table S2.**
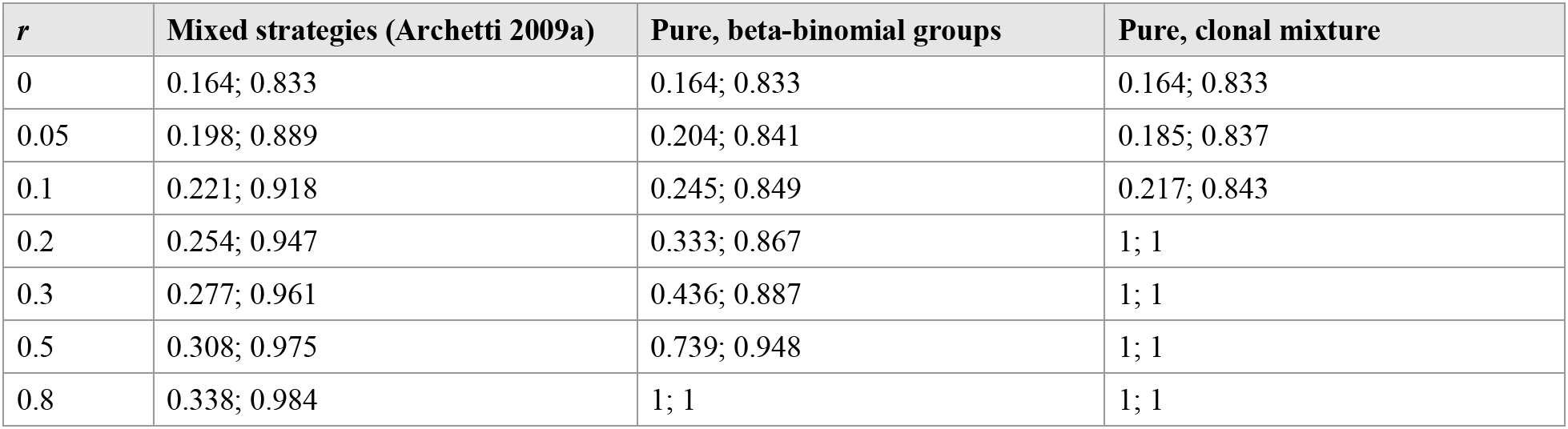
Volunteer’s dilemma (one volunteer needed), *n* = 10, *c*/*L* = 0.2: equilibrium frequency (or probability) of volunteering and probability that the good is produced, at the same relatedness *r*.

| ***r*** | **Mixed strategies (Archetti 2009a)** | **Pure, beta-binomial groups** | **Pure, clonal mixture** |
|---|---|---|---|
| 0 | 0.164; 0.833 | 0.164; 0.833 | 0.164; 0.833 |
| 0.05 | 0.198; 0.889 | 0.204; 0.841 | 0.185; 0.837 |
| 0.1 | 0.221; 0.918 | 0.245; 0.849 | 0.217; 0.843 |
| 0.2 | 0.254; 0.947 | 0.333; 0.867 | 1; 1 |
| 0.3 | 0.277; 0.961 | 0.436; 0.887 | 1; 1 |
| 0.5 | 0.308; 0.975 | 0.739; 0.948 | 1; 1 |
| 0.8 | 0.338; 0.984 | 1; 1 | 1; 1 |

### S5. Benefits that decline beyond an optimum

When the good works best with an intermediate number of producers, some increments Δ*b*_m−1_ are negative, and Proposition 1 shows what assortment does: it changes the gradient by Σ_m_ Δ*b*_m−1_ ∂*D*_m_/∂*r*. In clonal mixtures and in beta-binomial groups every ∂*D*_m_/∂*r* is positive, so assortment pushes the gradient up through the rising part of the benefit and down through the declining part. Which effect wins depends on the population structure.

#### Complete assortment

**Proposition 5.** In all three families, as relatedness tends to 1 every *D*_m_ tends to 1, and Δ(*x*) → *b*(*n*) − *b*(0) − *c* at every *x*. *Proof.* For clonal mixtures this is Proposition 2 with *r* = 1; for beta-binomial groups the weights in equation (S6) tend to *n* BB(*k*; *n* − 1, 1, 1) = 1; for founder groups with *f* = 1 every group is clonal. ∎

With complete assortment, selection compares a group of cooperators with a group of defectors: cooperation goes to fixation if *b*(*n*) − *c* > *b*(0), and is lost otherwise. If too many producers spoil the good, so that *b*(*n*) − *b*(0) < *c*, complete assortment eliminates cooperation, even though cooperators and defectors coexist in random groups.

#### Clonal mixtures: an exact dichotomy

**Theorem 2.** In clonal mixtures, at every interior rest point and for every *r* < 1, ∂Δ/∂*r* = [*b*(*n*) − *b*(0) − *c*]/(1 − *r*). Hence, if *b*(*n*) − *b*(0) > *c*, more assortment moves every stable mixture up and every tipping point down; if *b*(*n*) − *b*(0) < *c*, it moves every stable mixture down and every tipping point up, until they merge or reach the boundary and cooperation is lost.

*Proof.* By Proposition 2, Δ = *r*[*b*(*n*) − *b*(0)] + (1 − *r*)*B*(*x*) − *c*, so ∂Δ/∂*r* = *b*(*n*) − *b*(0) − *B*(*x*). At a rest point (1 − *r*)*B*(*x*) = *c* − *r*[*b*(*n*) − *b*(0)]; substituting gives the formula. A stable mixture has ∂Δ/∂*x* < 0 and a tipping point ∂Δ/∂*x* > 0, so at a simple rest point (∂Δ/∂*x* ≠ 0) by the implicit function theorem d*x*/d*r* = −(∂Δ/∂*r*)/(∂Δ/∂*x*) has the sign of *b*(*n*) − *b*(0) − *c* at a stable mixture and the opposite sign at a tipping point. ∎

The condition has a simple reading: in clonal mixtures, assortment helps cooperation exactly when a group of cooperators is fitter than a group of defectors, *b*(*n*) − *c* > *b*(0). For increasing benefits this is always true at an interior rest point, consistent with Theorem 1: there *c* = *r*[*b*(*n*) − *b*(0)] + (1 − *r*)*B*(*x*), and *B*(*x*), a weighted average of the increments, is smaller than their sum *b*(*n*) − *b*(0). For a good that is spoiled by too many producers it can be false, and then assortment works against cooperation at every level of assortment, not only near complete assortment. The first line of the proof also gives the levels at which the rest points disappear. With Δ_0_(*x*) = *B*(*x*) − *c*, the gradient in random groups, Δ = (1 − *r*)Δ_0_(*x*) + *r*[*b*(*n*) − *b*(0) − *c*], so the rest points at *r* are the frequencies at which Δ_0_ equals −*r*[*b*(*n*) − *b*(0) − *c*]/(1 − *r*). If *b*(*n*) − *b*(0) < *c* and the largest value of Δ_0_ is η > 0, cooperation is lost exactly when *r* exceeds η/[η + *c* − *b*(*n*) + *b*(0)]; if *b*(*n*) − *b*(0) > *c* and the smallest value of Δ_0_ is −ζ < 0, cooperators go to fixation exactly when *r* exceeds ζ/[ζ + *b*(*n*) − *b*(0) − *c*].

#### Beta-binomial groups

**Proposition 6.** In beta-binomial groups, with *N* = *n* − 1, *k* = *m* − 1 and *s* = (1 − ρ)/ρ, for every ρ in (0, 1)

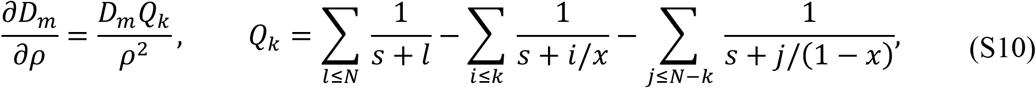

so that ∂Δ/∂ρ = ρ^−2^ Σ_k_ *D*_k+1_ *Q*_k_ Δ*b*_k_. *Q*_k_ is positive and convex in *k*, with its minimum at the smallest integer *k* ≥ *nx* − 1, next to the typical composition (*n* − 1)*x*. *Proof.* Differentiate the logarithm of equation (S6) with respect to *s*; positivity is the counting argument of Proposition 3, and *Q*_k+1_ –*Q*_k_ = 1/(*s* + (*N* − *k*)/(1 − *x*)) − 1/(*s* + (*k* + 1)/*x*) increases with *k*. ∎ (Checked against finite differences, relative error 2 × 10^−9^.)

At a rest point, where Σ_k_ *D*_k+1_ Δ*b*_k_ = *c*, this can be written ρ^2^ ∂Δ/∂ρ = *S*[Cov_w_(*Q*, Δ*b*) + *Q̄*_w_ *c*/*S*], with weights *w*_k_ = *D*_k+1_/*S*, *S* = Σ *D*_m_ = 1 + (*n* − 1)ρ and *Q̄*_w_ the weighted mean of *Q*: assortment moves the stable mixture down only if the increments are negatively correlated with *Q*, that is, only if the benefit falls at the compositions far from the typical one, which assortment emphasises, strongly enough to outweigh the term *Q̄*_w_ *c*/*S*. For weak assortment, ρ → 0, the weights become the binomial ones and

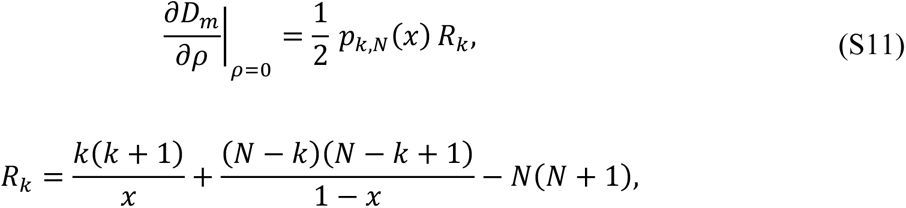

so that ∂Δ/∂ρ at ρ = 0 equals ½ Σ_k_ *p*_k,N_(*x*) *R*_k_ Δ*b*_k_ (expand the rising factorials in equation (S6) in powers of 1/*s*; checked against finite differences).

*R*_k_ is a convex quadratic in *k*, smallest near the typical composition *Nx* (where it equals *N*) and largest at the extremes, and it is positive for every *k* from 0 to *N*: with *k*_1_ = *k* and *k*_2_ = *N* − *k*, *R_k_* = [*k*_1_^2^/*x* + *k*_2_^2^/(1 − *x*) − (*k*_1_ + *k*_2_)^2^] + [*k*_1_/*x* + *k*_2_/(1 − *x*) − (*k*_1_ + *k*_2_)], where the first bracket is non-negative by the Cauchy–Schwarz inequality and the second is positive. Assortment therefore adds weight to every increment, but most to the increments far from the typical composition. It reduces selection for cooperation at *x* when the increments away from the typical composition are, on balance, negative: when the good is already spoiled at compositions that random groups rarely produce but assortment makes common. Unlike in clonal mixtures, the effect is local: it depends on the increments near *x*, not only on *b*(*n*) − *b*(0).

#### Three examples

Main-text Fig. 4 shows three benefits: (a) a good that works only with 3–5 producers out of 12; (b) a benefit that peaks at 40% producers and then declines mildly, with *b*(*n*) − *b*(0) = 0.56 > *c* = 0.03; and (c) one that peaks at 30% and declines strongly, with *b*(*n*) − *b*(0) = 0.011 < *c* = 0.03. In (a) and (c), as Theorem 2 predicts, clonal assortment lowers the stable mixture and raises the tipping point until cooperation is lost (near *r* = 0.82 in (a) and just above *r* = 0.9 in (c); exactly at 0.819 and 0.901, from the levels given after Theorem 2). In beta-binomial groups the tipping point disappears already at weak assortment (ρ ≈ 0.03 in (a), ρ ≈ 0.003 in (c)), after which cooperation invades from rare, but the stable mixture falls in (a), from 0.31 to 0.26 at ρ = 0.5 and to 0.20 at ρ = 0.7, and in (c) it first rises slightly (0.295 to 0.314 at ρ = 0.3) and then falls (0.24 at ρ = 0.9). In (b), where *b*(*n*) − *b*(0) > *c*, assortment raises the stable mixture in both families, up to fixation.

Mean fitness tells a simpler story: in all three examples it falls with assortment, from 0.62 to 0.13 (beta-binomial, ρ = 0.5) in (a), from 0.93 to 0.53 in (b), and from 0.80 to 0.03 (ρ = 0.9) in (c). In (b) more cooperators is worse for everyone: assortment raises the frequency of producers but drives the population past the optimum. Two effects combine. One is the shift of the stable mixture. The other acts even at a fixed frequency of cooperators: assortment spreads group composition (in beta-binomial groups and clonal mixtures it increases it in the convex order), and an increase in the convex order means exactly that the average benefit E[*b*(*J*)] falls for every concave *b*.

#### Biological examples

Goods spoiled by too many producers are not hypothetical. In the yeast *Saccharomyces cerevisiae*, invertase producers hydrolyse sucrose into glucose that all cells can use; MacLean et al. (2010) found that population growth is maximal when producers and non-producers coexist, because glucose is used less efficiently when it is abundant: beyond some frequency of producers, more production lowers the yield of the group. In the cooperatively breeding Arabian babbler, all group members provision the nestlings, and nestling body mass and metabolic rate increase from small to medium groups but level off or decrease in large ones (Anava et al. 2001). In tumours, the acidity produced by glycolysis (the Warburg effect) benefits cancer cells, but excessive acidity poisons them too, so the benefit to the group rises and then falls with the fraction of glycolytic cells (Archetti 2014, 2015); some growth factors likewise become harmful at high concentration. Restraint in parasites that share a host is the classic case: too many exploiters kill the host before it has been fully used (Cohen & Eshel 1976). In all these cases our results predict that assortment can reduce the success of the group, and in clonal mixtures it reduces cooperation whenever a group of producers does worse than a group of non-producers by more than the cost.

With the self-poisoning benefit of Archetti (2014, Fig. 2D; the normalised piecewise logistic of that paper with *d* = 0.5, slopes 10, inflection points 0.3 and 0.5 of the two branches and *y* = 2; *n* = 50, benefit peaking when half the cells are glycolytic and falling to −1 when all are, so *b*(*n*) − *b*(0) = −1) and *c* = 0.02, glycolytic cells are at 0.32 in random groups. In clonal mixtures glycolysis disappears already at *r* ≈ 0.06 (at *r* = 0.05 the stable frequency is 0.19, with a tipping point at 0.09). In beta-binomial groups weak assortment first helps (0.39 at ρ = 0.05; with *c* = 0.05 it also removes the tipping point, so glycolysis can invade from rare), but stronger assortment lowers the stable frequency (0.30 at ρ = 0.3, 0.17 at ρ = 0.5) and removes glycolysis near ρ = 0.63, while the mean fitness of the tumour cells, after a slight rise under very weak assortment (from 0.931 to 0.947 at ρ ≈ 0.01), falls to 0.17. Since cancer cells grow as clones, this suggests that the spatial clustering of glycolytic cells matters for whether the Warburg effect can be maintained. Fig. S1 shows both structures over the whole range of assortment.

**Fig. S1.**
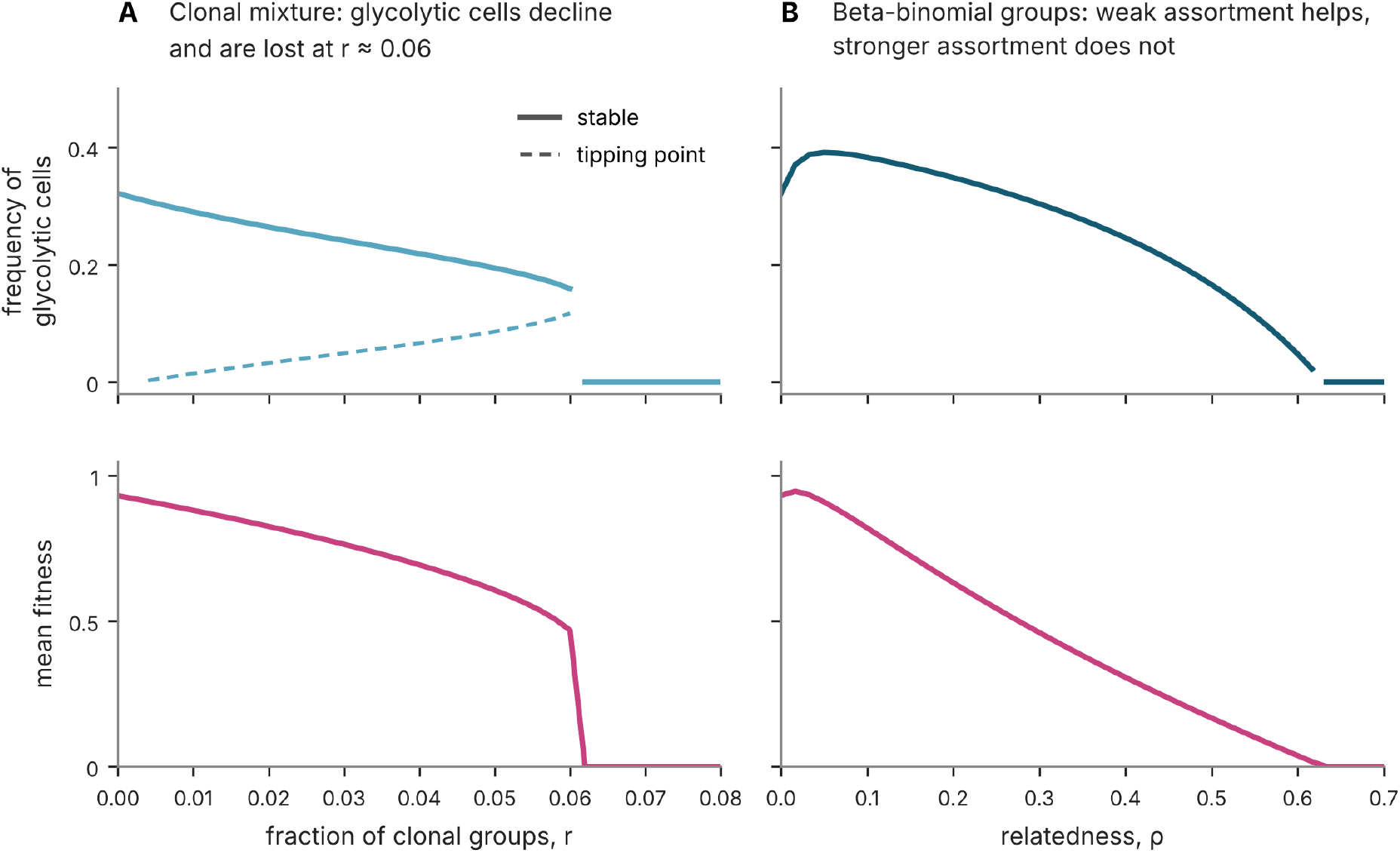
The Warburg example: self-poisoning benefit of Archetti (2014) in groups of 50, *c* = 0.02. Top: frequency of glycolytic cells at the stable mixture (solid) and at the tipping point (dashed), against assortment. Bottom: mean fitness at the stable mixture, or of a population without glycolytic cells once they are lost. (*A*) Clonal mixtures. (*B*) Beta-binomial groups.

### S6. Founder groups and higher-order structure

Founder groups are the natural case in which the condition of Theorem 1 fails. In a scan over *n* = 3–40, all *x* and *f* = 2–12, some *D*_m_ falls when the number of founders decreases (relatedness 1/*f* rises), first at *n* = 36: for example, with *n* = 40 and *x* = 0.3, *D*_25_ falls by 0.011 when *f* goes from 3 to 2 (Fig. S2*A*); in colonies of 200 the weights on 27 of the 200 thresholds fall, by up to 0.11 (Fig. S2*B*). The reason is clearest for large colonies.

**Fig. S2.**
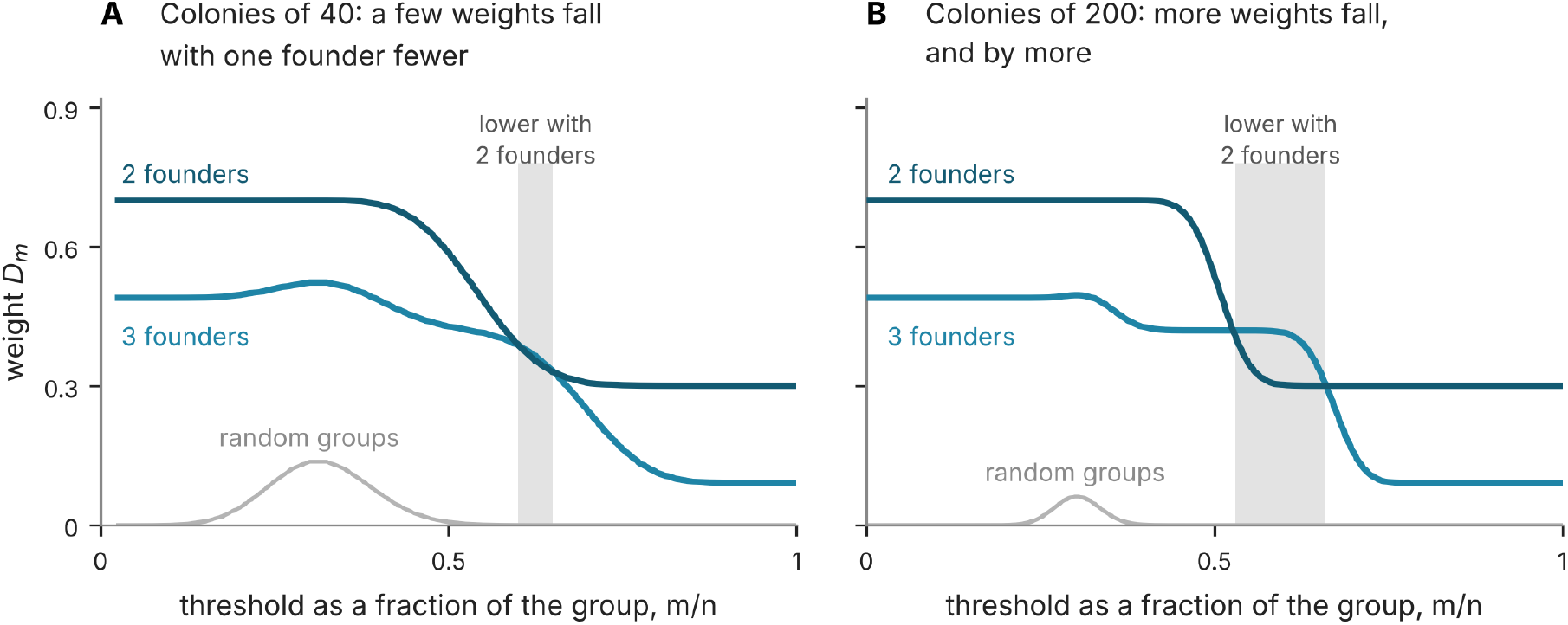
Weights in founder groups, where the condition of Theorem 1 fails. Weights *D*_m_ against the threshold as a fraction of the group, with two and with three founders and in random groups, *x* = 0.3. Shaded: thresholds at which the weight is lower with two founders than with three, although relatedness is higher. (*A*) *n* = 40: three weights fall (*m* = 24–26), by at most 0.011. (*B*) *n* = 200: 27 weights fall (*m* = 106–132), by at most 0.114.

#### Proposition 7 (large colonies)

Let *b*(*j*) = φ(*j*/*n*) with φ bounded on [0, 1] and continuous at the points *j*/*f*, *j* = 0, …, *f* (a step is allowed if it does not fall on one of them). In founder groups with *f* founders, as *n* → ∞,

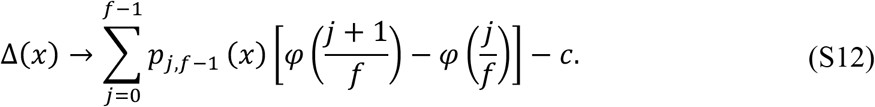

*Proof.* The local frequency is *p* = *F*/*f*; for a cooperator *F* is 1 plus a binomial (*f* − 1, *x*), and for a defector *F* is binomial (*f* − 1, *x*). Given *p*, the fraction of cooperators among *n* − 1 partners converges to *p*, and φ is continuous at *p* (Bernstein 1912). ∎

Equation (S12) is the gradient of a well-mixed public goods game with *f* players and benefit φ(*j*/*f*): in large colonies, each founder lineage acts as a single player. Fewer founders means higher relatedness, but it is the same as playing the game in a smaller group, sampled on a coarser grid. For a smooth benefit this helps cooperation. For a steep or step-like benefit it need not, because the threshold falls between different grid points *j*/*f* (main-text Fig. 3). A step that falls exactly on a grid point is the case that Proposition 7 leaves out. If φ has a step at *j*/*f*, the fraction of producers in a colony with *j* producer founders falls on either side of the step with probability one half, however large the colony, so in the limit the value of φ at *j*/*f* is replaced by the mean of its values on the two sides (by the central limit theorem; the Bernstein polynomial of a function converges to this mean at a jump, Lorentz 1953). For a threshold at *h* = *k*/*f* the weight then tends to [*p*_k−1,f−1_(*x*) + *p*_k,f−1_(*x*)]/2, not to *p*_k−1,f−1_(*x*). With a threshold at exactly two thirds of the group, three founders and *x* = 0.3, for example, the exact weight is 0.274, 0.261 and 0.257 in colonies of 300, 3,000 and 30,000 and tends to 0.255, whereas with the threshold at 62% it tends to 2*x*(1 − *x*) = 0.42. The threshold of the examples, 62%, is therefore not a multiple of 1/*f* for the numbers of founders used; where the thresholds of a scan are, we say so.

With the threshold benefit of main-text Fig. 3 (threshold at 62% of the group, *c* = 0.3), going from three founders to two raises relatedness from 1/3 to 1/2 but raises the tipping point from 0.184 to 0.300, so cooperators must be more common to spread; going from five founders to four lowers the stable frequency from 0.896 to 0.867; and going from six to five raises the tipping point from 0.481 to 0.551. With a smooth benefit (logistic with slope 6 and midpoint 0.5, *c* = 0.1), every increase in relatedness helps. This is the higher-order effect of the Introduction, produced by a natural process of group formation.

#### When fewer founders can hurt

Because large founder groups are well-mixed games with *f* players, the effect of the number of founders is an effect of group size. Group-size effects are well understood when payoffs depend on the number of cooperators: larger groups lower the frequency of cooperators at both stable and unstable rest points (Peña & Nöldeke 2018). Here the benefit depends on the fraction of producers, φ(*j*/*f*), and fewer founders usually help. In large founder groups, comparing *f* with *f* − 1 founders over logistic benefits with slope σ (σ = 5, 10, 20, 40 and 80; midpoint 0.2, 0.35, 0.5, 0.65 and 0.8, with the benefit rescaled to run from 0 to 1; *c* = 0.02, 0.05, 0.1 and 0.2; *f* = 2–30), one founder fewer lowered the highest stable mixture in 45 of 2,255 comparisons (those with a stable state with producers for both numbers of founders) and raised the tipping point below it in another 45 of 1,792 (those with a tipping point for both; in 71 others one founder fewer removed the tipping point, so that producers invade from rare; no comparison had both effects), and never removed every stable mixture with producers. All 90 had *f* − 1 < σ/(2 ln 9), that is, a benefit that rises from 10% to 90% of its range within less than one founder’s share of the group (Fig. S3). So more relatedness through fewer founders helps cooperation unless the benefit is step-like on the scale of one founder’s share. For a sharp threshold (same midpoints, costs and numbers of founders) it always is, and the effect follows a rule (Proposition 8). With these midpoints the threshold is a multiple of 1/*f* or of 1/(*f* − 1) in 191 of the 507 comparisons, which the proposition does not cover; they are described after it. In the other 316, one founder fewer lowered the highest stable mixture in 150 and raised the tipping point below it in 150 of the 304 with a tipping point for both, in 300 comparisons in all and in none of them both, again without removing every stable mixture with producers (main-text Fig. 3*D*). These are the 300 comparisons to which Proposition 8 applies, and all of them followed it (the tipping point rose in the 150 in which the number of producer founders needed was unchanged, and the stable mixture fell in the 150 in which it was one fewer); in the other 16, one producer founder was enough or every founder had to be a producer, and one founder fewer moved no rest point against producers. The changes were small. The falls in the stable mixture had a median of 0.009 and a maximum of 0.087, and exceeded 0.05 in 7 comparisons; the rises in the tipping point had a median of 0.009 and a maximum of 0.087, and exceeded 0.05 in 7 (the same, because the midpoints are symmetric about one half). For logistic benefits the harmful steps were 14 of 494 comparisons at σ = 40 and 76 of 503 at σ = 80.

**Fig. S3.**
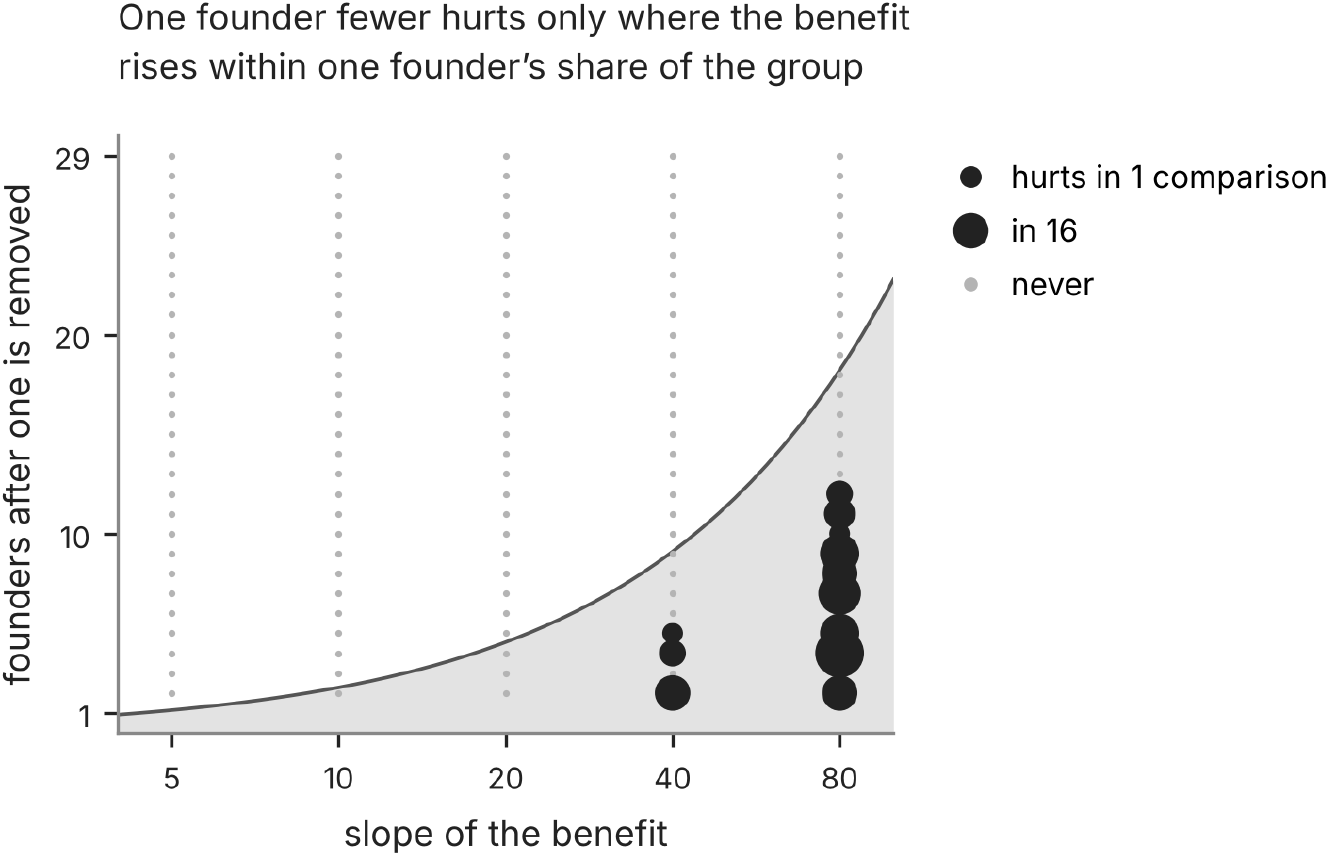
How steep a smooth benefit must be for one founder fewer to hurt. Scan of logistic benefits in large founder groups (slopes 5–80, five midpoints, four costs, 2–30 founders). Black circles: slopes and numbers of founders at which one founder fewer lowered the stable mixture or raised the tipping point, with an area that increases with the number of comparisons in which it did (1 to 16 of up to 20; 90 in all). Grey dots: none. Shaded: *f* − 1 < σ/(2 ln 9), where the benefit rises from 10% to 90% of its range within one founder’s share of the group.

### Proposition 8 (one founder fewer with a sharp threshold)

In equation (S12), let φ(*u*) = 1 if *u* ≥ *h* and 0 otherwise, with *h* not a multiple of 1/*f* or of 1/(*f* − 1), and let *k*_f_ be the smallest integer not below *hf*, the number of producer founders that the good needs. Then Δ(*x*) = *A*_f_(*x*) − *c* with *A*_f_ = *p*_k−1,f−1_ and *k* = *k*_f_. Let 2 ≤ *k*_f_ ≤ *f* − 1 and *c* < max *A*_f_, so that with *f* founders there are a tipping point *x*_u_ and a stable mixture *x*_s_, with *x*_u_ < *x̂* < *x*_s_, where *x̂* = (*k*_f_ − 1)/(*f* − 1) maximises *A*_f_. Then *A*_f−1_ = *A*_f_ at *x̂* and at no other interior frequency, and with one founder fewer (i) if *k*_f−1_ = *k*_f_, the tipping point is higher and the stable state is higher (a higher stable mixture, or *x* = 1 if *k*_f_ = *f* − 1); (ii) if *k*_f−1_ = *k*_f_ − 1, the stable mixture is lower and the tipping point is lower (or absent if *k*_f_ = 2, so that producers invade from rare). In both cases a stable state with producers remains.

*Proof. k*_f−1_ is *k*_f_ or *k*_f_ − 1, because *hf* − *h*(*f* − 1) = *h* < 1. From the binomial probabilities, *A*_f_(*x*)/*A*_f−1_(*x*) = (*f* − 1)(1 − *x*)/(*f* − *k*_f_) in case (i) and (*f* − 1)*x*/(*k*_f_ − 1) in case (ii), and each ratio is 1 only at *x̂*. Like *A*_f_, *A*_f−1_ is a binomial probability, so it has a single peak or is monotone and equals *c* at most twice. In case (i), *A*_f−1_ < *A*_f_ ≤ *c* on (0, *x*_u_] and *A*_f−1_ > *c* on [*x̂*, *x*_s_], where *A*_f−1_ ≥ *A*_f_ ≥ *c* and the two equalities hold at different ends. So *A*_f−1_ equals *c* once between *x*_u_ and *x̂*, which is the tipping point, and at most once more, above *x*_s_; if it does not, *x* = 1 is stable. In case (ii), in the same way, *A*_f−1_ > *c* on [*x*_u_, *x̂*] and *A*_f−1_ < *A*_f_ ≤ *c* on [*x*_s_, 1), so *A*_f−1_ equals *c* once between *x̂* and *x*_s_, which is the stable mixture, and at most once more, below *x*_u_; if it does not, *x* = 0 is unstable. ∎

The number of producer founders needed falls by one in a share of the steps that tends to *h*, so one founder fewer lowers the stable mixture in about that share of the steps and raises the tipping point in the others (Fig. S4). In the two cases that the proposition leaves out it can only help: if *k*_f_ = 1, one producer founder is enough, there is no tipping point, and *A*_f−1_ = (1 − *x*)^f−2^ exceeds *A*_f_ = (1 − *x*)^f−1^ at every interior frequency; if *k*_f_ = *f*, every founder must be a producer, there is no stable mixture, and *A*_f−1_ = *x*^f−2^ exceeds *A*_f_ = *x*^f−1^. The proposition also shows why the effect is one of position and not of persistence: *A*_f−1_(*x̂*) = max *A*_f_, so whenever producers persist with *f* founders they persist with one fewer. When the threshold is a multiple of 1/*f* or of 1/(*f* − 1), the advantage of producers in one of the two games is the mean of two binomial probabilities (remark after Proposition 7), and the proof does not apply. In the scan above this is so in 191 comparisons (all those with the threshold at one half, and some at each of the other midpoints): one founder fewer lowered the stable mixture in 40 of them, raised the tipping point in 40 and did neither in 111, and it never removed every stable mixture with producers.

**Fig. S4.**
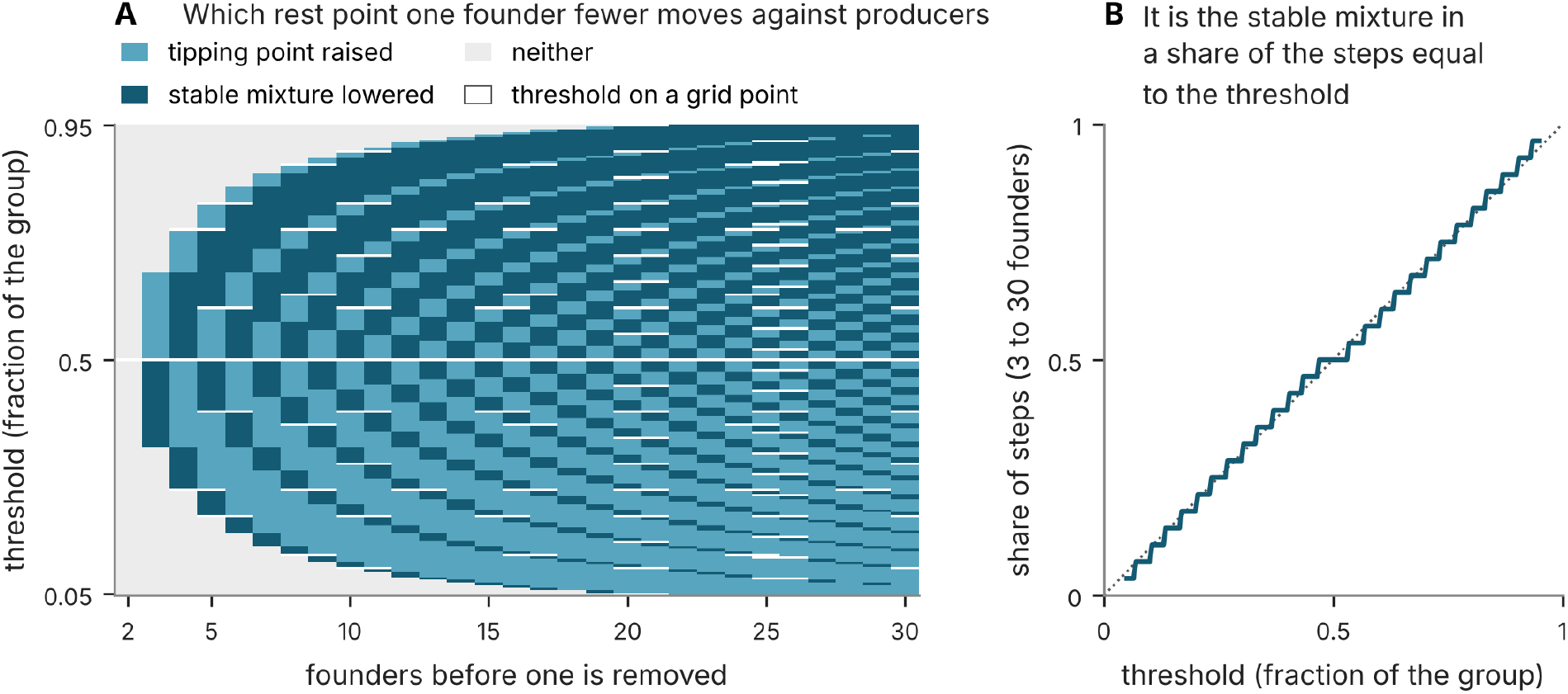
The rule of Proposition 8 for every threshold and number of founders. (*A*) The rest point that one founder fewer moves against producers, for thresholds from 0.05 to 0.95 and 2 to 30 founders: the tipping point when the number of producer founders needed is unchanged, the stable mixture when it is one fewer, neither when one producer founder is enough or every founder must be a producer. White: thresholds that are a multiple of 1/*f* or of 1/(*f* − 1), which the proposition does not cover. (*B*) Share of the steps from *f* to *f* − 1 founders (*f* = 3–30) in which the number needed is one fewer, against the threshold. Dotted line: equality. The share differs from the threshold by at most 0.03, and by at most 0.003 for *f* up to 300.

### Finite colonies

Sampling the members of a colony from its founders smooths the step, and the effect requires colonies that are large relative to the number of founders. The smallest colony in which some weight *D*_m_ falls when one founder is removed is 36 members for three to two founders, 58 for four to three, 81 for five to four, 105 for six to five, 129 for seven to six and 154 for eight to seven, about 24 more members for each additional founder (Fig. S5*A*). With the threshold at 62% and *c* = 0.3, two founders give a lower tipping point than three in colonies of 20 (0.163 against 0.248), but a higher one in colonies of 80 (0.288 against 0.221), where three founders also allow a stable mixture at 0.932.

#### S6.1 Colonies of a queen with several mates

A queen mates with *f* males. Workers are her diploid daughters, each fathered by one of the males chosen at random, and a worker’s type depends on its genotype at one locus with allele frequency *q*. Given the queen’s number of copies *U* (binomial (2, *q*)) and the number *V* of males carrying the allele (binomial (*f*, *q*)), workers are independent, so colony composition is an exchangeable mixture of binomials (Section S2), with local frequency *p* = (*U*/2 + *V*/*f*)/2 if expression is additive (a worker produces with probability equal to half its number of copies), *p* = 1 − (1 − *U*/2)(1 − *V*/*f*) if the allele is dominant and *p* = (*U*/2)(*V*/*f*) if it is recessive. With additive expression *x* = *q*, and the pairwise relatedness of phenotypes is 1/8 + 1/(4*f*), which falls with *f*: fewer mates raise relatedness.

In large colonies the gradient is E[(*p* − *x*)φ(*p*)]/[*x*(1 − *x*)] − *c*. For threshold benefits φ(*u*) = 1 for *u* ≥ *u*_0_ (*u*_0_ = 0.05–0.95, *c* = 0.05–0.40; 728 combinations; a threshold equal to one of the possible values of *p* counts as reached half the time, as in the remark after Proposition 7), going from two mates to one never raised the tipping point or lowered the stable mixture, for additive, dominant or recessive expression. From three mates to two, and between larger numbers of mates, one mate fewer was harmful (tipping point higher or stable mixture lower by more than 0.01, with no improvement) in 64–174 of the 728 combinations, and had mixed effects in 100–208. With logistic benefits adverse effects occurred only when the benefit was steep (slope 20 or more for dominant and recessive expression, 40 or more for additive expression). Fig. S5*B* shows an example with additive expression: with a threshold at 76% of the workers and *c* = 0.2, producers fix above the tipping point for every number of mates, and the tipping point is 0.573, 0.537, 0.577, 0.530, 0.581, 0.514, 0.585 and 0.447 with eight to one mates. It rises at three of the seven steps, and falls from two mates to one.

In finite colonies, computed exactly, the effect needs large colonies. With a threshold at 76% of the workers, *c* = 0.2 and additive expression, the tipping point with two and with three mates is 0.450 and 0.483 in colonies of 200, 0.491 and 0.491 with 600, 0.542 and 0.502 with 2,000, and 0.572 and 0.510 with 5,000 workers, against 0.585 and 0.514 in the limit. With a threshold at 17% the stable mixture is 0.415 and 0.421 with 600 workers and 0.415 and 0.445 with 5,000, against 0.415 and 0.486 in the limit.

**Fig. S5.**
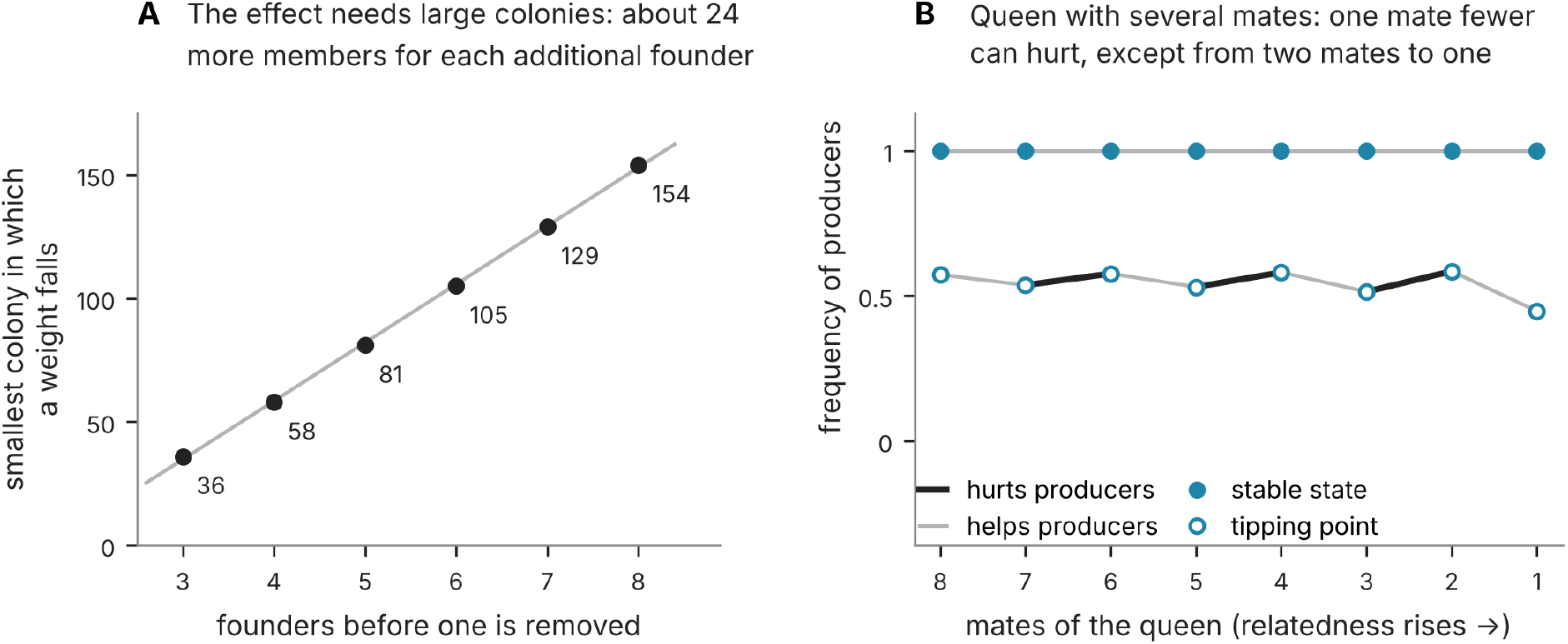
Colony size, and colonies of a queen with several mates. (*A*) Smallest colony in which some weight falls when one founder is removed, against the number of founders before the removal. Line: least-squares fit, 23.6 members for each additional founder. (*B*) Large colonies of a queen with eight to one mates, additive expression, good produced when at least 76% of the workers are producers, *c* = 0.2: tipping point (open) and stable state (filled; producers fix above the tipping point). Dark segments: one mate fewer raises the tipping point by more than 0.01.

### S6.2 Group fission

Groups of size *n* grow by reproduction to 2*n*, keeping their composition, and split at random into two groups of size *n* (hypergeometric sampling); optionally each member is then replaced, with probability ν, by an immigrant from the population. Starting from random groups, relatedness rises with every cycle (for *n* = 20, from 0 to 0.12 after five cycles and 0.64 after 39), and the stationary relatedness rises as ν falls (from 0.01 at ν = 0.5 to 0.56 at ν = 0.01). For *n* = 10, 20 and 40 and *x* = 0.05–0.95, no weight fell from one cycle to the next over 39 cycles, or as ν fell from 0.5 to 0.01: assortment generated by fission meets the criterion in every case examined. Fission into small propagules that then regrow is, in contrast, the founder model of this section, with the founders drawn from the parent group.

### S6.3 The largest cost that a threshold good can bear

For a threshold good, *b*(*j*) = 1 if *j* ≥ *m* and 0 otherwise, the gradient is Δ(*x*) = *D*_m_(*x*) − *c* (Section S2.3). If *c* exceeds *c*_max_ = max_x_ *D*_m_(*x*), the gradient is negative at every frequency and producers are lost; if it is smaller, the gradient is positive at some frequency and there is a stable state with producers. So *c*_max_ measures how much a population structure does for the good. In random groups *D*_m_ = *p*_m−1,n−1_(*x*), whose maximum, at *x* = *h* = (*m* − 1)/(*n* − 1), is *M* ≈ 1/√(2π(*n* − 1)*h*(1 − *h*)) by Stirling’s formula; *M* is the peak *M_n_*_,*m*_ of Section S4.1 (Mabry 2003; Mabry & Ábrego 2004, Archetti 2018).

In a clonal mixture, a producer in a clonal group has *n* − 1 producing partners and a non-producer has none, so *D*_m_ = *r* + (1 − *r*)*p*_m−1,n−1_(*x*) and *c*_max_ = *r* + (1 − *r*)*M* exactly, which tends to *r* in large groups. In large founder groups the game is a well-mixed game among the *f* = 1/*r* founders (Proposition 7), so *c*_max_ ≈ 1/√(2π(*f* − 1)*h*(1 − *h*)), about √(*r*/(2π*h*(1 − *h*))) when *r* is small. In finite founder groups and in beta-binomial groups, the fraction of producers among the partners of an individual varies about as much as in a random group of *n*_e_ = 1/[*r* + (1 − *r*)/(*n* − 1)] members, which suggests *c*_max_ ≈ 1/√(2π*n*_e_*h*(1 − *h*)).

These approximations were compared with the exact maximum of the weight (799 frequencies) for *h* = 0.3 and 0.5 and *r* = 0.01, 0.02, 0.05, 0.1 and 0.2, with 1/*r* founders. In large groups *hf* is then an integer except with five founders, and the weight is the mean of two binomial probabilities (remark after Proposition 7). For groups of 100 and 400 the approximation with *n*_e_ was within 7% of the exact value in both families; in large groups, √(*r*/(2π*h*(1 − *h*))) was within 8%, and the formula for clonal mixtures was exact. At the same pairwise relatedness, therefore, the two kinds of structure differ by a factor that grows as relatedness falls. With *h* = 0.3, *c*_max_ in beta-binomial and founder groups was 1.3–1.7 times that of a clonal mixture in groups of 100, 1.8–2.2 times in groups of 400, and 2.1–8.7 times in large groups (8.7 at *r* = 0.01, 3.9 at 0.05 and 2.1 at 0.2). With *n* = 400 and *r* = 0.02 it was 0.063 in a clonal mixture, 0.131 in beta-binomial groups and 0.131 with 50 founders.

### S7. Group-level outcomes

#### S7.1 Provision of threshold goods

By Proposition 4, provision follows directly from the equilibrium. In beta-binomial groups with *n* = 20, *L* = 1 and *c* = 0.1, provision rises with relatedness for every threshold: from 0.91 to 0.98 (ρ from 0 to 0.5) with one volunteer needed, from 0.87 to 0.97 (ρ from 0 to 0.3) with four, and from 0.86 to 0.98 (ρ from 0 to 0.2) with eight; volunteering goes to fixation at ρ ≈ 0.57, 0.40 and 0.27 respectively. For goods with an optimal range, provision falls with assortment (Section S5). Fig. S6 shows provision against relatedness, together with the comparison of Section S4.3 for the volunteer’s dilemma and the good with an optimal range, for which provision falls from 0.64 in random groups to zero.

**Fig. S6.**
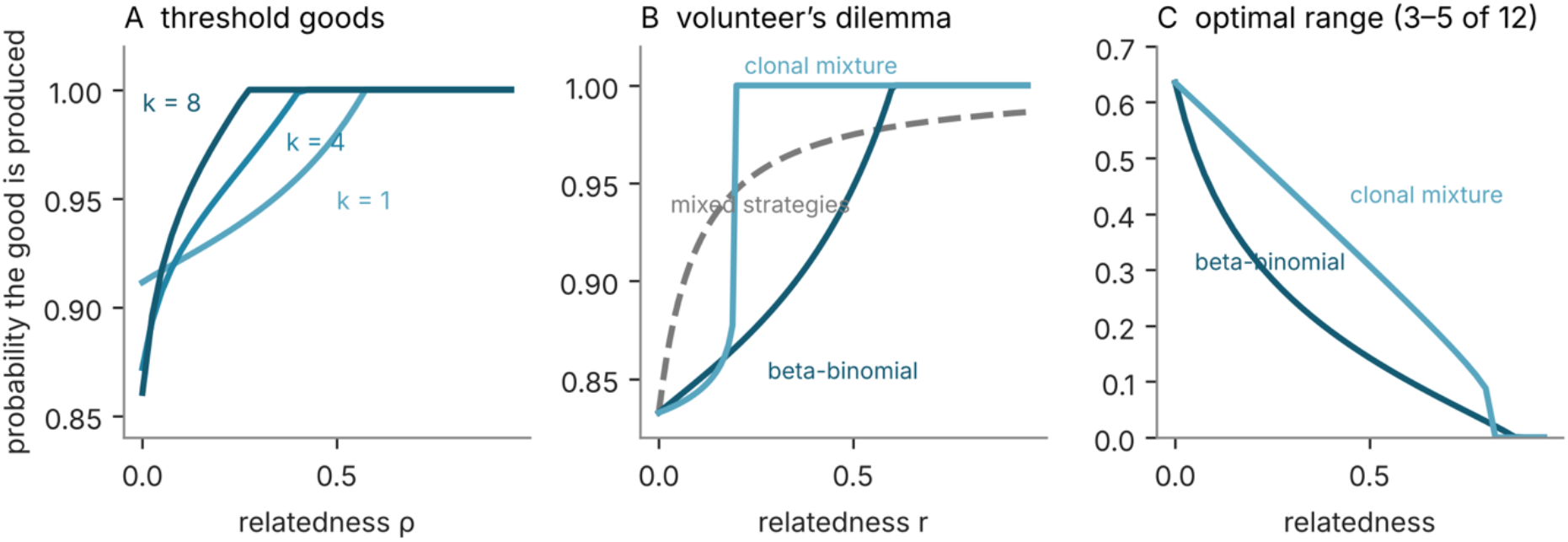
Probability that the good is produced at the stable equilibrium, against relatedness. (*A*) Threshold goods in beta-binomial groups (*n* = 20, *L* = 1, *c* = 0.1) with *k* = 1, 4 and 8 producers needed. (*B*) Volunteer’s dilemma (*n* = 10, *c*/*L* = 0.2): mixed strategies (Archetti 2009a; dashed), pure strategies in beta-binomial groups and in clonal mixtures. (*C*) Good effective only with 3–5 producers out of 12 (*c* = 0.05): probability that a group has 3–5 producers, in beta-binomial groups and clonal mixtures.

#### S7.2 Mean fitness and the gradient decouple

Let W̄(*x*) = E[*b*(*J*)] − *cx* be the mean fitness of the population, where *J* is the number of producers in a group, and W̄′ its derivative with respect to *x*. In random groups the gradient of selection is, up to constants, the derivative of mean fitness: W̄′ = *nB*(*x*) − *c*, where *B*(*x*) = Σ_k_ Δ*b*_k_ *p*_k,n−1_(*x*) (differentiate W̄ = E[*b*(*J*)] − *cx* with the derivative formula for Bernstein polynomials; Lorentz 1953). At a stable mixture *B*(*x*) = *c*, so W̄′ = (*n* − 1)*c* > 0: no stable mixture reaches the frequency of producers at which mean fitness is highest. This is a statement about the slope: at a stable mixture more producers would raise mean fitness. If the benefit never decreases the statement is global. The fitness of producers, E[*b*(*K*_C_ + 1)] − *c*, and that of non-producers, E[*b*(*K*_D_)], then do not decrease with *x* in random groups; mean fitness, their average, is at most the larger of the two; and at a rest point the three are equal. Mean fitness at a rest point is therefore at least as high as at any lower frequency, and its highest value lies above every interior rest point. When the benefit is not monotone, mean fitness need not have a single peak, so the slope does not say on which side its highest value lies; ‘stops short’ and ‘overshoots’ are meant in this local sense. With assortment this identity fails: numerically, the ratio between the derivative of the average benefit and the benefit part of the gradient varies with *x* in beta-binomial groups and (unless *b*(*n*) = *b*(0)) in clonal mixtures. In clonal mixtures the relation is exact:

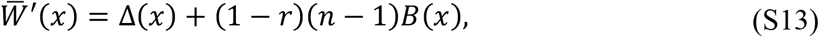

so with complete assortment W̄′ = Δ: selection then maximises mean fitness, as in a population of competing groups.

**Proposition 9.** In clonal mixtures, at every interior rest point W̄′ = (*n* − 1)[*c* − *r*(*b*(*n*) − *b*(0))]. If *b* never decreases, every interior rest point has *r*[*b*(*n*) − *b*(0)] ≤ *c*, so at stable mixtures mean fitness increases with the frequency of producers, as in random groups. If *b* declines beyond an optimum and *r*[*b*(*n*) − *b*(0)] > *c*, mean fitness decreases with the frequency of producers at the stable mixture: selection overshoots, in the sense that fewer producers would raise mean fitness. Since this requires *b*(*n*) − *b*(0) > *c*/*r* > *c*, in clonal mixtures overshooting happens only when assortment raises the stable mixture (Theorem 2). *Proof.* Equation (S13) at a rest point, with (1 − *r*)*B* = *c* − *r*[*b*(*n*) − *b*(0)]; for non-decreasing *b*, *B* ≥ 0. ∎

In the mild-decline example of main-text Fig. 4B, the slope of mean fitness at the stable mixture is 0.57 in random groups, 0.04 at *r* = 0.05 and −0.49 at *r* = 0.1 (Proposition 9 predicts the same values); in beta-binomial groups it falls from 0.57 to 0.10 at ρ = 0.3 and becomes negative near ρ = 0.5 (−0.17 at ρ = 0.7). The result that selection stops short in random groups therefore holds with assortment only when the benefit never decreases; with goods spoiled by too many producers, assortment can make selection overshoot, which is why mean fitness falls in main-text Fig. 4B while the frequency of producers rises.

### S8. What depends on the Bernstein form

Bernstein polynomials appear throughout the paper, but not every result needs them. Some follow from elementary probability and would hold whatever basis the gradient were written in; others use properties that are specific to the Bernstein basis and its generalisations. We separate the two, and add the results that the Bernstein form gives directly.

#### S8.1 Gradients that are Bernstein polynomials

In random groups the gradient is a Bernstein polynomial whose coefficients are the gains from switching, Δ*b*_k_ − *c*. Two of our families keep this form exactly, with modified coefficients, and the third keeps a weaker form.

##### Proposition 10 (Bernstein representations)

i. In clonal mixtures,

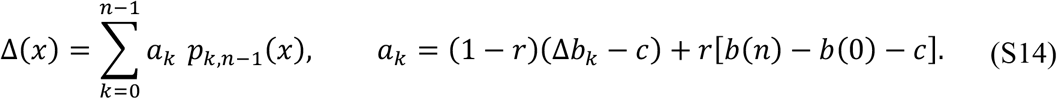

(ii) In founder groups with *f* founders, for every colony size *n*,

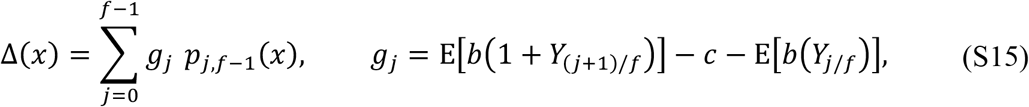

where *Y*_q_ is binomial (*n* − 1, *q*). (iii) In beta-binomial groups, Δ(*x*) = Σ_k_ {[1 + (*n* − 1)ρ]Δ*b*_k_ − *c*} *w*_k_(*x*), with *w*_k_(*x*) = BB(*k*; *n* − 1, *xs* + 1, (1 − *x*)*s* + 1). The weights sum to 1 and are totally positive in (*k*, *x*); for ρ → 0 they become the Bernstein basis.

*Proof.* (i) Proposition 2, with Σ_k_ *p*_k,n−1_ = 1. (ii) Let *j* be the number of cooperators among the other *f* − 1 founders of a focal individual’s group, binomial (*f* − 1, *x*) for cooperators and defectors alike. Given *j*, the partners of a cooperator are binomial (*n* − 1, (*j* + 1)/*f*) and those of a defector binomial (*n* − 1, *j*/*f*). (iii) Proposition 3 gives the form, and the weights sum to 1 because they are a probability distribution. Each weight is ∫ *p_k_*_,*n*−1_(*p*) μ*_x_*(*p*) d*p*, where the beta density μ*_x_*(*p*) is proportional to (1 − *p*)^s^ exp{*xs* ln[*p*/(1 − *p*)]}, a totally positive kernel in (*x*, *p*); so is *p*_k,n−1_(*p*) in (*k*, *p*), and the composition of totally positive kernels is totally positive (Karlin 1968). Both kernels are in fact strictly totally positive for *x* and *p* between 0 and 1, and so is their composition. ∎ (Parts (i) and (ii) checked numerically to 10^−14^.)

The weights in (iii) are exactly the basis that Stancu (1968) built from the Pólya urn to generalise Bernstein’s operator: wk(x) is Stancu’s weight of degree n − 1 with parameter ρ/(1 + ρ), evaluated at (ρ + (1 − ρ)x)/(1 + ρ). Total positivity is what makes the Bernstein basis useful for counting rest points: it implies that a weighted sum of the basis cannot change sign more often than its coefficients (Karlin 1968). When it is strict, as it is for the Bernstein basis and for the weights of beta-binomial groups at interior frequencies, the sum cannot have more zeros than that either, which is what the count of rest points needs. Karlin, of Karlin & Matessi (1983), also wrote the standard reference on total positivity.

##### Corollary 2 (number of rest points)

The number of interior rest points is at most the number of sign changes in the sequence of coefficients: *a*_k_ in clonal mixtures, *g*_j_ in founder groups, and [1 + (*n* − 1)ρ]Δ*b*_k_ − *c* in beta-binomial groups. In clonal mixtures and founder groups the gradient at *x* = 0 and *x* = 1 equals the first and last coefficient, so these decide whether cooperators can invade and whether defectors can.

This has three consequences that we could not have obtained by computing examples. First, founder groups with *f* founders have at most *f* − 1 interior rest points, whatever the colony size and the benefit. With two founders the gradient is linear in *x*, so the dynamics are one of the four regimes that Matessi & Jayakar (1976) found for linear fitness (dominance of either type, coexistence or bistability); with one founder it is the constant *b*(*n*) − *b*(0) − *c* of Proposition 5. Second, in clonal mixtures every gain from switching moves linearly, as *r* increases, toward the single value *b*(*n*) − *b*(0) − *c*. Once all the coefficients have its sign there is no interior rest point, so cooperation is lost if this value is negative and goes to fixation if it is positive. This gives an explicit sufficient level of assortment, the largest *r* at which some *a*_k_ still has the opposite sign. In the mild-decline example of main-text Fig. 4B this level is *r* = 0.126, where cooperation in fact goes to fixation (the exact level is 0.124); for the good with an optimal range (main-text Fig. 4A) it is 0.95, while cooperation is in fact lost at 0.82. Third, the bound holds for beta-binomial groups, although their gradient is not a polynomial in *x*. In 400 random cases per family the bound was never exceeded; it was attained in 265 clonal mixtures, 379 founder groups and 23 beta-binomial groups, so it is tight for the first two and conservative for the third.

### S8.2 Large colonies and the smoothing of steps

The coefficients *g*_j_ in equation (S15) are Bernstein polynomials of degree *n* − 1 of the benefit, evaluated on the grid of founder shares *j*/*f*. As *n* grows they converge to φ((*j* + 1)/*f*) − φ(*j*/*f*) − *c* whenever φ is continuous at the grid points, which is Bernstein’s (1912) proof of the Weierstrass approximation theorem; this gives Proposition 7 at once. Where φ has a step at a grid point, its value there is replaced in the limit by the mean of its values on the two sides (Section S6). The same fact explains why the harmful effect of fewer founders requires large colonies (Section S6). The Bernstein polynomial of a step is a smoothed step whose width shrinks only as 1/√*n*, so in small colonies sampling from the founders blurs the threshold, and the founders’ grid no longer matters.

### S8.3 Mean fitness

In random groups the average benefit E[*b*(*J*)] is the Bernstein polynomial of degree *n* of *b*, and its derivative is *n* times a Bernstein polynomial of degree *n* − 1 of the increments (Lorentz 1953). This derivative formula is the identity W̄′ = *nB*(*x*) − *c* of Section S7.2, which ties the gradient of selection to the slope of mean fitness and implies that mean fitness still rises with the frequency of producers at a stable mixture. With assortment the group composition is no longer binomial, the formula no longer applies, and equation (S13) and Proposition 9 measure the discrepancy.

### S8.4 What does not need the Bernstein form

Proposition 1 is a summation by parts that holds for any distributions of partners, and Theorem 1 is proved with threshold benefits, an argument close to the theory of stochastic orders; neither uses any property of the basis. The closed form and the monotonicity in Proposition 3 come from beta integrals and a counting argument. Theorem 2 and Proposition 9 are algebra once Proposition 2 is known, and the numbers in our examples could be computed directly. What the Bernstein form gave these results is a way of asking the question. In random groups the weights *D*_m_ are the Bernstein basis, the probabilities of being pivotal, so writing the gradient with assortment as a weighted sum of increments made the question ‘can assortment reduce cooperation?’ the same as ‘can a weight fall, or an increment be negative?’, and the paper is organised around these two possibilities.

### S8.5 Summary

Without the Bernstein form we would still have Proposition 1, Theorem 1 and the examples. We would not have the bounds on the number of rest points in clonal mixtures, founder groups and beta-binomial groups. We would also lack the end-point conditions, the exact reduction of founder groups of any size to a game with *f* players, the explanation of why the founder effect needs large colonies, and the link between the old population-genetic literature and current models of public goods games: β and γ of Karlin & Matessi (1983) and the gradient of Peña et al. (2015) are the same Bernstein polynomials (equation S2).

### S9. Reproduction of Matessi & Karlin (1986)

As in Section S1, the notation is that of the original papers. Matessi & Karlin (1986) considered groups of *N* individuals in which each member is, with probability α, a random offspring of one mating pair (a resident sibling) and otherwise a random newborn from the population (an intruder). Altruism is controlled by one diploid locus, with the altruist allele recessive; altruist homozygotes express altruism with probability *p* if residents and *q* if intruders. Fitness depends on the expected fraction θ of altruists in the group through their generalised CCF model with *a* = 0: non-altruists have fitness 1 + *b h*(θ) and altruists 1 + *b h*(θ) − *c*, with *h*(θ) = θ/(1 + *m*θ). We wrote the recursion for the genotype frequencies of adults (random mating, then group formation by mating type, then viability selection) and computed the stability of fixation of the altruist allele by iterating the linearised recursion from a rare non-altruist allele, renormalising the perturbation at each generation; the critical benefit-to-cost ratio *b*/*c* above which fixation is stable was found by bisection (*c* = 0.01, *p* = 1).

With a linear benefit (*m* = 0) the critical ratio is 2/α when intruders never express altruism (*q* = 0) and 2/α^2^ when they do (*q* = 1), as Hamilton’s rule with the corresponding relatedness predicts; both are reproduced to numerical precision (Fig. S7A). With a concave benefit and *q* = 0 the critical ratio is not monotone in α: for *m* = 2√2 it falls from 20.1 at α = 0.2 to a minimum of 16.5 near α = 0.5 and rises again to 18.5 at α = 1, so for 16.5 < *b*/*c* < 18.5 altruism is stable at fixation for intermediate proportions of siblings but not when the group is all siblings (Fig. S7B; their Figure 1). For *m* = 10 it rises throughout, from 60 at α = 0.2 to 132 at α = 1 (Fig. S7C). With *p* = 1 and *q* = 0 the critical ratio has a closed form. Near fixation of the altruist allele, the non-altruist allele is carried by heterozygotes, at frequency *u*, which do not express altruism. Groups whose parents are both altruist homozygotes (probability ≈ 1) have θ = α and contain heterozygotes only among the intruders, a fraction (1 − α)*u* of the group, each with fitness 1 + *bh*(α). Groups with one heterozygous parent (probability ≈ 2*u*) have θ = α/2, and half of their residents, a fraction α/2 of the group, are heterozygotes with fitness 1 + *bh*(α/2). Mean fitness is 1 + *bh*(α) − α*c* to leading order, so the frequency of heterozygotes is multiplied in each generation by λ = [(1 − α)(1 + *bh*(α)) + α(1 + *bh*(α/2))]/[1 + *bh*(α) − α*c*]. Fixation is stable (λ < 1) if and only if *b*[*h*(α) − *h*(α/2)] > *c*, which for *h*(θ) = θ/(1 + *m*θ) gives

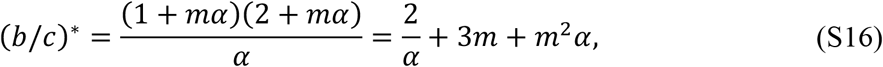

which the bisection reproduces to the precision of the computation, and which gives 2/α for *m* = 0. Its minimum is at α = √2/*m*, so the Hamilton Property fails, with the ratio rising with α for α > √2/*m*, whenever *m* > √2. If intruders express altruism with probability *q*, the same argument gives θ = α + (1 − α)*q* in groups of altruist homozygotes and θ − α/2 in groups with a heterozygous parent, and (*b*/*c*)* = 2θ(1 + *m*θ)(1 + *m*θ − *m*α/2)/α^2^, which is equation (S16) for *q* = 0 and 2/α^2^ for *m* = 0 and *q* = 1, and which the bisection also reproduces. When intruders also express altruism (*q* = 1), the critical ratio falls monotonically with α in all three cases (for *m* = 10 from 5,500 at α = 0.2 to 132 at α = 1). The violation therefore requires intruders that express altruism much less often than residents (the critical ratio is still not monotone up to *q* ≈ 0.11 for *m* = 2√2 and *q* ≈ 0.21 for *m* = 10): raising α then raises not only relatedness but also the fraction of altruists in the group at fixation (θ = α), into the range where the concave benefit is flat. This is the criterion of Theorem 1 at work. The benefit never decreases, so a violation of the Hamilton Property must come from the population structure, and it does: groups with different proportions of siblings differ in relatedness and also in the fraction of altruists that they contain, so they are not compared at the same frequency of altruism, as the criterion requires.

**Fig. S7.**
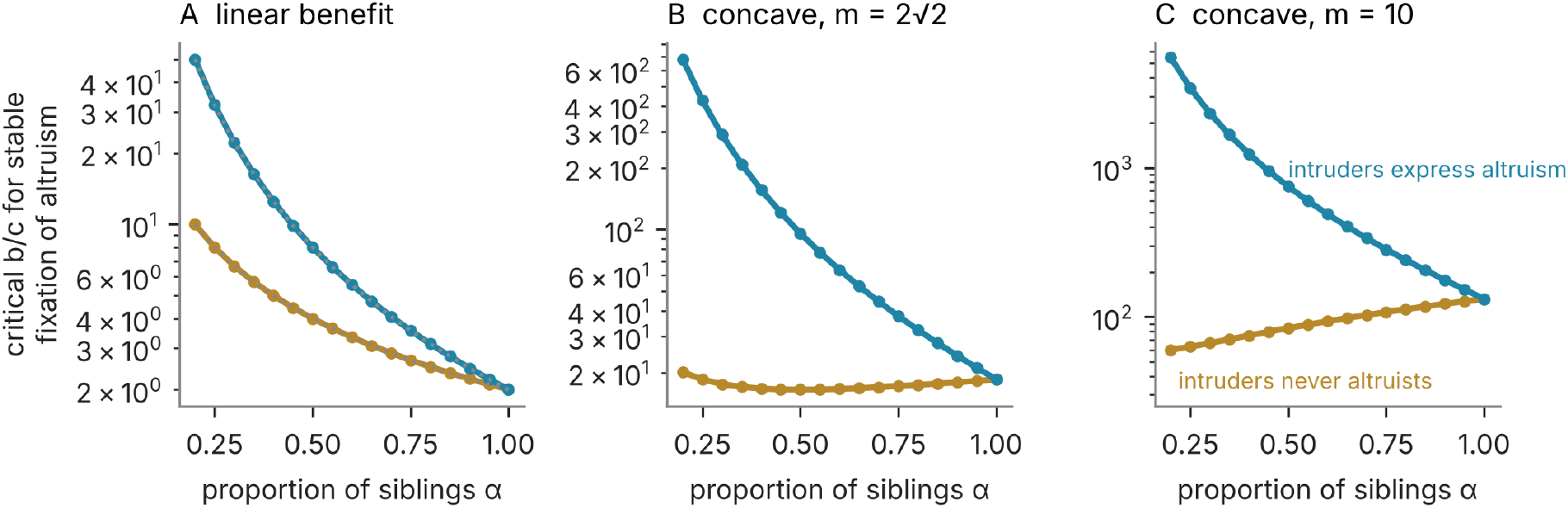
Critical benefit-to-cost ratio for stable fixation of a recessive altruist allele in the sib–intruder model of Matessi & Karlin (1986), against the proportion α of siblings in the group, when intruders never express altruism (gold) or express it like residents (blue). (*A*) Linear benefit (log scale); the computed values coincide with 2/α and 2/α^2^ (dotted lines, hidden under the symbols). (*B*) Concave benefit *h*(θ) = θ/(1 + *m*θ) with *m* = 2√2; the blue curve lies above the range shown except near α = 1. (*C*) *m* = 10 (log scale).

### S10. Evidence and candidate systems

#### Evidence

The view that assortment promotes cooperation rests on good evidence, but of a particular kind. In birds, cooperative breeding is associated with low promiscuity, and so with high relatedness within families (Cornwallis et al. 2010). In microbes, relatedness and spatial structure can be manipulated directly. Higher relatedness selected for more siderophore production in *Pseudomonas aeruginosa*, although less so when competition was local (Griffin et al. 2004). Cell–cell contacts confine siderophores inside clonal microcolonies of the same species (Julou et al. 2013), and in biofilms of *Vibrio cholerae* limited diffusion and fluid flow direct the products of chitin digestion to clone-mates (Drescher et al. 2014). Spatial range expansion favoured cooperators in yeast (Van Dyken et al. 2013; Datta et al. 2013). In a synthetic *Escherichia coli* system, variation in group composition let producers increase overall while losing within every group (Chuang et al. 2009). And high relatedness keeps cheaters in check in *Dictyostelium* (Gilbert et al. 2007). The effect is not universal: local competition can cancel it (Griffin et al. 2004), and a test for Simpson’s paradox in *P. aeruginosa* biofilms found none (Penn et al. 2012). Almost all these tests use goods whose benefit rises and levels off, compare high with low relatedness without measuring the shape of the benefit, and record the frequency of producers, not the productivity of the group. This is the case in which Theorem 1 says that assortment must help, so the evidence supports the common view where our results say it holds, and does not test either route to harm. Invertase offers a direct test. Growth is maximal at an intermediate frequency of producers (MacLean et al. 2010), but a population of producers probably still grows better than one of non-producers, so that *b*(*n*) − *c* > *b*(0). If so, clustering of clones should raise the frequency of producers (Theorem 2), as observed in expanding yeast populations, while it may lower the yield of the population (Section S7.2), which has not been measured.

Which systems fit which case? (i) Where groups grow clonally and the benefit rises and saturates, assortment should help. Examples are microbial colonies grown from single cells that secrete siderophores or antibiotic-degrading enzymes (consistent with experiments in which a viscous medium favours producers; Kümmerli et al. 2009), and tumour cells that produce growth factors with sigmoid benefits, such as IGF-II (Archetti et al. 2015). Fig wasps, the example of Cohen & Eshel (1976), have the structure of founder groups: a fig is entered by one to five foundresses, each laying many eggs (Herre & West 1997), and the males chew a communal exit hole for the females. But one male is often enough (Suleman et al. 2012), so the threshold falls within the first founder’s share, and fewer foundresses help. (ii) Overproduction is the most likely route to harm, and the best documented: invertase in yeast and acidity in tumours (Section S5), perhaps excess VEGF, which produces abnormal, leaky vessels, and virulence factors that kill the host before the pathogen is transmitted, whose producers are brought together by the bottlenecks of infection (van Leeuwen et al. 2015). In honey bees, colonies sired by several males keep the brood nest at a more stable temperature than colonies sired by one, because diverse response thresholds prevent excessive colony-level responses (Jones et al. 2004). Lower relatedness gives a better collective good because the response can overshoot, although here through conditional behaviour, not fixed types. (iii) The founder route needs groups started by a few individuals that grow very large, and a benefit that switches on steeply at an intermediate fraction of producers. Metastases meet the first condition: in a mouse model of breast cancer most metastases were seeded by clusters containing several clones (Cheung et al. 2016), which then grow to millions of cells. With growth factors whose benefit rises steeply, the number of founding clones could then change the frequency of producer cells in either direction. Infections founded through bottlenecks, with public goods controlled by quorum sensing, which switches production on steeply, are another candidate.

### S11. How to test these predictions

Previous experiments mostly asked whether more relatedness gives more producers. A test of the present results needs four additions: vary how producers are distributed across groups while holding their overall frequency fixed; measure the benefit independently, in well-mixed groups of known composition, so that predictions are computed and not fitted; record the yield of the group as well as the frequency of producers; and compare structures with the same pairwise relatedness. The cheapest single measurement is the comparison of pure cultures of producers and non-producers, *b*(*n*) − *c* against *b*(0), which decides the effect of clonal assortment (Theorem 2). Several systems allow such tests.

1. **Optogenetic yeast.** Optogenetic control of invertase sets the spatial pattern of producers and non-producers at a fixed fraction of producers (Le Bec et al. 2024). At high sucrose, where glucose is used less efficiently, this tests overproduction: if a population of producers grows better than one of non-producers, clustering should raise the frequency of producers while it may lower the yield of the population. The range-expansion experiments (Van Dyken et al. 2013; Datta et al. 2013) could be repeated with yield as an outcome.
2. **Droplets or microwells seeded with a fixed number of founders.** Seeding each droplet with a fixed number of cells of random type, letting them grow and then pooling them reproduces the founder model exactly. With a good controlled by quorum sensing, which switches on steeply, two founders should do worse than three when producers are rare (Section S6).
3. **Synthetic systems with controlled group composition.** Systems in which the variance of group composition is set by design (Chuang et al. 2009) can compare distributions with the same variance but different shape, which tests whether pairwise relatedness is enough.
4. **Tumour spheroids and organoids.** Spheroids seeded from one, two or three cells drawn from producer and non-producer lines, such as glycolytic cells and cells with reduced glycolysis, or producers and non-producers of IGF-II (Archetti et al. 2015), test the Warburg case and steep benefits. In vivo, multicolour lineage tracing counts the founding clones of each metastasis (Cheung et al. 2016).
5. **Infections with controlled bottlenecks.** In *Bacillus thuringiensis* the spore dose per host controls the number of founders of an infection (van Leeuwen et al. 2015); host-killing time and spore yield would show whether high relatedness selects for more toxin than maximises spore yield.
6. **Social insects with controlled numbers of mates.** Instrumental insemination produces honey bee colonies sired by one or by several males (Jones et al. 2004). With steep collective benefits in large colonies, the model predicts that two mates can do worse than three but one never worse than two (Section S6.1); measuring how many workers join a collective task, and colony output, against the number of patrilines would test this.
7. **Laboratory public goods games with people.** The benefit can be made to fall when too many contribute, and matching can be made assortative, which tests the conditions exactly, although behaviour is learned, not inherited.

The optogenetic and droplet experiments are the most decisive, because each controls the variable that the theory is about.

### S12. Extended discussion

#### S12.1 Why the general question remained open

If assortment can reduce cooperation in nonlinear public goods, and special violations of the Hamilton Property were found forty years ago, why has the general question not been answered? Several reasons may have combined.

1. **The early results were published in population genetics.** Karlin and Matessi framed them as kin selection and the Hamilton Property, partly in a book chapter, and the literature on nonlinear public goods games that grew from the 1990s rarely cited them.
2. **The violations looked like genetic technicalities.** They depended on diploid genetics, penetrance and sibling groups joined by intruders, and were studied only at invasion and fixation. Matessi (1988) himself showed that Hamilton’s rule returns under weak penetrance.
3. **The most widely used methods cannot show the effect.** Inclusive-fitness models of mixed strategies describe small changes in the probability of expressing a behaviour, that is, weak penetrance. (Models of pure strategies under weak selection can show it, through higher-order association, Ohtsuki 2014, but have not asked when assortment as a whole helps.) As long as helping never lowers the payoff of others (*e*_k_ ≥ 0), relatedness then always helps, because the averaging weights do not depend on relatedness (equation S2; Peña et al. 2015). The effect appears only when producers and non-producers are distinct types, so that assortment changes how producers are distributed across groups. A method chosen for its generality thus excluded the effect by construction, which may be the most important of these reasons.
4. **The definition of altruism excluded the interesting cases.** In that work altruism required a positive cost and a positive benefit at every group composition. This leaves out thresholds, where the pivotal producer gains from producing, and goods that are harmful in excess, which are where the effects of assortment are clearest.
5. **The literature on nonlinear public goods answered a weaker question.** It showed that cooperation does not need assortment (Archetti & Scheuring 2012), and it seemed natural that adding assortment could only help further.
6. **Counterexamples were attributed to other causes:** the snowdrift game in the case of lattices (Hauert & Doebeli 2004), the structure of graphs (Peña et al. 2016), competition among relatives (Taylor 1992). The lattice result did change views, because it was simple and general; the violations of Karlin and Matessi, tied to genetic details, did not.
7. **Goods that are harmful in excess seemed exceptional,** although invertase in yeast, the acidity of glycolytic tumours and host exploitation by parasites are examples (Section S5).

More generally, the view that assortment promotes cooperation is stated for cooperation in general (Nowak 2006; Fletcher & Doebeli 2009) but was derived mostly from additive games, in which cooperating always costs the cooperator, and the methods used since then preserve the conditions under which it holds. It was therefore rarely put to a test it could fail.

#### S12.2 Cooperation, not altruism

We speak of cooperation and of producers, not of altruism. In a public goods game a producer is always less fit than the non-producers in its own group, which makes it an altruist in the sense of Matessi & Jayakar (1976) (a definition Matessi later regarded as describing cooperation rather than altruism (C. Matessi, personal communication)) and of Wilson (1990); but at a threshold a pivotal producer gains from producing, so producers are not always altruists in the stricter sense of Hamilton (1964) and Karlin & Matessi (1983), in which producing must lower the producer’s own fitness. The label does not change the problem. Biology and medicine care about how much of a good is produced, by microbes secreting enzymes or by cancer cells secreting growth factors, and about whether population structure raises or lowers that amount, whatever the behaviour is called. In random groups the population settles where more producers would still raise mean fitness (Section S7.2), so whether assortment increases or decreases production is a question about the size of the social dilemma. The stricter definition of altruism also excluded exactly the cases in which public goods are most interesting, thresholds and goods that are harmful in excess, and that exclusion is part of why the earlier results on impairment never reached the literature on public goods.

#### S12.3 Relatedness as a weight is not assortment

Relatedness is often used as a weight on partners’ payoffs, as in inclusive-fitness calculations with mixed strategies. In the volunteer’s dilemma this gets the direction of the effect right but the group-level outcome wrong: at the same relatedness, as long as volunteers and non-volunteers coexist, pure strategies with assortment give less provision than mixed strategies (Section S4.3), because volunteers are clumped in some groups and absent from others, and more provision once assortment is strong enough to take volunteers to fixation. Relatedness estimated from pairs therefore does not predict how often a threshold good is produced; that requires the distribution of producers across groups.

#### S12.4 Mean fitness

In random groups more producers would raise mean fitness at every stable mixture: selection stops short. With assortment and goods spoiled by too many producers, selection can overshoot (Proposition 9), and in the three examples of main-text Fig. 4 mean fitness fell with assortment at every level, and in the Warburg example at all but the weakest levels, even where the frequency of producers rose. Assortment also lowers the average benefit at a fixed frequency of producers whenever the benefit is concave, because it spreads the composition of groups. Kin structure and spatial clustering, which are usually expected to make public goods more efficient, can make them less efficient when the goods are harmful in excess.

#### S12.5 Implications

Predicting the effect of population structure on a public good requires two things: the shape of the benefit and the distribution of producers across groups. Relatedness alone is not enough. The first question is simple: is a group of producers fitter than a group of non-producers by more than the cost? In microbes this can be measured by comparing pure cultures of producers and non-producers; for yeast invertase, growth is maximal at an intermediate frequency of producers (MacLean et al. 2010). In tumours, cancer cells grow as clones and their spatial clustering varies. Goods such as the acidity produced by glycolysis (Archetti 2014) and some growth factors are harmful in excess, so our results suggest that clustering of producer cells could reduce their frequency instead of increasing it, and that treatments that change clustering could have effects opposite to those expected from kin selection.

#### S12.6 The criterion in plain terms

In plain terms the condition is this. Suppose the good needs at least *m* producers in a group. A producer is more likely than a non-producer to be in a group that reaches *m*, if only because it counts itself; call the difference the producer’s advantage. Assortment cannot hurt cooperation if two things hold: the benefit never falls as producers are added, and assortment widens the producer’s advantage whatever the value of *m*. Then, whatever the shape of the benefit (a threshold, a sigmoid, a saturating curve), more assortment means more cooperation.

Clonal groups are the simplest case in which the condition holds. Suppose that some groups are clones, made only of producers or only of non-producers, and the rest are formed at random. In a population with 30% producers and large groups, a group formed at random almost never has two thirds of producers, whether one is a producer or not, so at that threshold the producer’s advantage is close to zero. A producer in a clonal group always reaches the threshold and a non-producer in a clonal group never does, so the advantage grows with the fraction of clonal groups, and the same is true whatever the threshold. Groups formed by members copying each other’s type also widen the advantage at every threshold.

It can fail in two ways. If the good is harmful in excess, assortment puts producers in groups that already have too many of them. And if groups are founded by a few individuals, raising relatedness by reducing the number of founders can lower the advantage for some *m*: it is like playing the game in a smaller group, which can be worse when the benefit rises steeply. Suppose the good needs just under two thirds of the group to be producers. With three founders, a producer’s group reaches this if at least one of the other two founders is a producer, and a non-producer’s group only if both are; with two founders, a producer’s group reaches it only if the other founder is a producer, and a non-producer’s group never does. When fewer than half of the population are producers, the producer’s advantage is smaller with two founders than with three, although relatedness is higher.

This is why pairwise relatedness is not a reliable guide. Relatedness is a single number, the correlation between the types of two members of a group. It fixes the total advantage that assortment gives to producers, the factor 1 + (*n* − 1)*r* of Hamilton’s rule, but not how that advantage is spread over groups with few or many producers. With an additive benefit only the total matters. With a nonlinear benefit the spread matters too, and a population with higher relatedness can select less strongly for cooperation than one with lower relatedness.

#### S12.7 Limitations

We assumed exchangeable groups, a large population with replicator dynamics, two types and a fixed process of group formation. We did not include competition among relatives, which on its own can cancel the effect of relatedness (Taylor 1992), or the evolution of assortment itself, which could respond to the shape of the benefit. Founder groups of finite size were analysed only for the threshold benefit, and the results for beta-binomial groups with declining benefits are numerical except in the limit of weak assortment (equation S11). Diploid genetics, as in the models of Matessi and Karlin, adds another route to violation, through the coupling of relatedness and expression, which we discussed but did not model.

Many causes of assortment are not covered by our model: partner choice, conditional behaviour or explicit spatial dynamics, for example.

