## Supplementary material for "Positive assortment can impair the evolution of public goods": s01_weights_and_criterion.txt

sum of weights = 1+(n-1)r, max error 4.3e-14 | relatedness equals the parameter, max error 1.5e-14
random groups: weights = Bernstein basis, max error 1.1e-16
clonal mixture: D_m = r + (1-r) p_{m-1,n-1}(x), max error 6.7e-16
beta-binomial closed form (Eq. 3), max error 5.4e-14
most negative change of a weight as rho rises (beta-binomial): -5.2e-14
most negative change of a weight as r rises (clonal): 0.0e+00
most negative change of a weight as founders fall (f 60..1): -0.011
founder example n=40, x=0.3: D_25(f=2) - D_25(f=3) = -0.011
criterion: gradient lower at higher rho for a non-decreasing benefit, cases: 0 of 2000
beta-binomial: partners not stochastically ordered in 2103 of 3000 random comparisons
