## Supplementary material for "Positive assortment can impair the evolution of public goods": s04_founders.txt

== threshold exactly two thirds, three founders, x = 0.3: exact weight on the threshold step, and its limit
  n = 300: 0.2737
  n = 3000: 0.2609
  n = 30000: 0.2569
  limit with half steps: 0.2550; single binomial term 2x(1 - x): 0.4200
  threshold 62%, n = 3000: 0.4200; limit 0.4200
== large colonies, threshold at 0.62, c = 0.3 (stable includes x=1 when stable)
  f=1: interior []  x=0 stable False  x=1 stable True
  f=2: interior [(0.3, 'u')]  x=0 stable True  x=1 stable True
  f=3: interior [(0.1838, 'u'), (0.8162, 's')]  x=0 stable True  x=1 stable False
  f=4: interior [(0.4126, 'u'), (0.867, 's')]  x=0 stable True  x=1 stable False
  f=5: interior [(0.5505, 'u'), (0.8956, 's')]  x=0 stable True  x=1 stable False
  f=6: interior [(0.4813, 'u'), (0.7112, 's')]  x=0 stable True  x=1 stable False
  f=7: interior [(0.5809, 'u'), (0.7456, 's')]  x=0 stable True  x=1 stable False
  f=8: interior []  x=0 stable True  x=1 stable False
  f=9: interior []  x=0 stable True  x=1 stable False
  f=10: interior []  x=0 stable True  x=1 stable False
== large colonies, logistic slope 6, midpoint 0.5, c = 0.1
  f=1: interior []  x=0 stable False  x=1 stable True
  f=2: interior []  x=0 stable False  x=1 stable True
  f=3: interior []  x=0 stable False  x=1 stable True
  f=4: interior []  x=0 stable False  x=1 stable True
  f=5: interior [(0.0119, 'u'), (0.9881, 's')]  x=0 stable True  x=1 stable False
  f=6: interior [(0.0728, 'u'), (0.9272, 's')]  x=0 stable True  x=1 stable False
  f=7: interior [(0.1273, 'u'), (0.8727, 's')]  x=0 stable True  x=1 stable False
  f=8: interior [(0.1773, 'u'), (0.8227, 's')]  x=0 stable True  x=1 stable False
  f=9: interior [(0.2246, 'u'), (0.7754, 's')]  x=0 stable True  x=1 stable False
  f=10: interior [(0.271, 'u'), (0.729, 's')]  x=0 stable True  x=1 stable False
== logistic scan: one founder fewer lowered the stable mixture in 45 of 2255 comparisons
   and raised the tipping point in 45 of 1792; producers eliminated in 0
   (compared where both numbers of founders have a stable state with producers, or both a tipping point below it; in 71 more
    comparisons the tipping point disappeared with one founder fewer)
   all with f-1 < sigma/(2 ln 9)? True
== sharp threshold, away from grid points: one founder fewer lowered the stable mixture in 150 of 316 comparisons
   and raised the tipping point in 150 of 304; both in 0; producers eliminated in 0
   falls of the stable mixture: median 0.009, largest 0.087, above 0.05 in 7
   rises of the tipping point: median 0.009, largest 0.087, above 0.05 in 7
== rule for a sharp threshold (SI Proposition 8): followed in 300 of 300 comparisons with 2 <= k <= f - 1, away from grid points
   (150 with the same number needed: tipping point raised; 150 with one fewer needed: stable state lowered)
   the other 16 comparisons had k = 1 or k = f, and one founder fewer moved a rest point against producers in 0 of them
   191 comparisons had the threshold exactly on a grid point (a multiple of 1/f or 1/(f - 1)), where the rule does not apply:
   one founder fewer lowered the stable mixture in 40 of them and raised the tipping point in 40, one or the other in 80, both in 0; producers eliminated in 0
saved tableS_founder_steps.csv (3360 comparisons)
== share of comparisons in which one founder fewer lowered the stable mixture or raised the tipping point, by slope
  slope 5: 0 of 363 (0.0%)
  slope 10: 0 of 420 (0.0%)
  slope 20: 0 of 475 (0.0%)
  slope 40: 14 of 494 (2.8%)
  slope 80: 76 of 503 (15.1%)
  slope sharp: 300 of 316 (94.9%)
== finite colonies, threshold 0.62, c = 0.3: rest points
  n=20 f=2: [(0.1633, 'u')]  x=1 stable True
  n=20 f=3: [(0.2476, 'u')]  x=1 stable True
  n=80 f=2: [(0.2884, 'u')]  x=1 stable True
  n=80 f=3: [(0.2208, 'u'), (0.9324, 's')]  x=1 stable False
  3 -> 2 founders: smallest colony with a falling weight n = 36  (n-1 has none: True)
  4 -> 3 founders: smallest colony with a falling weight n = 58  (n-1 has none: True)
  5 -> 4 founders: smallest colony with a falling weight n = 81  (n-1 has none: True)
  6 -> 5 founders: smallest colony with a falling weight n = 105  (n-1 has none: True)
  7 -> 6 founders: smallest colony with a falling weight n = 129  (n-1 has none: True)
  8 -> 7 founders: smallest colony with a falling weight n = 154  (n-1 has none: True)
== Fig. 2B: 3 -> 2 founders at c = 0.3: tipping point 0.184 -> 0.300, stable state 0.816 -> 1.000
            4 -> 3 founders at c = 0.3: tipping point 0.413 -> 0.184, stable state 0.867 -> 0.816
== Fig. 2C: steps to one founder fewer that lower the stable state or raise the tipping point: 5 (producer founders needed: [5, 4, 4, 3, 2, 2, 1])
saved fig2_founders.png
