## Supplementary material for "Positive assortment can impair the evolution of public goods": s07_matessi_karlin.txt

m=0.000 q=0.0: [10.0, 8.0, 6.67, 5.71, 5.0, 4.44, 4.0, 3.64, 3.33, 3.08, 2.86, 2.67, 2.5, 2.35, 2.22, 2.11, 2.0]
m=0.000 q=1.0: [50.0, 32.0, 22.22, 16.33, 12.5, 9.88, 8.0, 6.61, 5.56, 4.73, 4.08, 3.56, 3.13, 2.77, 2.47, 2.22, 2.0]
m=2.828 q=0.0: [20.09, 18.49, 17.55, 17.0, 16.69, 16.53, 16.49, 16.52, 16.62, 16.76, 16.94, 17.15, 17.39, 17.64, 17.91, 18.19, 18.49]
m=2.828 q=1.0: [678.7, 425.71, 289.61, 208.36, 156.14, 120.7, 95.6, 77.22, 63.38, 52.72, 44.35, 37.68, 32.27, 27.83, 24.16, 21.08, 18.49]
m=10.000 q=0.0: [60.0, 63.0, 66.67, 70.71, 75.0, 79.44, 84.0, 88.64, 93.33, 98.08, 102.86, 107.67, 112.5, 117.35, 122.22, 127.11, 132.0]
m=10.000 q=1.0: [5500.0, 3432.0, 2322.22, 1661.22, 1237.5, 950.62, 748.0, 600.0, 488.89, 403.55, 336.73, 283.56, 240.62, 205.54, 176.54, 152.35, 132.0]
closed form 2/a + 3m + m^2 a (q = 0): max relative error 1.198082833316334e-06
linear benefit, q = 1: compare 2/alpha^2: 6.194356870999594e-08
closed form for any q: max relative error against the bisection (m = 0, 2 sqrt 2, 10; q = 0, 0.05, 0.1, 0.2, 0.5, 1; alpha = 0.2, 0.35, 0.5, 0.8, 1): 1.1980813978684779e-06
m=2.828: the closed form is not monotone in alpha (0.2 to 1) up to q = 0.111
m=10.000: the closed form is not monotone in alpha (0.2 to 1) up to q = 0.207
saved figS7_matessi_karlin.png
