## Supplementary material for "Positive assortment can impair the evolution of public goods": s10_si_figures.txt

== Warburg example, clonal: glycolytic cells at 0.321 without assortment; lost from 0.062 on this grid; mean fitness 0.931 without assortment, highest 0.931 at 0.000, 0.000 at 0.08
== Warburg example, beta: glycolytic cells at 0.321 without assortment; lost from 0.633 on this grid; mean fitness 0.931 without assortment, highest 0.947 at 0.017, 0.000 at 0.70
saved figS1_warburg.png
== founder groups, n = 40, x = 0.3: the weight is lower with 2 founders than with 3 at 3 of 40 thresholds (m = 24 to 26); largest fall 0.0110 at m = 25
   D_25: 0.3646 with 3 founders, 0.3536 with 2 (fall 0.0110)
== founder groups, n = 200, x = 0.3: the weight is lower with 2 founders than with 3 at 27 of 200 thresholds (m = 106 to 132); largest fall 0.1138 at m = 119
saved figS2_founder_weights.png
== logistic scan: 90 harmful comparisons in 12 cells (slope, founders after removal); all below the line f - 1 = slope / (2 ln 9): True
saved figS3_slope.png
== rule map: of 5249 pairs (h, f), tipping point raised in 2189, stable mixture lowered in 2189, neither in 674, on a grid point (excluded) in 197
   share of steps in which one producer founder fewer is needed, minus h: largest difference 0.030 for f up to 30, 0.0033 for f up to 300
saved figS4_rule_map.png
== smallest colony in which a weight falls: {3: 36, 4: 58, 5: 81, 6: 105, 7: 129, 8: 154}; about 23.6 more members for each additional founder
== queen with f mates, threshold 0.76, c = 0.2, large colonies (tipping point, stable state): 8: (0.573, 1.000), 7: (0.537, 1.000), 6: (0.577, 1.000), 5: (0.530, 1.000), 4: (0.581, 1.000), 3: (0.514, 1.000), 2: (0.585, 1.000), 1: (0.447, 1.000)
   steps to one mate fewer that hurt a rest point by more than 0.01: 3
saved figS5_colonies_mates.png
