## Supplementary material for "Positive assortment can impair the evolution of public goods": README.md

# Positive assortment can impair the evolution of public goods — code

Code for: Archetti M. *Positive assortment can impair the evolution of public goods* (submitted).

It reproduces every figure and every number reported in the main text and the SI Appendix.

## Requirements

Python 3.10 or later with NumPy, SciPy and Matplotlib (`pip install -r requirements.txt`).

## Running

```bash
bash run_all.sh            # runs every script; figures and numbers go to outputs/
python scripts/s04_fig2_founders.py   # or run one script
```

Each script writes the numbers it reproduces to `outputs/<script>.txt` and its figure, if any, to `outputs/*.png`. The full run takes about an hour on a laptop; the slowest scripts are `s03`, `s04` and `s06`.

## What each script reproduces

| Script | Paper |
|---|---|
| `s01_weights_and_criterion.py` | Weights and their sum (Eq. 2); random groups give the Bernstein basis; clonal and beta-binomial weights (Eq. 3; SI Propositions 2–3); every weight rises with relatedness in clonal and beta-binomial groups but not in founder groups (D₂₅ example); the criterion (Theorem 1) on random benefits; stochastic order fails in 2,103 of 3,000 comparisons |
| `s02_fig1_weights.py` | Main-text Fig. 1: weights in beta-binomial groups and clonal mixtures at four levels of relatedness (n = 20, x = 0.3); the same at three other frequencies of producers; the largest weight against group size. Also checks that every weight rises with relatedness at every frequency for n = 5, 20 and 100 |
| `s03_fig3_declining_benefits.py` | Main-text Fig. 3 and all numbers on goods harmful in excess: rest points, mean fitness, loss and fixation thresholds, where the tipping point disappears, Theorem 2 and Proposition 9, slopes of mean fitness (SI S7.2), the level of clonal assortment from the coefficients (SI S8.1) and the exact level at which producers are lost or go to fixation in clonal mixtures (after Theorem 2), the Warburg example |
| `s04_fig2_founders.py` | Main-text Fig. 2 and SI Section S6: large-colony rest points, the scan over logistic benefits and a sharp threshold, the check of the rule for a sharp threshold (SI Proposition 8: with one founder fewer both rest points rise if the number of producer founders needed is unchanged, and both fall if it drops by one) (how often one founder fewer lowers the stable mixture or raises the tipping point, and by how much), finite colonies of 20 and 80, the smallest colonies in which a weight falls. For the sharp threshold, the comparisons in which the threshold is a multiple of 1/f or 1/(f - 1) are counted separately: there the large-colony limit has two half steps (`core.step` returns 1/2 at the threshold), which the script checks against exact weights in colonies of 300 to 30,000, and the rule does not apply. Saves every comparison of the scans (with a column `on_grid`) and the smallest colonies as tables for `s10` |
| `s05_volunteers_dilemma.py` | Volunteer's dilemma (Table S2), provision of threshold goods and fixation thresholds (SI S7.1), Fig. S6 |
| `s06_patrilines_fission.py` | Colonies of a queen with several mates and group fission (SI S6.1–S6.2). A threshold equal to one of the possible local frequencies counts half, as in `s04`. The immigration probability of group fission, ν in SI S6.2, is `m` in the code and its output |
| `s07_matessi_karlin.py` | Reproduction of Matessi & Karlin (1986), closed form of the critical ratio (also for intruders that express altruism with any probability q), Fig. S7 |
| `s08_bernstein.py` | Bernstein representations and bounds on the number of rest points (SI S8, Proposition 10, Corollary 2) |
| `s09_largest_cost.py` | The largest cost that a threshold good can bear at the same relatedness in clonal mixtures, beta-binomial groups and founder groups (main-text section 'The same relatedness can sustain very different costs'; SI S6.3; where hf is an integer the large-group weight of founder groups is the mean of two binomial terms, through `core.step`); writes `outputs/tableS_largest_cost.csv`; main-text Fig. 4 (the largest cost against relatedness in large groups and in groups of 100) |
| `s10_si_figures.py` | SI Figs. S1 to S5: the Warburg example; weights in founder groups; how steep a smooth benefit must be; the rule of Proposition 8 over every threshold and number of founders; colony size and colonies of a queen with several mates. Reads `tableS_founder_steps.csv` and `tableS_smallest_colony.csv`, which `s04` saves, so run `s04` first |
| `s11_concept_figures.py` | Two figures without results, for a general audience: the opening figure (four ways of forming groups at the same frequency of producers, three of them at relatedness 1/2; four shapes of the benefit) and the closing summary diagram (`fig_idea.png`, `fig_summary.png`). The only numbers are the expected numbers of groups of each composition, printed to `s11_concept_figures.txt` |

Note on figure numbers. In the manuscript with the two figures of `s11_concept_figures.py`, the opening figure is Fig. 1 and the summary is Fig. 6, so the figures made by `s02`, `s04`, `s03` and `s09` (`fig1_weights.png`, `fig2_founders.png`, `fig3_declining_benefits.png`, `fig4_largest_cost.png`) are Figs 2 to 5. File names and the table above keep the earlier numbers.


## Library (`src/assortpg`)

- `core.py`: partners of producers and non-producers, the weights *D*ₘ, the gradient, the three families of population structure (beta-binomial, clonal mixture, founder groups), rest points, mean fitness, the large-colony limit of founder groups, benefit functions.
- `structures.py`: colonies of a queen with several mates; group fission.
- `vd.py`: volunteer's dilemma with mixed strategies and with assortment.
- `mk1986.py`: the sib–intruder model of Matessi & Karlin (1986).

## Notes

- Rest points are found as sign changes of the gradient on a grid of frequencies, refined by root finding.
- Thresholds in finite groups use the smallest integer *m* ≥ *u*₀*n*, computed so that floating-point error cannot move it by one (`threshold_index`).
- All numerical results were also checked with independently written code.

## Licence

MIT (see `LICENSE`).
