## Supplementary material for "Positive assortment can impair the evolution of public goods": _setup.py

```
import os, sys
ROOT = os.path.abspath(os.path.join(os.path.dirname(__file__), '..'))
sys.path.insert(0, os.path.join(ROOT, 'src'))
OUT = os.path.join(ROOT, 'outputs'); os.makedirs(OUT, exist_ok=True)
class Report:
    """Print and save the numbers a script reproduces."""
    def __init__(self, name): self.f = open(os.path.join(OUT, name + '.txt'), 'w')
    def __call__(self, *a):
        s = ' '.join(str(x) for x in a); print(s); self.f.write(s + '\n'); self.f.flush()
```
