## Supplementary material for "Positive assortment can impair the evolution of public goods": s01_weights_and_criterion.py

```
"""Main text: Proposition 1 (weights), the criterion (Theorem 1), clonal and beta-binomial
weights (Propositions 2-3), stochastic order, founder example. SI Sections S2-S3."""
from _setup import *
import numpy as np
from scipy.stats import binom
from assortpg.core import *
R = Report('s01_weights_and_criterion'); rng = np.random.default_rng(1)
# 1. weights sum to 1 + (n-1) r; Bernstein basis in random groups; Prop 2 and 3 closed forms
e1 = e2 = e3 = e4 = 0
for _ in range(2000):
    n = int(rng.integers(2, 40)); x = rng.uniform(0.02, 0.98); r = rng.uniform(0.01, 0.98)
    for fam in (fam_beta, fam_clonal):
        pC, pD = fam(n, x, r); D = weights(pC, pD)
        e1 = max(e1, abs(D.sum() - (1 + (n - 1) * relatedness_from_partners(pC, pD))))
        e4 = max(e4, abs(relatedness_from_partners(pC, pD) - r))
    D0 = weights(*fam_beta(n, x, 0)); e2 = max(e2, abs(D0 - binom.pmf(np.arange(n), n - 1, x)).max())
    Dc = weights(*fam_clonal(n, x, r)); e3 = max(e3, abs(Dc - (r + (1 - r) * binom.pmf(np.arange(n), n - 1, x))).max())
R('sum of weights = 1+(n-1)r, max error', f'{e1:.1e}', '| relatedness equals the parameter, max error', f'{e4:.1e}')
R('random groups: weights = Bernstein basis, max error', f'{e2:.1e}')
R('clonal mixture: D_m = r + (1-r) p_{m-1,n-1}(x), max error', f'{e3:.1e}')
e = 0
for _ in range(1000):
    n = int(rng.integers(2, 40)); x = rng.uniform(0.02, 0.98); rho = rng.uniform(0.01, 0.98); s = (1 - rho) / rho
    D = weights(*fam_beta(n, x, rho)); k = np.arange(n)
    e = max(e, abs(D - (1 + (n - 1) * rho) * bb_pmf(k, n - 1, x * s + 1, (1 - x) * s + 1)).max())
R('beta-binomial closed form (Eq. 3), max error', f'{e:.1e}')
# 2. monotonicity of every weight
def worst(fam, pars):
    w = 0
    for n in range(3, 41):
        for x in np.linspace(0.01, 0.99, 99):
            Ds = [weights(*fam(n, x, p)) for p in pars]
            w = min(w, min((Ds[i + 1] - Ds[i]).min() for i in range(len(Ds) - 1)))
    return w
R('most negative change of a weight as rho rises (beta-binomial):', f'{worst(fam_beta, list(np.linspace(0, .99, 100))):.1e}')
R('most negative change of a weight as r rises (clonal):', f'{worst(fam_clonal, list(np.linspace(0, 1, 51))):.1e}')
R('most negative change of a weight as founders fall (f 60..1):', f'{worst(fam_founder, list(range(60, 0, -1))):.3f}')
D3, D2 = weights(*fam_founder(40, 0.3, 3)), weights(*fam_founder(40, 0.3, 2))
R('founder example n=40, x=0.3: D_25(f=2) - D_25(f=3) =', round(D2[24] - D3[24], 4))
# 3. Theorem 1 numerically: ordered weights -> ordered gradient for random non-decreasing benefits
viol = 0
for _ in range(2000):
    n = int(rng.integers(2, 30)); x = rng.uniform(0.02, 0.98); r1, r2 = np.sort(rng.uniform(0, 0.95, 2))
    b = np.concatenate([[0], np.cumsum(rng.exponential(1, n))]); c = rng.uniform(0, 1)
    g1 = gradient(b, c, *fam_beta(n, x, r1)); g2 = gradient(b, c, *fam_beta(n, x, r2))
    viol += g2 < g1 - 1e-10
R('criterion: gradient lower at higher rho for a non-decreasing benefit, cases:', viol, 'of 2000')
# 4. stochastic order of partners fails although weights are ordered
rng4 = np.random.default_rng(4); cnt = 0
tail = lambda p: np.cumsum(p[::-1])[::-1]
for _ in range(3000):
    n = int(rng4.integers(3, 30)); x = rng4.uniform(0.02, .98); r1, r2 = np.sort(rng4.uniform(0.01, 0.95, 2))
    C1, D1 = fam_beta(n, x, r1); C2, D2_ = fam_beta(n, x, r2)
    ok = np.all(tail(C2) >= tail(C1) - 1e-12) and np.all(tail(D2_) <= tail(D1) + 1e-12)
    cnt += not ok
R('beta-binomial: partners not stochastically ordered in', cnt, 'of 3000 random comparisons')
```
