## Supplementary material for "Positive assortment can impair the evolution of public goods": s02_fig1_weights.py

```
"""Main-text Fig. 1: weights D_m in beta-binomial groups and clonal mixtures.
Row 1: the weights at four levels of relatedness (n = 20, x = 0.3). Row 2: the same at three other frequencies of
producers. Row 3: the largest weight against group size."""
from _setup import *
import numpy as np
from assortpg.core import weights, fam_beta, fam_clonal
from assortpg.plotstyle import plt, INK
from matplotlib.colors import to_rgb
R = Report('s02_weights_figure')
ramp = lambda t: tuple((1 - t) * np.array(to_rgb("#b9dce6")) + t * np.array(to_rgb("#135a72")))
FAMS = [(fam_beta, 'ρ', 'beta-binomial groups'), (fam_clonal, 'r', 'clonal mixture')]
LEVELS = [0, 0.1, 0.3, 0.6]; MUTED2 = '#555555'
# ---------------------------------------------------------------- numbers
xs = np.linspace(0.01, 0.99, 99)
R('== every weight rises with relatedness at every frequency x = 0.01..0.99 (0 to 0.1, 0.1 to 0.3, 0.3 to 0.6), smallest rise:')
for fam, _, lab in FAMS:
    for n in (5, 20, 100):
        lo = min((weights(*fam(n, x, b)) - weights(*fam(n, x, a))).min() for x in xs for a, b in zip(LEVELS[:-1], LEVELS[1:]))
        R(f'   {lab}, n = {n}: {lo:.2e}'); assert lo > 0
NS = np.unique(np.round(np.geomspace(2, 400, 40)).astype(int))
BIG = {lab: {p: np.array([weights(*fam(n, 0.3, p)).max() for n in NS]) for p in LEVELS} for fam, _, lab in FAMS}
R(f'== largest weight at x = 0.3, by group size and relatedness ({len(NS)} group sizes from {NS[0]} to {NS[-1]})')
for lab in BIG:
    for n in (5, 20, 100, 400):
        k = int(np.argmin(abs(NS - n))); R(f'   {lab}, n = {NS[k]}: ' + ', '.join(f'{p}: {BIG[lab][p][k]:.3f}' for p in LEVELS))
k20, k400 = int(np.argmin(abs(NS - 20))), len(NS) - 1
R(f'   random groups: largest weight times sqrt(2 pi (n - 1) x (1 - x)) at n = {NS[k20]} and {NS[-1]}: '
  + ', '.join(f'{BIG[FAMS[0][2]][0][k] * np.sqrt(2 * np.pi * (NS[k] - 1) * 0.21):.3f}' for k in (k20, k400)))
# ---------------------------------------------------------------- figure, 183 mm wide
# Methods:
# 1. Weights D_m of the increments of the benefit (Eq. 2) from the distributions of partners of a producer and of a
#    non-producer, in beta-binomial groups (relatedness rho) and in clonal mixtures (a fraction r of clonal groups).
# 2. A, B: weights against the threshold m for four levels of relatedness, in groups of 20 at a producer frequency of 0.3.
# 3. C, D: the same four curves at producer frequencies of 0.1, 0.5 and 0.9.
# 4. E, F: the largest of the weights (over the thresholds) at a producer frequency of 0.3, for group sizes from 2 to 400.
plt.rcParams.update({'legend.frameon': False, 'font.size': 9, 'axes.labelsize': 9, 'xtick.labelsize': 7.5, 'ytick.labelsize': 7.5, 'xtick.direction': 'out', 'ytick.direction': 'out'})
FIG_H = 7.1; fig = plt.figure(figsize=(7.2, FIG_H))
LEFT, RIGHT, GAP = 0.085, 0.985, 0.075
W = (RIGHT - LEFT - GAP) / 2; XS = [LEFT, LEFT + W + GAP]
inch = lambda v: v / FIG_H
ROW = [(inch(5.15), inch(1.40)), (inch(2.93), inch(1.05)), (inch(0.50), inch(1.25))]      # (bottom, height) of the axes in each row
def row_title(k, text): fig.text(0.012, ROW[k][0] + ROW[k][1] + inch(0.40), text, fontsize=9.5, color=INK, ha='left', va='bottom')
def header(k, i, letter):
    y = ROW[k][0] + ROW[k][1] + inch(0.07)
    fig.text(XS[i], y, letter, fontsize=10, fontweight='bold', color='black', ha='left', va='bottom'); fig.text(XS[i] + 0.032, y + 0.0008, FAMS[i][2], fontsize=9, color=INK, ha='left', va='bottom')
# A, B: weights at four levels of relatedness
row_title(0, 'Every weight rises with relatedness (groups of 20, producers at 0.3)')
n, x = 20, 0.3; m = np.arange(1, n + 1)
for i, (fam, lab, _) in enumerate(FAMS):
    ax = fig.add_axes([XS[i], ROW[0][0], W, ROW[0][1]]); header(0, i, 'AB'[i])
    for j, p in enumerate(LEVELS):
        D = weights(*fam(n, x, p)); ax.plot(m, D, color=ramp(j / 3), marker='o', ms=3.2, lw=1.6)
        if i == 0: ax.text(m[int(np.argmax(D))], D.max() + 0.03, f"{lab} = {p}", color=INK, fontsize=7.5, ha="center")
        else: ax.text(20.6, max(D[-1], 0.03), f"{lab} = {p}", color=INK, fontsize=7.5, va="center")
    ax.set_xlabel("threshold m (number of producers)"); ax.set_xlim(0.5, 20.5 if i == 0 else 23.6); ax.set_xticks([1, 5, 10, 15, 20]); ax.set_ylim(0, 1.0); ax.set_yticks([0, 0.5, 1]); ax.set_yticklabels(['0', '0.5', '1'] if i == 0 else [])
    if i == 0: ax.set_ylabel("weight $D_m$")
# C, D: the same curves at three other frequencies of producers
row_title(1, '… at every frequency of producers (groups of 20; relatedness as above)')
g = 0.022; w3 = (W - 2 * g) / 3
for i, (fam, lab, _) in enumerate(FAMS):
    header(1, i, 'CD'[i])
    for q, xq in enumerate((0.1, 0.5, 0.9)):
        ax = fig.add_axes([XS[i] + q * (w3 + g), ROW[1][0], w3, ROW[1][1]])
        for j, p in enumerate(LEVELS): ax.plot(m, weights(*fam(n, xq, p)), color=ramp(j / 3), lw=1.5)
        ax.text({0.1: 0.97, 0.5: 0.5, 0.9: 0.03}[xq], 0.97, f'producers\nat {xq}', transform=ax.transAxes, fontsize=7.5, color=MUTED2, ha={0.1: 'right', 0.5: 'center', 0.9: 'left'}[xq], va='top', linespacing=1.1)
        ax.set_xlim(0.5, 20.5); ax.set_xticks([1, 10, 20]); ax.set_ylim(0, 1.12); ax.set_yticks([0, 0.5, 1]); ax.set_yticklabels(['0', '0.5', '1'] if (i == 0 and q == 0) else [])
        if i == 0 and q == 0: ax.set_ylabel("weight $D_m$")
        if q == 1: ax.set_xlabel("threshold m (number of producers)")
# E, F: the largest weight against group size
row_title(2, '… and in large groups the weights vanish only without assortment (producers at 0.3)')
for i, (fam, lab, name) in enumerate(FAMS):
    ax = fig.add_axes([XS[i], ROW[2][0], W * 0.86, ROW[2][1]]); header(2, i, 'EF'[i])
    for j, p in enumerate(LEVELS):
        ax.plot(NS, BIG[name][p], color=ramp(j / 3), lw=1.8); ax.text(NS[-1] * 1.12, BIG[name][p][-1] + (0.012 if p == 0 else 0), f'{lab} = {p}', color=INK, fontsize=7.5, va='center', ha='left')
    ax.set_xscale('log'); ax.set_xlim(2, 400); ax.set_xticks([2, 5, 20, 100, 400]); ax.set_xticklabels(['2', '5', '20', '100', '400']); ax.minorticks_off()
    ax.set_ylim(0, 1.0); ax.set_yticks([0, 0.5, 1]); ax.set_yticklabels(['0', '0.5', '1'] if i == 0 else []); ax.set_xlabel("group size n")
    if i == 0: ax.set_ylabel("largest weight")
fig.savefig(os.path.join(OUT, 'fig1_weights.png'), dpi=300)
plt.close(fig)
R('saved fig1_weights.png')
```
