## Supplementary material for "Positive assortment can impair the evolution of public goods": s03_fig3_declining_benefits.py

```
"""Main-text Fig. 3 and the results on goods that are harmful in excess: rest points, loss and
fixation thresholds, mean fitness, Theorem 2 and Proposition 9, slopes of mean fitness
(SI Section S7.2), the explicit level of clonal assortment (SI Section S8.1), and the Warburg example."""
from _setup import *
import numpy as np
from scipy.optimize import brentq
from assortpg.core import *
from assortpg.plotstyle import plt, INK, MUTED, PROD_DARK, PROD_LIGHT, FIT_DARK, FIT_LIGHT
R = Report('s03_declining_benefits')
EX = {'optimal range (3-5 of 12)': (optimal_range(), 0.05),
      'mild decline (Ricker k=1, u*=0.4, n=20)': (ricker(20, 0.4, 1), 0.03),
      'strong decline (Ricker k=4, u*=0.3, n=20)': (ricker(20, 0.3, 4), 0.03)}
def summary(b, c, fam, par):
    rp, z, o = rest_points(b, c, fam, par)
    st = [x for x, t in rp if t == 's'] + ([1.0] if o else []); un = [x for x, t in rp if t == 'u']
    W = [round(mean_fitness(b, c, x, fam, par), 3) for x in st]
    return st, un, z, W
def lost_at(b, c, fam, lo=0.0, hi=0.999, steps=1000):
    """smallest relatedness at which no stable state with producers remains (grid)."""
    for r in np.linspace(lo, hi, steps):
        st, un, z, W = summary(b, c, fam, r)
        if not st: return r
    return None
def fixed_at(b, c, fam, steps=1000):
    for r in np.linspace(0, 0.999, steps):
        rp, z, o = rest_points(b, c, fam, r)
        if o and not rp: return r
    return None
for name, (b, c) in EX.items():
    R(f'== {name}: b(n)-b(0) = {b[-1]-b[0]:.4f}, c = {c}')
    for fam in ('clonal', 'beta'):
        for par in (0, 0.05, 0.1, 0.3, 0.5, 0.7, 0.9):
            st, un, z, W = summary(b, c, fam, par)
            R(f'  {fam:6s} {par:.2f}: stable {[round(v,4) for v in st]}  unstable {[round(v,4) for v in un]}  x=0 stable {z}  mean fitness {W}')
    for fam in ('clonal', 'beta'):
        R(f'  {fam}: producers lost from relatedness {lost_at(b, c, fam)}; fixation (no interior rest point, x=1 stable) from {fixed_at(b, c, fam)}')
    # explicit level of clonal assortment above which all coefficients share the sign of b(n)-b(0)-c
    db = np.diff(b); M = b[-1] - b[0] - c
    rhat = max([0] + [(dk - c) / ((dk - c) - M) for dk in db if (dk - c) * M < 0])
    R(f'  level of clonal assortment from the coefficients (SI S8.1): {rhat:.3f}')
    # exact level (remark after Theorem 2): rest points at r are where the gradient of random groups equals -r M / (1 - r)
    from scipy.stats import binom as _bn
    xs_ = np.linspace(0, 1, 200001); D0 = _bn.pmf(np.arange(len(db))[None, :], len(db) - 1, xs_[:, None]) @ db - c
    if M < 0: R(f'  exact level at which producers are lost in clonal mixtures: {D0.max() / (D0.max() - M):.4f}')
    elif D0.min() < 0: R(f'  exact level at which producers go to fixation in clonal mixtures: {-D0.min() / (M - D0.min()):.4f}')
# beta-binomial: where does the tipping point disappear (Section 5)?
for name in list(EX)[::2]:
    b, c = EX[name]
    for rho in np.linspace(0, 0.06, 601):
        st, un, z, W = summary(b, c, 'beta', rho)
        if not z: R(f'  {name}: tipping point gone (x=0 unstable) from rho = {rho:.4f}'); break
# Theorem 2 and Proposition 9 at interior rest points (clonal)
R('== Theorem 2 and Proposition 9 (clonal), relative errors at interior rest points')
e2 = e8 = 0
rng = np.random.default_rng(3)
cases = [EX[k] for k in EX] + [(np.r_[0, np.cumsum(rng.normal(0, 1, 15))], 0.1) for _ in range(6)]
for b, c in cases:
    n = len(b) - 1
    for r in (0, 0.1, 0.3, 0.5):
        rp, _, _ = rest_points(b, c, 'clonal', r)
        for x, t in rp:
            h = 1e-6
            dr = (gradient(b, c, *fam_clonal(n, x, r + h)) - gradient(b, c, *fam_clonal(n, x, r - h))) / (2 * h)
            pred = (b[-1] - b[0] - c) / (1 - r); e2 = max(e2, abs(dr - pred) / max(1, abs(pred)))
            dW = (mean_fitness(b, c, x + h, 'clonal', r) - mean_fitness(b, c, x - h, 'clonal', r)) / (2 * h)
            p8 = (n - 1) * (c - r * (b[-1] - b[0])); e8 = max(e8, abs(dW - p8) / max(1, abs(p8)))
R(f'  Theorem 2: {e2:.1e}   Proposition 9: {e8:.1e}')
# slopes of mean fitness at the stable mixture, mild decline (SI S7.2)
b, c = EX['mild decline (Ricker k=1, u*=0.4, n=20)']
def slope(fam, par):
    st, un, z, W = summary(b, c, fam, par); x = max(v for v in st if v < 1); h = 1e-6
    return (mean_fitness(b, c, x + h, fam, par) - mean_fitness(b, c, x - h, fam, par)) / (2 * h)
R('== slopes of mean fitness at the stable mixture, mild decline')
R('  clonal r = 0, 0.05, 0.1:', [round(slope('clonal', r), 4) for r in (0, 0.05, 0.1)])
R('  beta rho = 0.3, 0.5, 0.7:', [round(slope('beta', r), 4) for r in (0.3, 0.5, 0.7)])
R('  beta: slope changes sign at rho =', round(brentq(lambda r: slope('beta', r), 0.3, 0.6), 3))
# Warburg example (Archetti 2014), c = 0.02
bw, cw = warburg(), 0.02
R('== Warburg example: b(n)-b(0) =', round(bw[-1] - bw[0], 3))
for fam, pars in (('clonal', (0, 0.05)), ('beta', (0, 0.05, 0.3, 0.5))):
    for par in pars:
        st, un, z, W = summary(bw, cw, fam, par)
        R(f'  {fam} {par}: stable {[round(v,4) for v in st]} unstable {[round(v,4) for v in un]} mean fitness {W}')
R('  clonal: glycolytic cells lost from r =', lost_at(bw, cw, 'clonal', 0, 0.2, 401))
R('  beta: glycolytic cells lost from rho =', lost_at(bw, cw, 'beta', 0.5, 0.8, 301))
Wb = [(rho, max(summary(bw, cw, 'beta', rho)[3])) for rho in np.linspace(0, 0.05, 51)]
best = max(Wb, key=lambda t: t[1])
R(f'  beta: mean fitness {Wb[0][1]} at rho=0, maximum {best[1]} at rho={best[0]:.3f}')
st, un, z, W = summary(bw, 0.05, 'beta', 0.05)
R('  c = 0.05, beta rho = 0.05: x = 0 stable?', z, ' stable', [round(v, 4) for v in st])
# ---------------------------------------------------------------- figure
rhos = np.round(np.arange(0, 0.951, 0.025), 3)
fig, axs = plt.subplots(3, 3, figsize=(7.4, 7.0))
for col, (name, (b, c)) in enumerate(EX.items()):
    nn = len(b) - 1; j = np.arange(nn + 1)
    a = axs[0, col]; a.plot(j, b, color=INK, marker='o', ms=3, lw=1.4); a.axhline(b[0] + c, color=MUTED, lw=0.8, ls=':')
    a.set_title(["A  optimal range", "B  mild decline", "C  strong decline"][col], loc='left', fontsize=9.5)
    a.set_xlabel("producers in group j")
    if col == 0: a.set_ylabel("benefit b(j)")
    a.text(nn * (0.65 if nn == 12 else 0.3), b[0] + c + 0.02, "b(0) + c", color=MUTED, fontsize=7, ha="left", va="bottom")
    for fam, colr, colw in (('beta', PROD_DARK, FIT_DARK), ('clonal', PROD_LIGHT, FIT_LIGHT)):
        S = []; U = []; Wl = []
        for r in rhos:
            rp, z, o = rest_points(b, c, fam, r, G=800)
            st = [x for x, t in rp if t == 's'] + ([1.0] if o else []); un = [x for x, t in rp if t == 'u']
            S.append(st); U.append(un)
            Wl.append(max([mean_fitness(b, c, x, fam, r) for x in st]) if st else (b[0] if z else np.nan))
        ax = axs[1, col]
        for r, st in zip(rhos, S): ax.plot([r] * len(st), st, 'o', color=colr, ms=2.6)
        for r, un in zip(rhos, U): ax.plot([r] * len(un), un, 'o', mfc='white', mec=colr, ms=2.6, mew=0.9)
        axs[2, col].plot(rhos, Wl, color=colw, ls='-' if fam == 'beta' else '--')
    axs[1, col].set_ylim(-0.03, 1.03); axs[1, col].set_xlabel("relatedness"); axs[2, col].set_xlabel("relatedness")
    if col == 0: axs[1, col].set_ylabel("rest points (filled: stable)"); axs[2, col].set_ylabel("mean fitness at\nthe stable mixture")
axs[2, 0].text(0.45, 0.9, "beta-binomial", color=FIT_DARK, fontsize=8); axs[2, 0].text(0.45, 0.8, "clonal mixture", color=FIT_LIGHT, fontsize=8)
axs[1, 0].text(0.45, 0.9, "beta-binomial", color=PROD_DARK, fontsize=8); axs[1, 0].text(0.45, 0.8, "clonal mixture", color=PROD_LIGHT, fontsize=8)
for a in axs[2]: a.set_ylim(0, 1)
fig.tight_layout(); fig.savefig(os.path.join(OUT, 'fig3_declining_benefits.png'), dpi=300)
R('saved fig3_declining_benefits.png')
```
