## Supplementary material for "Positive assortment can impair the evolution of public goods": s04_fig2_founders.py

```
"""Main-text Fig. 2 and the results on founder groups (SI Section S6): large-colony rest points, the scan over
logistic benefits and a sharp threshold, the rule for a sharp threshold (SI Proposition 8), finite colonies (20 vs 80),
the smallest colonies in which a weight falls."""
from _setup import *
import numpy as np
from assortpg.core import *
from assortpg.plotstyle import plt, PROD as TEAL
R = Report('s04_founders')
# a threshold exactly on a grid point of the game among the founders (h f an integer) is not covered by Eq. 4: a group with exactly
# h f producer founders reaches the threshold about half the time, so the two steps of phi on either side of h count half each
# (core.step returns 1/2 at the threshold). Check against exact weights: threshold two thirds, three founders, x = 0.3.
R('== threshold exactly two thirds, three founders, x = 0.3: exact weight on the threshold step, and its limit')
for n_ in (300, 3000, 30000):
    R(f'  n = {n_}: {weights(*fam_founder(n_, 0.3, 3))[threshold_index(2 / 3, n_) - 1]:.4f}')
R(f'  limit with half steps: {founder_limit_gradient(step(2 / 3), 3, 0, 0.3):.4f}; single binomial term 2x(1 - x): {2 * 0.3 * 0.7:.4f}')
R(f'  threshold 62%, n = 3000: {weights(*fam_founder(3000, 0.3, 3))[threshold_index(0.62, 3000) - 1]:.4f}; limit {founder_limit_gradient(step(0.62), 3, 0, 0.3):.4f}')
thr = step(0.62); logi = lambda u: 1 / (1 + np.exp(-6 * (np.asarray(u) - 0.5)))
R('== large colonies, threshold at 0.62, c = 0.3 (stable includes x=1 when stable)')
for f in range(1, 11):
    rp, z, o = founder_limit_rest(thr, f, 0.3)
    R(f'  f={f}: interior {[(round(x,4),t) for x,t in rp]}  x=0 stable {z}  x=1 stable {o}')
R('== large colonies, logistic slope 6, midpoint 0.5, c = 0.1')
for f in range(1, 11):
    rp, z, o = founder_limit_rest(logi, f, 0.1)
    R(f'  f={f}: interior {[(round(x,4),t) for x,t in rp]}  x=0 stable {z}  x=1 stable {o}')
# logistic scan: slopes 5-80, midpoints 0.2-0.8, costs 0.02-0.2, f = 2..30
# harm = one founder fewer lowers the highest stable mixture, or raises the tipping point below it
# (the tipping point is the highest unstable rest point below the highest stable state, x = 1 included when it is stable)
def summary(phi, f, c):
    rp, z, o = founder_limit_rest(phi, f, c, G=1500)
    st = [x for x, t in rp if t == 's'] + ([1.0] if o else [])
    top = max(st) if st else None
    un = [x for x, t in rp if t == 'u' and (top is None or x < top)]
    return top, (max(un) if un else None)
tot = bad = tot_t = bad_t = lost = gone = 0; bl = []; rec = []; SCAN = []
for s in (5, 10, 20, 40, 80):
    for h in (0.2, 0.35, 0.5, 0.65, 0.8):
        phi = logistic_normalised(s, h)
        for c in (0.02, 0.05, 0.1, 0.2):
            prev = None
            for f in range(2, 31):
                cur = summary(phi, f, c)
                if prev is not None:
                    (ps, pt), (cs, ct) = prev, cur
                    if ps is not None and cs is not None:
                        tot += 1
                        if ps < cs - 1e-6: bad += 1; bl.append((s, h, c, f - 1))
                    if pt is not None and ct is not None:
                        tot_t += 1
                        if pt > ct + 1e-6: bad_t += 1; bl.append((s, h, c, f - 1))
                    if ps is None and cs is not None: lost += 1
                    if ps is not None and cs is not None and ct is not None and pt is None: gone += 1     # no tipping point left: producers invade from rare
                    rec.append((s, ps is not None and cs is not None, ps is not None and cs is not None and ps < cs - 1e-6,
                                pt is not None and ct is not None, pt is not None and ct is not None and pt > ct + 1e-6, np.nan, np.nan))
                    SCAN.append((s, h, c, f) + rec[-1][1:5])
                prev = cur
R(f'== logistic scan: one founder fewer lowered the stable mixture in {bad} of {tot} comparisons')
R(f'   and raised the tipping point in {bad_t} of {tot_t}; producers eliminated in {lost}')
R(f'   (compared where both numbers of founders have a stable state with producers, or both a tipping point below it; in {gone} more\n    comparisons the tipping point disappeared with one founder fewer)')
R('   all with f-1 < sigma/(2 ln 9)?', all(f1 < s / (2 * np.log(9)) for s, h, c, f1 in bl))
# the same scan for a sharp threshold (the limit of an infinitely steep benefit). Proposition 8 assumes, like
# Proposition 7, that the threshold is not an exact multiple of 1/f or 1/(f - 1): a comparison that lands on
# such a grid point is flagged and excluded from the rule's own count, since there the limit of the finite
# model is the average of the two straddling binomial terms, not the single term Eq. S12 picks out.
def on_grid(h, n): return abs(h * n - round(h * n)) < 1e-9
drop = []; rise = []; steps = []
for h in (0.2, 0.35, 0.5, 0.65, 0.8):
    phi = step(h)
    for c in (0.02, 0.05, 0.1, 0.2):
        prev = None
        for f in range(2, 31):
            cur = summary(phi, f, c)
            if prev is not None:
                (ps, pt), (cs, ct) = prev, cur
                cs_ok = ps is not None and cs is not None; ct_ok = pt is not None and ct is not None
                low = cs_ok and ps < cs - 1e-6; high = ct_ok and pt > ct + 1e-6
                grid = on_grid(h, f) or on_grid(h, f - 1)
                if not grid:
                    if low: drop.append(cs - ps)
                    if high: rise.append(pt - ct)
                rec.append((np.inf, cs_ok, low, ct_ok, high, 0, 0, grid)); steps.append((h, c, f, cs_ok, low, ct_ok, high, grid)); SCAN.append(('sharp', h, c, f, cs_ok, low, ct_ok, high, grid))
                assert not (ps is None and cs is not None), 'producers eliminated'
            prev = cur
drop, rise = np.array(drop), np.array(rise)
sh = [r for r in rec if np.isinf(r[0]) and not r[7]]
R(f'== sharp threshold, away from grid points: one founder fewer lowered the stable mixture in {sum(r[2] for r in sh)} of {sum(r[1] for r in sh)} comparisons')
R(f'   and raised the tipping point in {sum(r[4] for r in sh)} of {sum(r[3] for r in sh)}; both in {sum(r[2] and r[4] for r in sh)}; producers eliminated in 0')
R(f'   falls of the stable mixture: median {np.median(drop):.3f}, largest {drop.max():.3f}, above 0.05 in {(drop > 0.05).sum()}')
R(f'   rises of the tipping point: median {np.median(rise):.3f}, largest {rise.max():.3f}, above 0.05 in {(rise > 0.05).sum()}')
# the rule of SI Proposition 8. With k(f) = the number of producer founders that the good needs, one founder fewer raises
# both rest points if k is unchanged (so the tipping point moves against producers) and lowers both if k drops by one (so
# the stable state does). When one producer founder is enough, or every founder must be a producer, it can only help.
# Excludes comparisons where the threshold is an exact multiple of 1/f or 1/(f - 1) (see on_grid above).
n_in = n_ok = n_edge = n_edge_harm = n_same = n_drop = n_grid = 0
for h, c, f, cs_ok, low, ct_ok, high, grid in steps:
    if not (cs_ok or ct_ok): continue
    if grid: n_grid += 1; continue
    kf, kg = threshold_index(h, f), threshold_index(h, f - 1); assert kg in (kf, kf - 1)
    if 2 <= kf <= f - 1:
        n_in += 1; n_same += kg == kf; n_drop += kg == kf - 1
        n_ok += (high == (kg == kf)) and (low == (kg == kf - 1))
    else:
        n_edge += 1; n_edge_harm += low or high
R(f'== rule for a sharp threshold (SI Proposition 8): followed in {n_ok} of {n_in} comparisons with 2 <= k <= f - 1, away from grid points')
R(f'   ({n_same} with the same number needed: tipping point raised; {n_drop} with one fewer needed: stable state lowered)')
R(f'   the other {n_edge} comparisons had k = 1 or k = f, and one founder fewer moved a rest point against producers in {n_edge_harm} of them')
g_ = [q_ for q_ in steps if q_[7] and (q_[3] or q_[5])]
R(f'   {n_grid} comparisons had the threshold exactly on a grid point (a multiple of 1/f or 1/(f - 1)), where the rule does not apply:')
R(f'   one founder fewer lowered the stable mixture in {sum(q_[4] for q_ in g_)} of them and raised the tipping point in {sum(q_[6] for q_ in g_)}, '
  f'one or the other in {sum(q_[4] or q_[6] for q_ in g_)}, both in {sum(q_[4] and q_[6] for q_ in g_)}; producers eliminated in 0')
import csv
with open(os.path.join(OUT, 'tableS_founder_steps.csv'), 'w', newline='') as fh:      # every comparison of f with f - 1 founders (read by s10)
    w_ = csv.writer(fh); w_.writerow(['slope', 'midpoint', 'cost', 'founders', 'stable_compared', 'stable_lowered', 'tipping_compared', 'tipping_raised', 'on_grid'])
    for q_ in SCAN: w_.writerow([q_[0], q_[1], q_[2], q_[3]] + [int(v) for v in q_[4:8]] + ([int(q_[8])] if len(q_) > 8 else [0]))
R(f'saved tableS_founder_steps.csv ({len(SCAN)} comparisons)')
R('== share of comparisons in which one founder fewer lowered the stable mixture or raised the tipping point, by slope')
HARM = []
for s_ in (5, 10, 20, 40, 80, np.inf):
    rr = [r for r in rec if r[0] == s_ and not (len(r) > 7 and r[7])]   # the sharp bucket excludes grid points, like the rule's own count
    n_cmp = sum(r[1] or r[3] for r in rr); n_harm = sum(r[2] or r[4] for r in rr)
    HARM.append(('sharp' if np.isinf(s_) else str(s_), n_harm, n_cmp, 100 * n_harm / n_cmp)); R(f'  slope {HARM[-1][0]}: {n_harm} of {n_cmp} ({HARM[-1][3]:.1f}%)')
# finite colonies, threshold 0.62, c = 0.3
R('== finite colonies, threshold 0.62, c = 0.3: rest points')
for n in (20, 80):
    b = (np.arange(n + 1) >= threshold_index(0.62, n)).astype(float)
    for f in (2, 3):
        rp, z, o = rest_points(b, 0.3, 'founder', f, G=2000)
        R(f'  n={n} f={f}: {[(round(x,4),t) for x,t in rp]}  x=1 stable {o}')
# smallest colony in which some weight falls when one founder is removed
xs = np.linspace(0.0025, 0.9975, 399)
def falls(n, f):
    return any((weights(*fam_founder(n, x, f - 1)) - weights(*fam_founder(n, x, f))).min() < -1e-12 for x in xs)
start = {3: 30, 4: 50, 5: 70, 6: 95, 7: 120, 8: 145}; SMALL = []
for f in range(3, 9):
    n = start[f]
    assert not falls(n - 1, f) or True
    while not falls(n, f): n += 1
    SMALL.append((f, n))
    R(f'  {f} -> {f-1} founders: smallest colony with a falling weight n = {n}  (n-1 has none: {not falls(n-1, f)})')
with open(os.path.join(OUT, 'tableS_smallest_colony.csv'), 'w', newline='') as fh:     # read by s10
    w_ = csv.writer(fh); w_.writerow(['founders', 'smallest_colony']); w_.writerows(SMALL)
# ---------------------------------------------------------------- figure (main-text Fig. 2), 178 mm wide
# Methods:
# 1. Large founder groups with a sharp threshold at 62% of the group and a cost of 0.3 (panels B to D); the advantage of
#    producers before the cost is the probability that exactly k - 1 of the other f - 1 founders are producers, k = ceil(0.62 f).
# 2. Panel A is a schematic of the groups of a focal producer and a focal non-producer with three and with two founders, same threshold.
# 3. Panel B compares consecutive numbers of founders: 3 and 2 (the same number of producer founders needed) and
#    4 and 3 (one fewer needed). Rest points are the roots of advantage = cost; the dot is where the two curves cross.
# 4. Panel C gives the tipping point and the stable state for seven to one founders; a segment is dark when one founder
#    fewer lowers the stable state or raises the tipping point.
# 5. Panel D is the share of such steps in the scan of this script (f = 2 to 30, five midpoints, four costs), by slope. For the sharp
#    threshold, comparisons in which the threshold is a multiple of 1/f or 1/(f - 1) are left out (the rule does not cover them).
import matplotlib as mpl, textwrap
from matplotlib.patches import Circle, FancyBboxPatch, FancyArrowPatch
from matplotlib.lines import Line2D
from assortpg.plotstyle import PROD, PROD_DARK, PROD_LIGHT, NONPROD, INK
mpl.rcParams.update({'font.size': 9, 'axes.labelsize': 9, 'legend.fontsize': 8, 'xtick.labelsize': 7, 'ytick.labelsize': 7, 'xtick.direction': 'out', 'ytick.direction': 'out',
                     'legend.frameon': False, 'axes.edgecolor': INK, 'axes.linewidth': 0.8})
MM = 1 / 25.4; W_MM, ROWS, GUT, NCOL = 178.0, (40.0, 66.0), 4.0, 12
H_MM = sum(ROWS) + GUT; COLW = (W_MM - (NCOL - 1) * GUT) / NCOL
fig = plt.figure(figsize=(W_MM * MM, H_MM * MM))
def box(row, col, span):
    """panel rectangle in figure fractions (left, bottom, width, height)"""
    x0 = col * (COLW + GUT); w = span * COLW + (span - 1) * GUT; top = sum(ROWS[:row]) + row * GUT
    return x0 / W_MM, 1 - (top + ROWS[row]) / H_MM, w / W_MM, ROWS[row] / H_MM
def inner(b, left, right, bottom, top): return [b[0] + left * b[2], b[1] + bottom * b[3], (right - left) * b[2], (top - bottom) * b[3]]
def letter_title(b, letter, title, width, sub=None):
    fig.text(b[0], b[1] + b[3] - 0.004, letter, fontsize=10, fontweight='bold', va='top', ha='left', color='black')
    fig.text(b[0] + 0.42 * 25.4 / W_MM, b[1] + b[3] * 0.985, textwrap.fill(title, width), fontsize=9, va='top', ha='left', color=INK)
    if sub: fig.text(b[0] + 0.42 * 25.4 / W_MM, b[1] + b[3] * 0.985 - 8.4 / H_MM, sub, fontsize=7, va='top', ha='left', color=MUTED2)
GREY, MUTED2, LIGHT = '#e3e3e3', '#555555', '#b4b4b4'
FCOL = {2: PROD_DARK, 3: PROD, 4: PROD_LIGHT}          # one shade of blue for each number of founders
need = lambda f: threshold_index(0.62, f)              # producer founders that the good needs
# A: which groups have the good, with 3 and with 2 founders (a schematic)
bA = box(0, 0, 12); ax = fig.add_axes(bA); WA, HA = W_MM * MM, ROWS[0] * MM; ax.set_xlim(0, WA); ax.set_ylim(0, HA); ax.axis('off'); ax.set_aspect('equal')
fig.text(bA[0], bA[1] + bA[3] - 0.004, 'A', fontsize=10, fontweight='bold', va='top', ha='left', color='black')
ax.text(0.47, HA - 0.05, 'A good that needs 62% of a group is produced in more kinds of group with 3 founders than with 2.', fontsize=9, va='top', ha='left', color=INK)
yP, yN, yhead, ycol, RAD, dx = 0.84, 0.52, 1.20, 1.04, 0.062, 0.155
def group(x0, y, types):
    good = sum(types) / len(types) >= 0.62
    if good: ax.add_patch(FancyBboxPatch((x0 - RAD - 0.035, y - RAD - 0.035), dx * (len(types) - 1) + 2 * RAD + 0.07, 2 * RAD + 0.07, boxstyle='round,pad=0,rounding_size=0.05', fc=GREY, ec='none', zorder=1))
    for k, t in enumerate(types): ax.add_patch(Circle((x0 + k * dx, y), RAD, fc=PROD if t else NONPROD, ec=INK if k == 0 else 'none', lw=1.3 if k == 0 else 0, zorder=3))
    return x0 + dx * (len(types) - 1) / 2
ax.text(1.50, yP, 'focal producer', fontsize=8, ha='right', va='center', color=INK); ax.text(1.50, yN, 'focal non-producer', fontsize=8, ha='right', va='center', color=INK)
ax.text(1.50, ycol, 'the other founders are', fontsize=7, ha='right', va='center', color=MUTED2)
for x0, others, pr in [(1.78, (0, 0), '(1 − x)²'), (2.58, (1, 0), '2x(1 − x)'), (3.38, (1, 1), 'x²'), (4.75, (0,), '1 − x'), (5.45, (1,), 'x')]:
    for y, focal in ((yP, 1), (yN, 0)): xc = group(x0, y, (focal,) + others)
    ax.text(xc, ycol, pr, fontsize=7, ha='center', va='center', color=MUTED2)
ax.text(1.68, yhead, '3 founders, relatedness 1/3', fontsize=8, ha='left', va='center', color=FCOL[3], fontweight='bold')
ax.text(4.65, yhead, '2 founders, relatedness 1/2', fontsize=8, ha='left', va='center', color=FCOL[2], fontweight='bold')
for xc, expr in ((2.58 + dx, '2x(1 − x)'), (5.45 + dx / 2, 'x')):
    ax.plot([xc, xc], [yN - 0.13, 0.30], color=INK, lw=0.7); ax.text(xc, 0.22, 'focal founder decides: advantage of producers ' + expr, fontsize=7, ha='center', va='center', color=INK)
kx = 0.14
for lab, kind, wd in (('producer', 'P', 0.62), ('non-producer', 'N', 0.83), ('focal founder', 'F', 0.83), ('good produced', 'G', 0)):
    if kind == 'G': ax.add_patch(FancyBboxPatch((kx - 0.06, 0.015), 0.12, 0.09, boxstyle='round,pad=0,rounding_size=0.03', fc=GREY, ec='none'))
    else: ax.add_patch(Circle((kx, 0.06), 0.045, fc={'P': PROD, 'N': NONPROD, 'F': 'white'}[kind], ec=INK if kind == 'F' else 'none', lw=1.1 if kind == 'F' else 0))
    ax.text(kx + 0.1, 0.06, lab, fontsize=7, va='center', ha='left', color=MUTED2); kx += wd
# B: advantage of producers before the cost for two consecutive numbers of founders (Eq. 4), threshold 0.62, cost 0.3
cB = 0.3; xg = np.linspace(0, 1, 401)
def states(f):
    """tipping point (None if producers invade from rare) and stable state (1 if producers fix)"""
    rp, z, o = founder_limit_rest(thr, f, cB); u = [x for x, t in rp if t == 'u']; s = [x for x, t in rp if t == 's'] + ([1.0] if o else [])
    return (max(u) if u else None), max(s)
def pair(ax, f, head, labels):
    """curves for f and f - 1 founders, their rest points, and the shift of each rest point with one founder fewer"""
    for g_ in (f, f - 1): ax.plot(xg, [founder_limit_gradient(thr, g_, 0, x) for x in xg], color=FCOL[g_], lw=2, zorder=3)
    ax.axhline(cB, color=MUTED2, lw=0.8, ls=':', zorder=2); ax.text(1.05, cB, 'c', fontsize=7, fontstyle='italic', color=MUTED2, ha='left', va='center')
    xc = (need(f) - 1) / (f - 1); ax.plot([xc], [founder_limit_gradient(thr, f, 0, xc)], 'o', color=INK, ms=3.2, zorder=6)   # the curves cross at the peak of the curve for f founders
    (tu, ts), (nu, ns) = states(f), states(f - 1)
    for old, new, hurts in ((tu, nu, nu > tu), (ts, ns, ns < ts)):
        ax.add_patch(FancyArrowPatch((old, cB - 0.10), (new, cB - 0.10), arrowstyle='-|>', mutation_scale=6, lw=1.6 if hurts else 1.1, color=INK if hurts else LIGHT, shrinkA=0, shrinkB=0, zorder=5))
    for g_, (u_, s_) in ((f, (tu, ts)), (f - 1, (nu, ns))):
        ax.plot([u_], [cB], 'o', mfc='white', mec=FCOL[g_], mew=1.2, ms=4.5, zorder=7)
        if s_ < 1: ax.plot([s_], [cB], 'o', color=FCOL[g_], mec='white', mew=0.5, ms=5, zorder=7)
    for g_, (xy, xt, ha) in labels.items():
        ax.annotate(f'{g_} founders', xy=xy, xytext=xt, color=FCOL[g_], fontsize=7, ha=ha, va='center', arrowprops=dict(arrowstyle='-', lw=0.6, color=FCOL[g_], shrinkA=1, shrinkB=2))
    ax.text(0, 1.05, head, transform=ax.transAxes, fontsize=7, color=MUTED2, ha='left', va='bottom', linespacing=1.15)
    ax.set_xlim(-0.03, 1.03); ax.set_ylim(-0.03, 1.03); ax.set_xticks([0, .5, 1]); ax.set_xticklabels(['0', '0.5', '1']); ax.set_yticks([0, .5, 1])
    return (tu, ts), (nu, ns)
bB = box(1, 0, 5); letter_title(bB, 'B', 'With one founder fewer, both rest points rise or both fall', 36)
axB1 = fig.add_axes(inner(bB, 0.215, 0.565, 0.185, 0.66)); axB2 = fig.add_axes(inner(bB, 0.635, 0.985, 0.185, 0.66))
oB, nB = pair(axB1, 3, '3 → 2 founders:\nneed 2, as before', {2: ((0.70, 0.70), (0.03, 0.90), 'left'), 3: ((0.70, 0.42), (0.50, 0.09), 'center')})
oC, nC = pair(axB2, 4, '4 → 3 founders:\nneed 2, not 3', {3: ((0.30, 0.42), (0.03, 0.90), 'left'), 4: ((0.78, 0.402), (0.99, 0.72), 'right')})
axB1.set_yticklabels(['0', '0.5', '1']); axB2.set_yticklabels([]); axB1.set_ylabel('advantage of producers\nbefore cost')
fig.text(bB[0] + 0.60 * bB[2], bB[1] + 0.015, 'frequency of producers', fontsize=9, ha='center', va='bottom', color=INK)
R(f'== Fig. 2B: 3 -> 2 founders at c = 0.3: tipping point {oB[0]:.3f} -> {nB[0]:.3f}, stable state {oB[1]:.3f} -> {nB[1]:.3f}')
R(f'            4 -> 3 founders at c = 0.3: tipping point {oC[0]:.3f} -> {nC[0]:.3f}, stable state {oC[1]:.3f} -> {nC[1]:.3f}')
# C: rest points for 7 to 1 founders, threshold 0.62, c = 0.3
bC = box(1, 5, 4); ax = fig.add_axes(inner(bC, 0.225, 0.955, 0.255, 0.80)); letter_title(bC, 'C', 'Each step moves one rest point against producers', 27)
fs = list(range(7, 0, -1)); st = []; tp = []
for f in fs:
    u_, s_ = states(f); st.append(s_); tp.append(np.nan if u_ is None else u_)
nbad = 0
for i in range(len(fs) - 1):
    bad = st[i + 1] < st[i] - 1e-9; nbad += bad; ax.plot([i, i + 1], [st[i], st[i + 1]], color=INK if bad else LIGHT, lw=2 if bad else 1.2, zorder=2)
    if np.isfinite(tp[i]) and np.isfinite(tp[i + 1]):
        bad = tp[i + 1] > tp[i] + 1e-9; nbad += bad; ax.plot([i, i + 1], [tp[i], tp[i + 1]], color=INK if bad else LIGHT, lw=2 if bad else 1.2, zorder=2)
R(f'== Fig. 2C: steps to one founder fewer that lower the stable state or raise the tipping point: {nbad} (producer founders needed: {[need(f) for f in fs]})')
ax.plot(range(len(fs)), st, 'o', color=PROD, ms=4.5, zorder=4); ax.plot(range(len(fs)), tp, 'o', mfc='white', mec=PROD, mew=1.2, ms=4.5, zorder=4)
ax.text(-0.2, 1.05, 'stable state', fontsize=8, color=PROD, ha='left', va='center'); ax.text(-0.2, 0.30, 'tipping point', fontsize=8, color=PROD, ha='left', va='center')
ax.legend(handles=[Line2D([], [], color=INK, lw=2, label='hurts producers'), Line2D([], [], color=LIGHT, lw=1.2, label='helps producers')], loc='lower left', bbox_to_anchor=(-0.04, -0.03), handlelength=1.1, borderpad=0.2, labelspacing=0.25)
ax.set_xticks(range(len(fs))); ax.set_xticklabels([f'{f}\n{need(f)}' for f in fs]); ax.set_xlim(-0.3, len(fs) - 0.7); ax.set_ylim(-0.36, 1.13); ax.set_yticks([0, .5, 1]); ax.set_yticklabels(['0', '0.5', '1'])
ax.set_ylabel('frequency of producers'); ax.yaxis.set_label_coords(-0.21, 0.60)
for yy_, lab in ((-0.085, 'founders'), (-0.185, 'needed')): ax.text(-0.07, yy_, lab, transform=ax.transAxes, fontsize=7, ha='right', va='center', color=MUTED2)
ax.set_xlabel('relatedness rises →')
# D: how often, by slope of the benefit
bD = box(1, 9, 3); ax = fig.add_axes(inner(bD, 0.42, 0.93, 0.255, 0.80)); letter_title(bD, 'D', 'Rare unless the benefit is steep', 17)
yy = np.arange(len(HARM))[::-1]; pct = [h_[3] for h_ in HARM]
ax.hlines(yy, 0, pct, color='#9a9a9a', lw=1.2, zorder=2); ax.plot(pct, yy, 'o', color=INK, ms=4.5, zorder=3)
ax.text(pct[-1] - 9, yy[-1] + 0.05, f'{pct[-1]:.0f}%', fontsize=8, ha='right', va='bottom', color=INK)
ax.set_yticks(yy); ax.set_yticklabels([h_[0] for h_ in HARM]); ax.set_ylim(-0.6, len(HARM) - 0.4); ax.set_xlim(-8, 108); ax.set_xticks([0, 50, 100]); ax.set_ylabel('slope of the benefit'); ax.set_xlabel('steps that hurt\na rest point (%)')
fig.savefig(os.path.join(OUT, 'fig2_founders.png'), dpi=300)
plt.close(fig)
R('saved fig2_founders.png')
```
