## Supplementary material for "Positive assortment can impair the evolution of public goods": s05_volunteers_dilemma.py

```
"""Volunteer's dilemma and threshold goods (SI Sections S4 and S7.1, Table S2, Fig. S6)."""
from _setup import *
import numpy as np
from assortpg.core import *
from assortpg.vd import vd_mixed, vd_pure_beta, vd_pure_clonal
from assortpg.plotstyle import plt, PROD_DARK, PROD_LIGHT, PROD, GREY
R = Report('s05_volunteers_dilemma')
n, cL = 10, 0.2
R("== Table S2: volunteer's dilemma, n = 10, c/L = 0.2 (equilibrium; provision)")
for r in (0, 0.05, 0.1, 0.2, 0.3, 0.5, 0.8):
    m = vd_mixed(n, cL, r); pb = vd_pure_beta(n, cL, r); pc = vd_pure_clonal(n, cL, r)
    R(f'  r={r:4.2f}  mixed {m[0]:.3f}; {m[1]:.3f}   beta {pb[0]:.3f}; {pb[1]:.3f}   clonal {pc[0]:.3f}; {pc[1]:.3f}')
lo, hi = 0.0, 0.99
for _ in range(40):
    mid = (lo + hi) / 2
    if vd_pure_beta(n, cL, mid)[0] >= 1: hi = mid
    else: lo = mid
R('  VD fixation in beta-binomial groups from rho =', round(hi, 4))
R('== threshold goods, n = 20, c = 0.1, beta-binomial: stable x*, provision P(J >= k), identity P(K_D >= k) + x c')
def stable_and_provision(k, rho):
    b = (np.arange(21) >= k).astype(float); rp, z, o = rest_points(b, 0.1, 'beta', rho)
    st = [x for x, t in rp if t == 's']
    if o and not st: return 1.0, 1.0, 1.0
    x = max(st); J = group_dist(20, x, 'beta', rho)
    pC, pD = fam_beta(20, x, rho); return x, J[k:].sum(), pD[k:].sum() + x * 0.1
for k in (1, 4, 8):
    for rho in (0, 0.1, 0.2, 0.3, 0.5):
        R(f'  k={k} rho={rho}:', [round(v, 3) for v in stable_and_provision(k, rho)])
    lo, hi = 0.0, 0.99                     # bisection: fixation once relatedness exceeds a threshold
    for _ in range(30):
        mid = (lo + hi) / 2
        if stable_and_provision(k, mid)[0] >= 1: hi = mid
        else: lo = mid
    fx = hi
    R(f'  k={k}: volunteering goes to fixation from rho = {fx:.3f}')
# Fig. S6
rhos = np.round(np.arange(0, 0.951, 0.025), 3)
fig, ax = plt.subplots(1, 3, figsize=(7.4, 2.7))
for k, col in ((1, PROD_LIGHT), (4, PROD), (8, PROD_DARK)):
    P = [stable_and_provision(k, r)[1] for r in rhos]
    ax[0].plot(rhos, P, color=col)
    ax[0].text(*{1: (0.50, 0.945), 4: (0.37, 0.972), 8: (0.0, 0.99)}[k], f"k = {k}", color=col, fontsize=8)
ax[0].set_title("A  threshold goods", loc='left', fontsize=9.5); ax[0].set_xlabel("relatedness ρ")
ax[0].set_ylabel("probability the good is produced")
rr = np.round(np.arange(0, 0.951, 0.01), 3)
for f, col, lab in ((vd_mixed, GREY, "mixed"), (vd_pure_beta, PROD_DARK, "beta"), (vd_pure_clonal, PROD_LIGHT, "clonal")):
    ax[1].plot(rr, [f(10, 0.2, r)[1] for r in rr], color=col, ls='--' if lab == 'mixed' else '-')
ax[1].text(0.03, 0.935, "mixed strategies", color=GREY, fontsize=7.5); ax[1].text(0.28, 0.85, "beta-binomial", color=PROD_DARK, fontsize=7.5)
ax[1].text(0.22, 1.006, "clonal mixture", color=PROD_LIGHT, fontsize=7.5)
ax[1].set_title("B  volunteer’s dilemma", loc='left', fontsize=9.5); ax[1].set_xlabel("relatedness r")
b = optimal_range()
for fam, col in (('beta', PROD_DARK), ('clonal', PROD_LIGHT)):
    P = []
    for r in rhos:
        rp, z, o = rest_points(b, 0.05, fam, r, G=800); st = [x for x, t in rp if t == 's']
        P.append(group_dist(12, max(st), fam, r)[3:6].sum() if st else 0.0)
    ax[2].plot(rhos, P, color=col)
    R(f'  optimal range, {fam}: provision at relatedness 0 and 0.5:', round(P[0], 3), round(P[20], 3))
ax[2].text(0.05, 0.30, "beta-binomial", color=PROD_DARK, fontsize=7.5); ax[2].text(0.45, 0.42, "clonal mixture", color=PROD_LIGHT, fontsize=7.5)
ax[2].set_title("C  optimal range (3–5 of 12)", loc='left', fontsize=9.5); ax[2].set_xlabel("relatedness")
ax[0].set_ylim(0.84, 1.02); ax[1].set_ylim(0.82, 1.02); ax[2].set_ylim(0, 0.7)
fig.tight_layout(); fig.savefig(os.path.join(OUT, 'figS6_provision.png'), dpi=300)
R('saved figS6_provision.png')
```
