## Supplementary material for "Positive assortment can impair the evolution of public goods": s06_patrilines_fission.py

```
"""Colonies of a queen with several mates, and group fission (SI Sections S6.1 and S6.2)."""
from _setup import *
import numpy as np
from scipy.stats import binom
from assortpg.core import partners_from_J, weights, relatedness_from_J, step, threshold_index
from assortpg.structures import *
R = Report('s06_patrilines_fission')
qs = np.linspace(1e-3, 1 - 1e-3, 1999)
_cache = {}
def table(f, mode):
    """p (support) and weights for every q on the grid, cached: rows = q, columns = (Q, M)."""
    if (f, mode) not in _cache:
        rows = [patriline_mixture(f, q, mode) for q in qs]
        P = rows[0][0]; W = np.array([w for _, w in rows]); X = W @ P
        _cache[(f, mode)] = (P, W, X)
    return _cache[(f, mode)]
def outcome(f, mode, phi, c):
    P, W, X = table(f, mode)
    G = (W * (P[None, :] - X[:, None]) * phi(P)[None, :]).sum(1) / (X * (1 - X)) - c
    tip = []; stab = []
    for i in np.where(np.sign(G[:-1]) * np.sign(G[1:]) < 0)[0]:
        xr = X[i] - G[i] * (X[i + 1] - X[i]) / (G[i + 1] - G[i]); (stab if G[i] > 0 else tip).append(xr)
    if not tip and not stab: return ('fix', 0.0, 1.0) if G[0] > 0 else ('lost', None, None)
    lo = tip[0] if tip else (0.0 if G[0] > 0 else None); hi = stab[-1] if stab else (1.0 if G[-1] > 0 else None)
    return ('int', lo, hi)
def classify(A, B):           # A: one mate fewer than B
    if A[0] == 'lost' and B[0] != 'lost': return 'hurts'
    if A[0] == 'lost' or B[0] == 'lost': return 'same' if A[0] == B[0] else 'helps'
    hurt = A[1] > B[1] + 0.01 or A[2] < B[2] - 0.01; helps = A[1] < B[1] - 0.01 or A[2] > B[2] + 0.01
    return 'mixed' if hurt and helps else 'hurts' if hurt else 'helps' if helps else 'same'
R('== pairwise relatedness of phenotypes, additive expression (1/8 + 1/(4f)):')
for f in (1, 2, 3, 4):
    p, w = patriline_mixture(f, 0.4, 'add'); x = (p * w).sum()
    R(f'  f={f}: {((p - x) ** 2 * w).sum() / (x * (1 - x)):.4f}  formula {1/8 + 1/(4*f):.4f}')
R('== large colonies, threshold benefits (u0 = 0.05..0.95, c = 0.05..0.40): effect of one mate fewer')
for mode in ('add', 'dom', 'rec'):
    for f in range(1, 8):
        cnt = {}
        for u in np.arange(0.05, 0.96, 0.01):
            for c in np.arange(0.05, 0.45, 0.05):
                k = classify(outcome(f, mode, step(u), c), outcome(f + 1, mode, step(u), c)); cnt[k] = cnt.get(k, 0) + 1
        R(f'  {mode} {f+1} -> {f} mates: {dict(sorted(cnt.items()))}')
R('== large colonies, logistic benefits (midpoints 0.2..0.8, c = 0.05..0.40): cases in which one mate fewer hurts (incl. mixed)')
for mode in ('add', 'dom', 'rec'):
    for sig in (5, 10, 20, 40, 80):
        line = []
        for f in range(1, 8):
            h = tot = 0
            for m0 in np.arange(0.2, 0.81, 0.05):
                phi = lambda p, m0=m0, s=sig: 1 / (1 + np.exp(-s * (p - m0)))
                for c in np.arange(0.05, 0.45, 0.05):
                    k = classify(outcome(f, mode, phi, c), outcome(f + 1, mode, phi, c)); tot += 1; h += k in ('hurts', 'mixed')
            line.append(f'{f+1}->{f}: {h}/{tot}')
        R(f'  {mode} slope {sig}: ' + '  '.join(line))
R('== examples, additive: large-colony limit')
for u0, c in ((0.76, 0.2), (0.17, 0.2)):
    R(f'  threshold {u0}, c={c}:', {f: outcome(f, 'add', step(u0), c) for f in (1, 2, 3)})
R('== finite colonies, additive (threshold at m = ceil(u0 n), exact)')
def rest_finite(n, f, u0, c, N=400):
    m = threshold_index(u0, n); X = []; G = []
    for q in np.linspace(0.005, 0.995, N):
        p, w = patriline_mixture(f, q, 'add'); pC, pD, x = partners_from_J(J_from_mixture(n, p, w))
        X.append(x); G.append(weights(pC, pD)[m - 1] - c)
    X = np.array(X); G = np.array(G)
    return [(round(X[i] - G[i] * (X[i + 1] - X[i]) / (G[i + 1] - G[i]), 3), 's' if G[i] > 0 else 'u')
            for i in range(N - 1) if G[i] * G[i + 1] < 0]
for n in (200, 600, 2000, 5000):
    R(f'  n={n}: threshold 0.76', {f: rest_finite(n, f, 0.76, 0.2) for f in (2, 3)}, ' threshold 0.17', {f: rest_finite(n, f, 0.17, 0.2) for f in (2, 3)})
R('== group fission')
for n in (10, 20, 40):
    viol = 0; tot = 0
    for x in np.linspace(0.05, 0.95, 19):
        P = fission_kernel(n, x, 0.0); PJ = binom.pmf(np.arange(n + 1), n, x)
        Dp = weights(*partners_from_J(PJ)[:2])
        for t in range(39):
            PJ = PJ @ P; D = weights(*partners_from_J(PJ)[:2]); tot += 1; viol += (D - Dp).min() < -1e-10; Dp = D
        Dp = None
        for m in (0.5, 0.3, 0.2, 0.1, 0.05, 0.02, 0.01):
            D = weights(*partners_from_J(stationary(fission_kernel(n, x, m)))[:2])
            if Dp is not None: tot += 1; viol += (D - Dp).min() < -1e-10
            Dp = D
    R(f'  n={n}: a weight fell in {viol} of {tot} comparisons')
x = 0.5; P = fission_kernel(20, x); PJ = binom.pmf(np.arange(21), 20, x); r = []
for t in range(40): r.append(relatedness_from_J(PJ)); PJ = PJ @ P
R('  n=20 relatedness after 5 and 39 cycles:', round(r[5], 3), round(r[39], 3))
R('  n=20 stationary relatedness at m = 0.5 and 0.01:', round(relatedness_from_J(stationary(fission_kernel(20, x, 0.5))), 3), round(relatedness_from_J(stationary(fission_kernel(20, x, 0.01))), 3))
```
