## Supplementary material for "Positive assortment can impair the evolution of public goods": s07_matessi_karlin.py

```
"""Reproduction of Matessi & Karlin (1986): critical benefit-to-cost ratios (SI Section S9, Fig. S7)."""
from _setup import *
import numpy as np
from assortpg.mk1986 import critical_bc
from assortpg.plotstyle import plt, NONPROD as TEAL, PROD as ORANGE, MUTED
R = Report('s07_matessi_karlin')
alphas = np.round(np.arange(0.2, 1.0001, 0.05), 3); res = {}
for m in (0.0, 2 * np.sqrt(2), 10.0):
    for q in (0.0, 1.0):
        res[(m, q)] = [critical_bc(a, m, q, hi=1e5) for a in alphas]
        R(f'm={m:.3f} q={q}:', [round(v, 2) for v in res[(m, q)]])
R('closed form 2/a + 3m + m^2 a (q = 0): max relative error',
  max(abs(v - (2 / a + 3 * m + m * m * a)) / v for m in (0.0, 2 * np.sqrt(2), 10.0) for a, v in zip(alphas, res[(m, 0.0)])))
R('linear benefit, q = 1: compare 2/alpha^2:', max(abs(v - 2 / a ** 2) / v for a, v in zip(alphas, res[(0.0, 1.0)])))
# closed form for intruders that express altruism with probability q (SI Section S9): with theta = alpha + (1 - alpha) q,
# (b/c)* = 2 theta (1 + m theta)(1 + m theta - m alpha / 2) / alpha^2
closed = lambda a, m, q: 2 * (a + (1 - a) * q) * (1 + m * (a + (1 - a) * q)) * (1 + m * (a + (1 - a) * q) - m * a / 2) / a ** 2
R('closed form for any q: max relative error against the bisection (m = 0, 2 sqrt 2, 10; q = 0, 0.05, 0.1, 0.2, 0.5, 1; alpha = 0.2, 0.35, 0.5, 0.8, 1):',
  max(abs(critical_bc(a, m, q, hi=1e5) / closed(a, m, q) - 1) for m in (0.0, 2 * np.sqrt(2), 10.0) for q in (0, 0.05, 0.1, 0.2, 0.5, 1) for a in (0.2, 0.35, 0.5, 0.8, 1.0)))
al_ = np.linspace(0.2, 1, 801)
for m in (2 * np.sqrt(2), 10.0):
    R(f'm={m:.3f}: the closed form is not monotone in alpha (0.2 to 1) up to q = {max(q for q in np.arange(0, 0.5, 0.001) if not np.all(np.diff(closed(al_, m, q)) < 0)):.3f}')
fig, ax = plt.subplots(1, 3, figsize=(7.4, 2.6))
for i, (m, ttl) in enumerate(((0.0, "A  linear benefit"), (2 * np.sqrt(2), "B  concave, m = 2√2"), (10.0, "C  concave, m = 10"))):
    for q, col in ((0.0, TEAL), (1.0, ORANGE)):
        ax[i].plot(alphas, res[(m, q)], color=col, marker='o', ms=3)
    if m == 0:
        ax[i].plot(alphas, 2 / alphas, color=MUTED, ls=':', lw=1.2); ax[i].plot(alphas, 2 / alphas ** 2, color=MUTED, ls=':', lw=1.2)
    ax[i].set_yscale('log'); ax[i].set_title(ttl, loc='left', fontsize=9.5); ax[i].set_xlabel("proportion of siblings α")
ax[0].set_ylabel("critical b/c for stable\nfixation of altruism")
ax[2].set_ylim(bottom=res[(10.0, 0.0)][0] * 0.42)  # room below the lower curve for its label
ax[2].text(0.22, res[(10.0, 0.0)][0] * 0.55, "intruders never altruists", color=TEAL, fontsize=7.5)
ax[2].text(0.5, res[(10.0, 1.0)][6] * 1.15, "intruders express altruism", color=ORANGE, fontsize=7.5)
fig.tight_layout(); fig.savefig(os.path.join(OUT, 'figS7_matessi_karlin.png'), dpi=300)
R('saved figS7_matessi_karlin.png')
```
