## Supplementary material for "Positive assortment can impair the evolution of public goods": s08_bernstein.py

```
"""Bernstein representations and bounds on the number of rest points (SI Section S8)."""
from _setup import *
import numpy as np
from scipy.stats import binom
from assortpg.core import gradient, fam_beta, fam_clonal, fam_founder
R = Report('s08_bernstein'); rng = np.random.default_rng(7)
xs = np.linspace(1e-4, 1 - 1e-4, 4001)
def sc(v):
    v = v[np.abs(v) > 1e-12]; return int(np.sum(np.sign(v[1:]) != np.sign(v[:-1])))
def curve(b, c, fam, par, n): return np.array([gradient(b, c, *fam(n, x, par)) for x in xs])
err = 0
for _ in range(200):
    n = rng.integers(3, 40); f = rng.integers(1, 8); b = np.cumsum(rng.normal(0, 1, n + 1)); c = rng.uniform(0, 1)
    k = np.arange(n)
    g = np.array([binom.pmf(k, n - 1, (j + 1) / f) @ b[1:] - c - binom.pmf(k, n - 1, j / f) @ b[:-1] for j in range(f)])
    for x in rng.uniform(0, 1, 5): err = max(err, abs(gradient(b, c, *fam_founder(n, x, f)) - binom.pmf(np.arange(f), f - 1, x) @ g))
R('founder groups are a Bernstein polynomial of degree f-1 (Eq. S15), max error', f'{err:.1e}')
err = 0
for _ in range(200):
    n = rng.integers(2, 40); r = rng.uniform(); b = np.cumsum(rng.normal(0, 1, n + 1)); c = rng.uniform(0, 1)
    co = (1 - r) * np.diff(b) + r * (b[-1] - b[0]) - c
    for x in rng.uniform(0, 1, 5): err = max(err, abs(gradient(b, c, *fam_clonal(n, x, r)) - binom.pmf(np.arange(n), n - 1, x) @ co))
R('clonal mixtures are a Bernstein polynomial with shifted coefficients (Eq. S14), max error', f'{err:.1e}')
viol = {'clonal': 0, 'founder': 0, 'beta': 0}; eq = dict(viol)
for _ in range(400):
    n = int(rng.integers(3, 25)); b = np.concatenate([[0], np.cumsum(rng.normal(0, 1, n))]); c = rng.uniform(-0.5, 1)
    r = rng.uniform(0.02, 0.95); f = int(rng.integers(1, 7)); k = np.arange(n)
    co = {'clonal': (1 - r) * np.diff(b) + r * (b[-1] - b[0]) - c,
          'founder': np.array([binom.pmf(k, n - 1, (j + 1) / f) @ b[1:] - c - binom.pmf(k, n - 1, j / f) @ b[:-1] for j in range(f)]),
          'beta': (1 + (n - 1) * r) * np.diff(b) - c}
    for name, fam, par in (('clonal', fam_clonal, r), ('founder', fam_founder, f), ('beta', fam_beta, r)):
        a, bound = sc(curve(b, c, fam, par, n)), sc(co[name]); viol[name] += a > bound; eq[name] += a == bound
R('sign changes of the gradient exceed those of the coefficients (400 cases each):', viol)
R('bound attained:', eq)
```
