## Supplementary material for "Positive assortment can impair the evolution of public goods": s09_largest_cost.py

```
"""SI Section S6.3 and the main-text section 'The same relatedness can sustain very different costs':
the largest cost that a threshold good can bear, c_max = max_x D_m(x), at the same pairwise relatedness
in clonal mixtures, beta-binomial groups and founder groups, with the closed forms and approximations."""
from _setup import *
import csv
import numpy as np
from math import sqrt, pi
from scipy.special import betaln
from assortpg.core import weights, fam_beta, fam_clonal, fam_founder, step, founder_limit_gradient
R = Report('s09_largest_cost')
xs = np.linspace(0.0025, 0.9975, 799)
def cmax(n, m, fam, par):
    """largest value over x of the weight on the step at m producers"""
    return max(weights(*fam(n, x, par))[m - 1] for x in xs)
def n_eff(n, r): return 1 / (r + (1 - r) / (n - 1))
def beta_large(h, rho):
    """large-group limit for beta-binomial groups: the weight becomes h^a (1-h)^b (a+b) / (a b B(a,b)), a = xS, b = (1-x)S, S = (1-rho)/rho"""
    S = (1 - rho) / rho; a, b = xs * S, (1 - xs) * S
    return float(np.max(np.exp(a * np.log(h) + b * np.log(1 - h) - betaln(a, b)) * (a + b) / (a * b)))
RS = (0.01, 0.02, 0.05, 0.1, 0.2); rows = []
for n in (100, 400):
    for h0 in (0.3, 0.5):
        m = int(round(h0 * (n - 1))) + 1; h = (m - 1) / (n - 1); E = cmax(n, m, fam_beta, 0)
        for r in RS:
            f = round(1 / r)
            rows.append(dict(n=n, h=h, r=r, founders=f, random=E, clonal=cmax(n, m, fam_clonal, r), clonal_formula=r + (1 - r) * E,
                             beta_binomial=cmax(n, m, fam_beta, r), founder=cmax(n, m, fam_founder, f), approximation=1 / sqrt(2 * pi * n_eff(n, r) * h * (1 - h))))
for h in (0.3, 0.5):
    for r in RS:
        f = round(1 / r)
        rows.append(dict(n='large', h=h, r=r, founders=f, random=0.0, clonal=r, clonal_formula=r, beta_binomial=beta_large(h, r),
                         founder=max(founder_limit_gradient(step(h), f, 0, x) for x in xs), approximation=sqrt(r / (2 * pi * h * (1 - h)))))
with open(os.path.join(OUT, 'tableS_largest_cost.csv'), 'w', newline='') as fh:
    w = csv.DictWriter(fh, fieldnames=list(rows[0])); w.writeheader(); w.writerows(rows)
R('n      h      r     founders  random  clonal  r+(1-r)E  beta-bin  founder  approx   founder/clonal  beta/clonal')
for q in rows:
    R(f"{str(q['n']):6s} {q['h']:.3f}  {q['r']:.2f}  {q['founders']:5d}     {q['random']:.4f}  {q['clonal']:.4f}  {q['clonal_formula']:.4f}    {q['beta_binomial']:.4f}    {q['founder']:.4f}   {q['approximation']:.4f}   "
      f"{q['founder'] / q['clonal']:.2f}            {q['beta_binomial'] / q['clonal']:.2f}")
R('== clonal mixture: largest |exact - (r + (1 - r)E)| =', f"{max(abs(q['clonal'] - q['clonal_formula']) for q in rows):.1e}")
fin = [q for q in rows if q['n'] != 'large']; big = [q for q in rows if q['n'] == 'large']
for name, sel in (('groups of 100 and 400, approximation with n_e', fin), ('large groups, sqrt(r / (2 pi h (1 - h)))', big)):
    rb = [q['approximation'] / q['beta_binomial'] for q in sel]; rf = [q['approximation'] / q['founder'] for q in sel]
    R(f'== {name}: relative to beta-binomial {min(rb):.3f} to {max(rb):.3f}; relative to founder groups {min(rf):.3f} to {max(rf):.3f}')
for label, sel in (('n = 100, h = 0.3', [q for q in rows if q['n'] == 100 and q['h'] < 0.4]), ('n = 400, h = 0.3', [q for q in rows if q['n'] == 400 and q['h'] < 0.4]), ('large groups, h = 0.3', [q for q in big if q['h'] == 0.3])):
    ra = [q[k] / q['clonal'] for q in sel for k in ('beta_binomial', 'founder')]
    R(f'== {label}: beta-binomial and founder groups relative to a clonal mixture: {min(ra):.2f} to {max(ra):.2f}')
R('saved tableS_largest_cost.csv')
# ---------------------------------------------------------------- figure (main-text Fig. 4), 183 mm wide
# Methods:
# 1. A good produced when at least a fraction h = 0.3 of the group are producers. The largest cost that producers can
#    bear is the largest value, over the frequency of producers, of the weight on that step.
# 2. A: large groups. Clonal mixture: r. Beta-binomial groups: the large-group limit of the weight, maximised over 799
#    frequencies. Founder groups: the limit game with f founders (relatedness 1/f), for 16 numbers of founders from 4 to 200.
# 3. B: groups of 100 (threshold 31 producers). Exact weights maximised over 799 frequencies; clonal mixture r + (1 - r)E,
#    with E the value in random groups.
# 4. Dashed lines: sqrt(r / (2 pi h (1 - h))) in A, and the same with the effective group size n_e in B.
from scipy.stats import binom
from assortpg.plotstyle import plt, INK, PROD_DARK, PROD_LIGHT
plt.rcParams.update({'legend.frameon': False, 'font.size': 9, 'axes.labelsize': 9, 'xtick.labelsize': 7.5, 'ytick.labelsize': 7.5, 'xtick.direction': 'out', 'ytick.direction': 'out'})
H0 = 0.3; RG = np.geomspace(0.005, 0.5, 33); FS = np.array([4, 5, 6, 7, 8, 10, 12, 15, 20, 25, 33, 50, 70, 100, 140, 200]); MUTED2 = '#555555'
big_beta = np.array([beta_large(H0, r) for r in RG])
big_found = np.array([max(founder_limit_gradient(step(H0), int(f), 0, x) for x in xs) for f in FS])
N1 = 100; M1 = int(round(H0 * (N1 - 1))) + 1; H1 = (M1 - 1) / (N1 - 1); E1 = cmax(N1, M1, fam_beta, 0)
fin_beta = np.array([cmax(N1, M1, fam_beta, r) for r in RG]); fin_found = np.array([cmax(N1, M1, fam_founder, int(f)) for f in FS])
R(f'== Fig. 4, h = {H0}: large groups, beta-binomial relative to clonal at r = {RG[0]:.3f} and {RG[-1]:.1f}: {big_beta[0] / RG[0]:.1f}, {big_beta[-1] / RG[-1]:.2f}')
R(f'   slope of log c_max against log r between r = 0.005 and 0.05 in large groups: beta-binomial {np.polyfit(np.log(RG[RG <= 0.05]), np.log(big_beta[RG <= 0.05]), 1)[0]:.3f}, '
  f'founder groups (f = 20 to 200) {np.polyfit(np.log(1 / FS[FS >= 20]), np.log(big_found[FS >= 20]), 1)[0]:.3f}, clonal mixture 1')
R(f'   groups of {N1}: random groups {E1:.4f}; at r = 0.01: clonal {0.01 + 0.99 * E1:.4f}, beta-binomial {cmax(N1, M1, fam_beta, 0.01):.4f}, 100 founders {cmax(N1, M1, fam_founder, 100):.4f}')
fig, axs = plt.subplots(1, 2, figsize=(7.2, 3.15), sharey=True); fig.subplots_adjust(left=0.085, right=0.985, bottom=0.155, top=0.80, wspace=0.10)
for ax, letter, title in ((axs[0], 'A', 'Large groups: the largest cost rises as r in\nclonal mixtures and as √r in the others'), (axs[1], 'B', f'Groups of {N1}: the same difference, above\nthe cost that random groups can bear')):
    ax.text(0.0, 1.245, letter, transform=ax.transAxes, fontsize=10, fontweight='bold', color='black', ha='left', va='top')
    ax.text(0.075, 1.24, title, transform=ax.transAxes, fontsize=9, color=INK, ha='left', va='top', linespacing=1.15)
    ax.set_xscale('log'); ax.set_yscale('log'); ax.set_xlim(0.0045, 0.56); ax.set_ylim(0.004, 1.0)
    ax.set_xticks([0.005, 0.01, 0.02, 0.05, 0.1, 0.2, 0.5]); ax.set_xticklabels(['0.005', '0.01', '0.02', '0.05', '0.1', '0.2', '0.5']); ax.set_yticks([0.01, 0.1, 1]); ax.set_yticklabels(['0.01', '0.1', '1']); ax.minorticks_off()
    ax.set_xlabel('relatedness')
axs[0].set_ylabel('largest cost that producers can bear')
ax = axs[0]
ax.plot(RG, np.sqrt(RG / (2 * np.pi * H0 * (1 - H0))), color=MUTED2, lw=0.9, ls=(0, (4, 3)), zorder=2)
ax.plot(RG, RG, color=PROD_LIGHT, lw=2, zorder=3); ax.plot(RG, big_beta, color=PROD_DARK, lw=2, zorder=3); ax.plot(1 / FS, big_found, 'o', mfc='white', mec=INK, mew=1, ms=4, zorder=4)
from matplotlib.lines import Line2D
HB = [Line2D([], [], color=PROD_DARK, lw=2, label='beta-binomial groups'), Line2D([], [], marker='o', ls='', mfc='white', mec=INK, mew=1, ms=4, label='founder groups'), Line2D([], [], color=PROD_LIGHT, lw=2, label='clonal mixture')]
ax.legend(handles=HB + [Line2D([], [], color=MUTED2, lw=0.9, ls=(0, (4, 3)), label='√(r / 2πh(1 − h))')], loc='upper left', bbox_to_anchor=(0.0, 1.02), fontsize=8, handlelength=1.6, borderpad=0.2, labelspacing=0.3)
ax = axs[1]
ax.axhline(E1, color=MUTED2, lw=0.8, ls=':', zorder=1)
ax.plot(RG, 1 / np.sqrt(2 * np.pi * np.array([n_eff(N1, r) for r in RG]) * H1 * (1 - H1)), color=MUTED2, lw=0.9, ls=(0, (4, 3)), zorder=2)
ax.plot(RG, RG + (1 - RG) * E1, color=PROD_LIGHT, lw=2, zorder=3); ax.plot(RG, fin_beta, color=PROD_DARK, lw=2, zorder=3); ax.plot(1 / FS, fin_found, 'o', mfc='white', mec=INK, mew=1, ms=4, zorder=4)
ax.legend(handles=[Line2D([], [], color=MUTED2, lw=0.9, ls=(0, (4, 3)), label='√ law with the effective group size'), Line2D([], [], color=MUTED2, lw=0.8, ls=':', label='random groups')], loc='lower left', bbox_to_anchor=(0.0, 0.0), fontsize=8, handlelength=1.6, borderpad=0.2, labelspacing=0.3)
fig.savefig(os.path.join(OUT, 'fig4_largest_cost.png'), dpi=300); plt.close(fig)
R('saved fig4_largest_cost.png')
```
