## Supplementary material for "Positive assortment can impair the evolution of public goods": s10_si_figures.py

```
"""SI figures S1 to S5.
S1: the Warburg example (SI Section S5). S2: weights in founder groups, where the criterion of Theorem 1 fails (S6).
S3: how steep a smooth benefit must be (S6). S4: the rule for a sharp threshold over every threshold and number of
founders (Proposition 8). S5: colony size, and colonies of a queen with several mates (S6, S6.1).
Run s04 first: S3 and S5 read the tables that it saves."""
from _setup import *
import csv
import numpy as np
from assortpg.core import *
from assortpg.structures import patriline_mixture
from assortpg.plotstyle import plt, INK, PROD, PROD_DARK, PROD_LIGHT, FIT, FIT_DARK
from matplotlib.lines import Line2D
from matplotlib.colors import ListedColormap
from matplotlib.patches import Patch
R = Report('s10_si_figures')
plt.rcParams.update({'legend.frameon': False, 'font.size': 9, 'axes.labelsize': 9, 'legend.fontsize': 8, 'xtick.labelsize': 7.5, 'ytick.labelsize': 7.5, 'xtick.direction': 'out', 'ytick.direction': 'out'})
MUTED2, LIGHT, SHADE = '#555555', '#b4b4b4', '#e3e3e3'
def head(ax, letter, title, top=1.20):
    """panel letter and title, both aligned at the top of the title"""
    ax.text(0.0, top + 0.005, letter, transform=ax.transAxes, fontsize=10, fontweight='bold', color='black', ha='left', va='top')
    ax.text(0.085, top, title, transform=ax.transAxes, fontsize=9, color=INK, ha='left', va='top', linespacing=1.15)
def save(fig, name): fig.savefig(os.path.join(OUT, name), dpi=300); plt.close(fig); R('saved ' + name)

# ================================================================ Fig. S1: the Warburg example
# Methods:
# 1. Self-poisoning benefit of Archetti (2014) in groups of 50 (it peaks when half the cells are glycolytic), cost 0.02.
# 2. For each level of assortment, the rest points of the gradient (1,500 frequencies, then root finding) and the mean
#    fitness at the highest stable state; where no stable state with glycolytic cells remains, the mean fitness is b(0).
# 3. Clonal mixtures for 41 values of r from 0 to 0.08; beta-binomial groups for 43 values of rho from 0 to 0.7.
bw, cw = warburg(), 0.02
def state(fam, par):
    rp, z, o = rest_points(bw, cw, fam, par)
    st = [x for x, t in rp if t == 's'] + ([1.0] if o else []); un = [x for x, t in rp if t == 'u']
    top = max(st) if st else 0.0
    return top, (max(u for u in un if u < top) if [u for u in un if u < top] else np.nan), mean_fitness(bw, cw, top, fam, par)
GRID = {'clonal': np.linspace(0, 0.08, 41), 'beta': np.linspace(0, 0.7, 43)}
WAR = {fam: np.array([state(fam, p) for p in GRID[fam]]) for fam in GRID}
for fam in GRID:
    lost = GRID[fam][WAR[fam][:, 0] <= 0]; k = int(np.argmax(WAR[fam][:, 2]))
    R(f'== Warburg example, {fam}: glycolytic cells at {WAR[fam][0, 0]:.3f} without assortment; lost from {lost[0]:.3f} on this grid; '
      f'mean fitness {WAR[fam][0, 2]:.3f} without assortment, highest {WAR[fam][k, 2]:.3f} at {GRID[fam][k]:.3f}, {WAR[fam][-1, 2]:.3f} at {GRID[fam][-1]:.2f}')
fig, axs = plt.subplots(2, 2, figsize=(7.2, 4.6), sharex='col', sharey='row'); fig.subplots_adjust(left=0.09, right=0.985, bottom=0.11, top=0.86, wspace=0.10, hspace=0.22)
for j, (fam, lab, name, col) in enumerate((('clonal', 'fraction of clonal groups, r', 'clonal mixture', PROD_LIGHT), ('beta', 'relatedness, ρ', 'beta-binomial groups', PROD_DARK))):
    g, w = GRID[fam], WAR[fam]; ok = w[:, 0] > 0
    ax = axs[0, j]; head(ax, 'AB'[j], ('Clonal mixture: glycolytic cells decline\nand are lost at r ≈ 0.06' if fam == 'clonal' else 'Beta-binomial groups: weak assortment helps,\nstronger assortment does not'), top=1.30)
    ax.plot(g[ok], w[ok, 0], color=col, lw=2); ax.plot(g[ok], w[ok, 1], color=col, lw=1.4, ls=(0, (3, 2)))
    if (~ok).any(): ax.plot(g[~ok], np.zeros((~ok).sum()), color=col, lw=2)
    ax.set_ylim(-0.02, 0.5); ax.set_yticks([0, 0.2, 0.4]); ax.set_yticklabels(['0', '0.2', '0.4'])
    ax = axs[1, j]; ax.plot(g, w[:, 2], color=FIT, lw=2); ax.set_xlabel(lab); ax.set_ylim(0, 1.05); ax.set_yticks([0, 0.5, 1]); ax.set_yticklabels(['0', '0.5', '1'])
    ax.set_xlim(g[0], g[-1])
axs[0, 0].set_ylabel('frequency of\nglycolytic cells'); axs[1, 0].set_ylabel('mean fitness')
axs[0, 0].legend(handles=[Line2D([], [], color=MUTED2, lw=2, label='stable'), Line2D([], [], color=MUTED2, lw=1.4, ls=(0, (3, 2)), label='tipping point')], loc='upper right', handlelength=1.8, borderpad=0.2)
save(fig, 'figS1_warburg.png')

# ================================================================ Fig. S2: weights in founder groups
# Methods:
# 1. Weights D_m for groups of n members founded by two or by three individuals, and for random groups, at a producer
#    frequency of 0.3, for n = 40 and n = 200.
# 2. Shaded: thresholds at which the weight is lower with two founders than with three.
FCOL = {2: PROD_DARK, 3: PROD}
fig, axs = plt.subplots(1, 2, figsize=(7.2, 3.0), sharey=True); fig.subplots_adjust(left=0.085, right=0.985, bottom=0.16, top=0.79, wspace=0.10)
for ax, n, letter in ((axs[0], 40, 'A'), (axs[1], 200, 'B')):
    m = np.arange(1, n + 1); D = {f: weights(*fam_founder(n, 0.3, f)) for f in (2, 3)}; D0 = weights(*fam_beta(n, 0.3, 0))
    low = D[2] < D[3] - 1e-12; worst = int(np.argmin(D[2] - D[3]))
    R(f'== founder groups, n = {n}, x = 0.3: the weight is lower with 2 founders than with 3 at {low.sum()} of {n} thresholds (m = {m[low].min()} to {m[low].max()}); largest fall {-(D[2] - D[3]).min():.4f} at m = {m[worst]}')
    if n == 40: R(f'   D_25: {D[3][24]:.4f} with 3 founders, {D[2][24]:.4f} with 2 (fall {D[3][24] - D[2][24]:.4f})')
    ax.fill_between(m / n, 0, 0.78, where=low, color=SHADE, lw=0, zorder=1, step='mid')
    ax.plot(m / n, D0, color=LIGHT, lw=1.3, zorder=2); ax.plot(m / n, D[3], color=FCOL[3], lw=2, zorder=3); ax.plot(m / n, D[2], color=FCOL[2], lw=2, zorder=4)
    head(ax, letter, f'Colonies of {n}: ' + ('a few weights fall\nwith one founder fewer' if n == 40 else 'more weights fall,\nand by more'), top=1.24)
    ax.text(0.03, 0.725, '2 founders', color=FCOL[2], fontsize=8, ha='left', va='bottom'); ax.text(0.03, 0.44, '3 founders', color=FCOL[3], fontsize=8, ha='left', va='top')
    ax.text(0.30, D0.max() + 0.02, 'random groups', color='#8a8a8a', fontsize=8, ha='center', va='bottom')
    ax.text((m[low].min() + m[low].max()) / (2 * n), 0.90, 'lower with\n2 founders', color=MUTED2, fontsize=7.5, ha='center', va='top', linespacing=1.1)
    ax.set_xlim(0, 1); ax.set_ylim(0, 0.92); ax.set_xticks([0, 0.5, 1]); ax.set_xticklabels(['0', '0.5', '1']); ax.set_yticks([0, 0.3, 0.6, 0.9]); ax.set_yticklabels(['0', '0.3', '0.6', '0.9']); ax.set_xlabel('threshold as a fraction of the group, m/n')
axs[0].set_ylabel('weight $D_m$')
save(fig, 'figS2_founder_weights.png')

# ================================================================ Fig. S3: how steep a smooth benefit must be
# Methods:
# 1. The scan of s04 over logistic benefits in large founder groups: slopes 5 to 80, five midpoints, four costs, f = 2 to 30.
# 2. For each slope and each number of founders after one is removed, the number of comparisons (of up to 20) in which
#    one founder fewer lowered the stable mixture or raised the tipping point.
# 3. Line: f - 1 = slope / (2 ln 9), below which the benefit rises from 10% to 90% of its range within one founder's share.
rows = [q for q in csv.DictReader(open(os.path.join(OUT, 'tableS_founder_steps.csv'))) if q['slope'] != 'sharp']
cnt = {}; tot = {}
for q in rows:
    if int(q['stable_compared']) or int(q['tipping_compared']):
        key = (float(q['slope']), int(q['founders']) - 1); tot[key] = tot.get(key, 0) + 1; cnt[key] = cnt.get(key, 0) + (int(q['stable_lowered']) or int(q['tipping_raised']))
harm = {k: v for k, v in cnt.items() if v}
R(f'== logistic scan: {sum(harm.values())} harmful comparisons in {len(harm)} cells (slope, founders after removal); all below the line f - 1 = slope / (2 ln 9): {all(f1 < s / (2 * np.log(9)) for s, f1 in harm)}')
fig = plt.figure(figsize=(4.9, 3.2)); ax = fig.add_axes([0.115, 0.15, 0.56, 0.66])
sl = np.geomspace(4, 100, 50); ax.fill_between(sl, 0, sl / (2 * np.log(9)), color=SHADE, lw=0, zorder=1); ax.plot(sl, sl / (2 * np.log(9)), color=MUTED2, lw=0.9, zorder=2)
ax.scatter([k[0] for k in tot if k not in harm], [k[1] for k in tot if k not in harm], s=3, color=LIGHT, zorder=3, lw=0)
ax.scatter([k[0] for k in harm], [k[1] for k in harm], s=[10 + 9 * v for v in harm.values()], color=INK, zorder=4, lw=0)
ax.text(0.0, 1.07, 'One founder fewer hurts only where the benefit\nrises within one founder’s share of the group', transform=ax.transAxes, fontsize=9, color=INK, ha='left', va='bottom', linespacing=1.15)
ax.set_xscale('log'); ax.set_xlim(4, 100); ax.set_xticks([5, 10, 20, 40, 80]); ax.set_xticklabels(['5', '10', '20', '40', '80']); ax.minorticks_off(); ax.set_ylim(0, 30); ax.set_yticks([1, 10, 20, 29])
ax.set_xlabel('slope of the benefit'); ax.set_ylabel('founders after one is removed')
ax.legend(handles=[Line2D([], [], marker='o', ls='', color=INK, ms=4.5, label='hurts in 1 comparison'), Line2D([], [], marker='o', ls='', color=INK, ms=8, label=f'in {max(harm.values())}'), Line2D([], [], marker='o', ls='', color=LIGHT, ms=2.5, label='never')],
          loc='upper left', bbox_to_anchor=(1.03, 1.0), handletextpad=0.3, borderpad=0.2, labelspacing=0.5)
save(fig, 'figS3_slope.png')

# ================================================================ Fig. S4: the rule for a sharp threshold (Proposition 8)
# Methods:
# 1. For each threshold h (181 values from 0.05 to 0.95) and each number of founders f from 2 to 30, the number of producer
#    founders needed with f and with f - 1 founders, k = ceil(hf) and ceil(h(f - 1)).
# 2. By Proposition 8, one founder fewer raises the tipping point if k is unchanged and lowers the stable mixture if k
#    drops by one; if k = 1 or k = f it moves neither rest point against producers.
#    The proposition does not cover thresholds that are a multiple of 1/f or 1/(f - 1) (white in A).
# 3. B: the share of the steps from f to f - 1 founders, f = 3 to 30 and f = 3 to 300, in which k drops.
HS = np.linspace(0.05, 0.95, 181); FF = np.arange(2, 31)
def on_grid4(h, f): return abs(h * f - round(h * f)) < 1e-9 or abs(h * (f - 1) - round(h * (f - 1))) < 1e-9
def kind(h, f):
    if on_grid4(h, f): return 3                                        # on a grid point: the rule need not hold (excluded)
    kf, kg = threshold_index(h, f), threshold_index(h, f - 1)
    return 0 if (kf == 1 or kf == f) else (1 if kg == kf else 2)        # 0 neither, 1 tipping point raised, 2 stable mixture lowered
K = np.array([[kind(h, f) for f in FF] for h in HS])
share = lambda F: np.array([np.mean([threshold_index(h, f) - threshold_index(h, f - 1) for f in range(3, F + 1)]) for h in HS])
s30, s300 = share(30), share(300)
R(f'== rule map: of {K.size} pairs (h, f), tipping point raised in {(K == 1).sum()}, stable mixture lowered in {(K == 2).sum()}, neither in {(K == 0).sum()}, on a grid point (excluded) in {(K == 3).sum()}')
R(f'   share of steps in which one producer founder fewer is needed, minus h: largest difference {abs(s30 - HS).max():.3f} for f up to 30, {abs(s300 - HS).max():.4f} for f up to 300')
fig = plt.figure(figsize=(7.2, 3.4)); axA = fig.add_axes([0.085, 0.15, 0.50, 0.62]); axB = fig.add_axes([0.70, 0.15, 0.285, 0.62])
CM = ListedColormap(['#ececec', PROD_LIGHT, PROD_DARK, 'white'])
axA.pcolormesh(np.arange(1.5, 31), np.linspace(HS[0] - 0.0025, HS[-1] + 0.0025, len(HS) + 1), K, cmap=CM, vmin=0, vmax=3, rasterized=True)
head(axA, 'A', 'Which rest point one founder fewer moves against producers', top=1.27)
axA.legend(handles=[Patch(fc=PROD_LIGHT, label='tipping point raised'), Patch(fc=PROD_DARK, label='stable mixture lowered'), Patch(fc='#ececec', label='neither'), Patch(fc='white', ec=MUTED2, lw=0.5, label='threshold on a grid point')], loc='lower left', bbox_to_anchor=(-0.01, 1.0), ncol=2, handlelength=1.1, columnspacing=1.2, borderpad=0.1)
axA.set_xlabel('founders before one is removed'); axA.set_ylabel('threshold (fraction of the group)'); axA.set_xticks([2, 5, 10, 15, 20, 25, 30]); axA.set_yticks([0.05, 0.5, 0.95]); axA.set_yticklabels(['0.05', '0.5', '0.95'])
for s_ in ('top', 'right'): axA.spines[s_].set_visible(False)
head(axB, 'B', 'It is the stable mixture in\na share of the steps equal\nto the threshold', top=1.27)
axB.plot([0, 1], [0, 1], color=MUTED2, lw=0.8, ls=':'); axB.plot(HS, s30, color=PROD_DARK, lw=1.6)
axB.set_xlim(0, 1); axB.set_ylim(0, 1); axB.set_xticks([0, 0.5, 1]); axB.set_xticklabels(['0', '0.5', '1']); axB.set_yticks([0, 0.5, 1]); axB.set_yticklabels(['0', '0.5', '1'])
axB.set_xlabel('threshold (fraction of the group)'); axB.set_ylabel('share of steps (3 to 30 founders)')
save(fig, 'figS4_rule_map.png')

# ================================================================ Fig. S5: colony size, and a queen with several mates
# Methods:
# 1. A: the smallest colony in which some weight falls when one founder is removed, from the search of s04.
# 2. B: large colonies of a diploid queen mated with f haploid males, additive expression, good produced when at least 76%
#    of the workers are producers, cost 0.2. Tipping point and stable state from the gradient on 1,999 allele frequencies.
#    A segment is dark when one mate fewer raises the tipping point or lowers the stable state by more than 0.01.
small = [(int(q['founders']), int(q['smallest_colony'])) for q in csv.DictReader(open(os.path.join(OUT, 'tableS_smallest_colony.csv')))]
fs_, ns_ = np.array(small).T; slope_, icpt_ = np.polyfit(fs_, ns_, 1)
R(f'== smallest colony in which a weight falls: {dict(small)}; about {slope_:.1f} more members for each additional founder')
qs = np.linspace(1e-3, 1 - 1e-3, 1999)
def mates(f, u0=0.76, c=0.2):
    """tipping point and stable state (as frequencies of producers) in large colonies of a queen with f mates"""
    rws = [patriline_mixture(f, q, 'add') for q in qs]; P = rws[0][0]; Wt = np.array([w for _, w in rws]); X = Wt @ P
    G = (Wt * (P[None, :] - X[:, None]) * step(u0)(P)[None, :]).sum(1) / (X * (1 - X)) - c; tip = []; stab = []
    for i in np.where(np.sign(G[:-1]) * np.sign(G[1:]) < 0)[0]:
        (stab if G[i] > 0 else tip).append(X[i] - G[i] * (X[i + 1] - X[i]) / (G[i + 1] - G[i]))
    if not tip and not stab: return (0.0, 1.0) if G[0] > 0 else (np.nan, np.nan)
    return (tip[0] if tip else (0.0 if G[0] > 0 else np.nan)), (stab[-1] if stab else (1.0 if G[-1] > 0 else np.nan))
MS = list(range(8, 0, -1)); TS = [mates(f) for f in MS]
R('== queen with f mates, threshold 0.76, c = 0.2, large colonies (tipping point, stable state): ' + ', '.join(f'{f}: ({t:.3f}, {s:.3f})' for f, (t, s) in zip(MS, TS)))
fig = plt.figure(figsize=(7.2, 3.1)); axA = fig.add_axes([0.105, 0.16, 0.36, 0.62]); axB = fig.add_axes([0.585, 0.16, 0.40, 0.62])
head(axA, 'A', 'The effect needs large colonies: about 24\nmore members for each additional founder', top=1.27)
xx = np.array([2.6, 8.4]); axA.plot(xx, icpt_ + slope_ * xx, color=LIGHT, lw=1.2, zorder=2); axA.plot(fs_, ns_, 'o', color=INK, ms=4.5, zorder=3)
for f_, n_ in small: axA.text(f_ + 0.15, n_ - 6, str(n_), fontsize=7.5, color=INK, ha='left', va='top')
axA.set_xlim(2.5, 8.9); axA.set_ylim(0, 175); axA.set_xticks(range(3, 9)); axA.set_yticks([0, 50, 100, 150]); axA.set_xlabel('founders before one is removed'); axA.set_ylabel('smallest colony in which\na weight falls')
head(axB, 'B', 'Queen with several mates: one mate fewer\ncan hurt, except from two mates to one', top=1.27)
nb = 0
for i in range(len(MS) - 1):
    for j, worse in ((1, TS[i + 1][1] < TS[i][1] - 0.01), (0, TS[i + 1][0] > TS[i][0] + 0.01)):
        if np.isfinite(TS[i][j]) and np.isfinite(TS[i + 1][j]): nb += worse; axB.plot([i, i + 1], [TS[i][j], TS[i + 1][j]], color=INK if worse else LIGHT, lw=2 if worse else 1.2, zorder=2)
R(f'   steps to one mate fewer that hurt a rest point by more than 0.01: {nb}')
axB.plot(range(len(MS)), [s for _, s in TS], 'o', color=PROD, ms=4.5, zorder=4); axB.plot(range(len(MS)), [t for t, _ in TS], 'o', mfc='white', mec=PROD, mew=1.2, ms=4.5, zorder=4)
axB.set_xticks(range(len(MS))); axB.set_xticklabels(MS); axB.set_xlim(-0.3, len(MS) - 0.7); axB.set_ylim(-0.36, 1.13); axB.set_yticks([0, 0.5, 1]); axB.set_yticklabels(['0', '0.5', '1'])
axB.set_xlabel('mates of the queen (relatedness rises →)'); axB.set_ylabel('frequency of producers'); axB.yaxis.set_label_coords(-0.105, 0.62)
axB.legend(handles=[Line2D([], [], color=INK, lw=2, label='hurts producers'), Line2D([], [], color=LIGHT, lw=1.2, label='helps producers'), Line2D([], [], marker='o', ls='', color=PROD, ms=4.5, label='stable state'),
                    Line2D([], [], marker='o', ls='', mfc='white', mec=PROD, mew=1.2, ms=4.5, label='tipping point')], loc='lower left', bbox_to_anchor=(-0.02, -0.03), ncol=2, handlelength=1.1, borderpad=0.2, labelspacing=0.25, columnspacing=1.0)
save(fig, 'figS5_colonies_mates.png')
```
