## Supplementary material for "Positive assortment can impair the evolution of public goods": s11_concept_figures.py

```
"""Two figures without results, for readers who will not follow the algebra: the opening figure (how groups form at the same
relatedness, and the shapes of the benefit) and the closing summary diagram. The only numbers are those that define the drawings:
group compositions with the frequencies of each population structure at a producer frequency of 1/2 and relatedness 1/2."""
from _setup import *
import textwrap
import numpy as np
from math import comb
from scipy.special import betaln
from matplotlib.patches import Circle, FancyBboxPatch, FancyArrowPatch
from assortpg.plotstyle import plt, PROD, PROD_DARK, PROD_PALE, NONPROD, FIT, FIT_DARK, INK, MUTED
R = Report('s11_concept_figures')
# ---------------------------------------------------------------- compositions of eight groups of six, producers at 1/2
N_, G_ = 6, 8
binom6 = np.array([comb(N_, j) for j in range(N_ + 1)]) / 2.0**N_
bb = np.array([comb(N_, j) * np.exp(betaln(j + 0.5, N_ - j + 0.5) - betaln(0.5, 0.5)) for j in range(N_ + 1)])      # beta-binomial, relatedness 1/2: s = 1, Beta(1/2, 1/2)
clonal = 0.5 * np.array([0.5] + [0] * (N_ - 1) + [0.5]) + 0.5 * binom6                                                 # half of the groups clones, half random
founders = np.zeros(N_ + 1); founders[[0, 3, 6]] = [0.25, 0.5, 0.25]                                                  # two founders, large-group shares
DRAWN = {'random groups': [3, 4, 2, 3, 5, 1, 4, 2], 'clonal mixture': [6, 3, 0, 4, 6, 2, 0, 3], 'members copy one another': [6, 1, 4, 0, 5, 6, 0, 2], 'two founders': [6, 3, 3, 0, 3, 6, 0, 3]}
for name, dist in (('random groups', binom6), ('clonal mixture', clonal), ('members copy one another', bb), ('two founders', founders)):
    d = DRAWN[name]; assert sum(d) == N_ * G_ // 2
    R(f'{name}: expected groups of 8 with 0..6 producers {np.round(G_ * dist, 2).tolist()}; drawn {[d.count(j) for j in range(N_ + 1)]}; '
      f'expected with at least 4 producers {G_ * dist[4:].sum():.2f}, drawn {sum(j >= 4 for j in d)}')
# ---------------------------------------------------------------- Fig. 1: the idea
W, H = 7.2, 5.0
fig_idea = plt.figure(figsize=(W, H)); ax = fig_idea.add_axes([0, 0, 1, 1]); ax.set_xlim(0, W); ax.set_ylim(0, H); ax.axis('off')
ax.text(0.12, H - 0.16, 'A', fontsize=10, fontweight='bold', va='top'); ax.text(0.42, H - 0.17, 'The same producers and the same relatedness, in different groups', fontsize=9, va='top')
SUB = {'random groups': 'relatedness 0', 'clonal mixture': 'relatedness ½: half of\nthe groups are clones', 'members copy one another': 'relatedness ½', 'two founders': 'relatedness ½: each group\ndescends from two founders'}
bw, bh, gap = 0.36, 0.52, 0.055; x_left = 0.18; col_w = (W - 0.30) / 4; y_top = H - 0.72
for q, (name, comp) in enumerate(DRAWN.items()):
    x0 = x_left + q * col_w + (col_w - (4 * bw + 3 * gap)) / 2
    ax.text(x0 + (4 * bw + 3 * gap) / 2, y_top + 0.20, name, fontsize=9, ha='center', va='center')
    for g, j in enumerate(comp):
        gx = x0 + (g % 4) * (bw + gap); gy = y_top - 0.08 - (g // 4) * (bh + gap) - bh; got = j >= 4
        ax.add_patch(FancyBboxPatch((gx, gy), bw, bh, boxstyle='round,pad=0,rounding_size=0.05', fc='#f2f2f2', ec=INK if got else '#b5b5b5', lw=1.5 if got else 0.7, zorder=1))
        order = list(range(N_)) if name != 'two founders' else [0, 2, 4, 1, 3, 5]                 # two founders: the two lineages side by side
        for m in range(N_):
            cx = gx + bw * (0.28 + 0.44 * (m % 2)); cy = gy + bh * (0.80 - 0.30 * (m // 2)); prod = order.index(m) < j if name != 'two founders' else (m % 2 == 0 and j >= 3) or (m % 2 == 1 and j == 6)
            ax.add_patch(Circle((cx, cy), 0.058, fc=PROD if prod else NONPROD, ec='none', zorder=2))
    ax.text(x0 + (4 * bw + 3 * gap) / 2, y_top - 0.08 - 2 * bh - gap - 0.20, SUB[name], fontsize=8, color=MUTED, ha='center', va='top', linespacing=1.15)
yl = y_top - 0.08 - 2 * bh - gap - 0.74
ax.add_patch(Circle((0.62, yl), 0.058, fc=PROD, ec='none')); ax.text(0.75, yl, 'producer', fontsize=8, color=MUTED, va='center')
ax.add_patch(Circle((1.62, yl), 0.058, fc=NONPROD, ec='none')); ax.text(1.75, yl, 'non-producer', fontsize=8, color=MUTED, va='center')
ax.add_patch(FancyBboxPatch((2.95, yl - 0.075), 0.22, 0.15, boxstyle='round,pad=0,rounding_size=0.03', fc='#f2f2f2', ec=INK, lw=1.5))
ax.text(3.26, yl, 'group that obtains a good which needs four producers out of six', fontsize=8, color=MUTED, va='center')
ax.text(0.12, 1.98, 'B', fontsize=10, fontweight='bold', va='top'); ax.text(0.42, 1.97, 'The benefit of a good against the number of producers in the group: linear, or nonlinear in three ways', fontsize=9, va='top')
u = np.linspace(0, 1, 13); uu = np.linspace(0, 1, 200)
SHAPES = [('linear', 'every producer\nadds the same', lambda z: z), ('threshold', 'a minimum\nis needed', lambda z: 1 / (1 + np.exp(-16 * (z - 0.33)))),
          ('saturating', 'the benefit\nlevels off', lambda z: (1 - np.exp(-4 * z)) / (1 - np.exp(-4))), ('harmful in excess', 'too many producers\nreduce it', lambda z: (z / 0.4) * np.exp(1 - z / 0.4))]
for q, (name, note, f_) in enumerate(SHAPES):
    a = fig_idea.add_axes([0.075 + q * 0.236, 0.10, 0.165, 0.185]); a.plot(uu, f_(uu), color=INK, lw=1.3, zorder=2); a.plot(u, f_(u), 'o', ms=2.8, color=FIT, zorder=3)
    a.set_xticks([]); a.set_yticks([]); a.set_xlim(-0.04, 1.04); a.set_ylim(-0.06, 1.1); a.set_title(name, fontsize=9, loc='left', pad=4)
    a.set_xlabel('producers in the group', fontsize=8, labelpad=3)
    if q == 0: a.set_ylabel('benefit', fontsize=8, labelpad=3)
    left = q < 1; a.text(0.04 if left else 0.98, 0.95 if left else 0.06, note, transform=a.transAxes, fontsize=7.5, color=MUTED, ha='left' if left else 'right', va='top' if left else 'bottom', linespacing=1.1)
fig_idea.savefig(os.path.join(OUT, 'fig_idea.png'), dpi=300)
# ---------------------------------------------------------------- Fig. 6: summary diagram
Wd, Hd = 7.2, 5.3
fig_summary = plt.figure(figsize=(Wd, Hd)); ax = fig_summary.add_axes([0, 0, 1, 1]); ax.set_xlim(0, Wd); ax.set_ylim(0, Hd); ax.axis('off')
HELP, HURT, QE = '#d9ecf2', '#f6dbe9', MUTED
def box(cx, cy, w, h, text, fc, ec='none', width=30, size=8):
    ax.add_patch(FancyBboxPatch((cx - w / 2, cy - h / 2), w, h, boxstyle='round,pad=0,rounding_size=0.07', fc=fc, ec=ec, lw=0.8, zorder=2))
    ax.text(cx, cy, textwrap.fill(text, width), fontsize=size, color=INK, ha='center', va='center', linespacing=1.18, zorder=3)
def arrow(p, q, label=None):
    ax.add_patch(FancyArrowPatch(p, q, arrowstyle='-|>', mutation_scale=8, lw=0.9, color=MUTED, shrinkA=0, shrinkB=0, zorder=1))
    if label: ax.text((p[0] + q[0]) / 2, (p[1] + q[1]) / 2, label, fontsize=8, color=MUTED, ha='center', va='center', zorder=3, bbox=dict(fc='white', ec='none', pad=1.2))
xq, wq, hq = 1.28, 2.26, 0.52; ys = [4.86, 3.98, 2.98, 1.34]; xr = 2.95; wr = Wd - 0.20 - xr
box(xq, ys[0], wq, 0.60, 'A public good: does higher relatedness help its producers?', 'white', QE, width=32)
box(xq, ys[1], wq, hq, 'Is the benefit linear?', 'white', QE)
box(xq, ys[2], wq, hq, 'Can the good be harmful in excess?', 'white', QE, width=32)
box(xq, ys[3], wq, hq, 'How do groups form?', 'white', QE)
arrow((xq, ys[0] - 0.30), (xq, ys[1] + hq / 2)); arrow((xq, ys[1] - hq / 2), (xq, ys[2] + hq / 2), 'no'); arrow((xq, ys[2] - hq / 2), (xq, ys[3] + hq / 2), 'no')
box(xr + wr / 2, ys[1], wr, 0.56, 'Every act of cooperation counts the same, and relatedness helps in proportion (Hamilton’s rule).', HELP, width=60)
box(xr + wr / 2, ys[2], wr, 0.92, 'Assortment can lower the frequency of producers or eliminate them, or raise production beyond what is best for the group. In clonal mixtures one comparison decides: whether a group of producers does better than a group of non-producers by more than the cost.', HURT, width=64)
arrow((xq + wq / 2, ys[1]), (xr, ys[1]), 'yes'); arrow((xq + wq / 2, ys[2]), (xr, ys[2]), 'yes')
h3 = 0.92; ya, yb = ys[3] + 0.54, ys[3] - 0.54; xl = 4.22; wl = Wd - 0.20 - xl
box(xl + wl / 2, ya, wl, h3, 'Relatedness never reduces cooperation. How much it helps differs: the cost that a threshold good can bear grows with relatedness in clonal mixtures, and with its square root when relatedness is spread over all groups.', HELP, width=46)
box(xl + wl / 2, yb, wl, h3, 'One founder fewer helps if the benefit is smooth. If it is steep and groups are large, it can raise the tipping point or lower the stable mixture: small changes, which do not eliminate producers.', HURT, width=46)
xm = xq + wq / 2 + 0.16
ax.plot([xq + wq / 2, xm], [ys[3], ys[3]], color=MUTED, lw=0.9); ax.plot([xm, xm], [yb, ya], color=MUTED, lw=0.9); arrow((xm, ya), (xl, ya)); arrow((xm, yb), (xl, yb))
ax.text(xm + 0.09, ya - 0.07, 'clones mixed with random\ngroups, or groups that grow\nby reproduction and\nimmigration', fontsize=7, color=MUTED, ha='left', va='top', linespacing=1.1)
ax.text(xm + 0.09, yb + 0.07, 'a few founders, or a\nqueen with few mates', fontsize=7, color=MUTED, ha='left', va='bottom', linespacing=1.1)
fig_summary.savefig(os.path.join(OUT, 'fig_summary.png'), dpi=300)
```
