## Supplementary material for "Positive assortment can impair the evolution of public goods": core.py

```
"""Core objects for public goods games with assortment.

A population structure is described by the distribution of the number J of producers in a
group of size n. For exchangeable groups that are mixtures of binomials, a local frequency p is
drawn from a mixing distribution mu (support P, weights w, mean x) and members are producers
independently with probability p.

K_C, K_D: numbers of producers among the n - 1 partners of a producer and of a non-producer.
Weights:   D_m = P(K_C >= m-1) - P(K_D >= m),   m = 1..n.
Gradient:  Delta(x) = E[b(K_C + 1)] - c - E[b(K_D)] = sum_m (b(m) - b(m-1)) D_m - c.
"""
import numpy as np
from scipy.stats import binom
from scipy.special import betaln, gammaln
from scipy.optimize import brentq

# ----------------------------------------------------------------------------- partners, weights
def partner_dists(P, w, n, x):
    """Distributions of K_C and K_D (length n) for a binomial mixture with support P, weights w."""
    k = np.arange(n)
    B = binom.pmf(k[None, :], n - 1, np.asarray(P)[:, None])
    pC = (w * P) @ B / x
    pD = (w * (1 - P)) @ B / (1 - x)
    return pC, pD

def partners_from_J(PJ):
    """K_C, K_D from any exchangeable distribution of J on 0..n (need not be a binomial mixture)."""
    n = len(PJ) - 1
    j = np.arange(n + 1)
    x = (j * PJ).sum() / n
    pC = np.array([PJ[k + 1] * (k + 1) / (n * x) for k in range(n)])
    pD = np.array([PJ[k] * (n - k) / (n * (1 - x)) for k in range(n)])
    return pC, pD, x

def weights(pC, pD):
    """D_m = P(K_C >= m-1) - P(K_D >= m), m = 1..n."""
    tC = np.concatenate([np.cumsum(pC[::-1])[::-1], [0.0]])
    tD = np.concatenate([np.cumsum(pD[::-1])[::-1], [0.0]])
    n = len(pC)
    return np.array([tC[m - 1] - tD[m] for m in range(1, n + 1)])

def gradient(b, c, pC, pD):
    b = np.asarray(b, float)
    return pC @ b[1:] - c - pD @ b[:-1]

def relatedness_from_partners(pC, pD):
    k = np.arange(len(pC)); n = len(pC)          # group size n; partners 0..n-1
    return (pC @ k - pD @ k) / (n - 1)

def relatedness_from_J(PJ):
    n = len(PJ) - 1; j = np.arange(n + 1); x = (j * PJ).sum() / n
    pairs = (j * (j - 1) * PJ).sum() / (n * (n - 1))
    return (pairs - x * x) / (x * (1 - x))

# ----------------------------------------------------------------------------- three families
def bb_pmf(k, N, a, b):
    """Beta-binomial pmf, computed in log space."""
    return np.exp(gammaln(N + 1) - gammaln(k + 1) - gammaln(N - k + 1)
                  + betaln(k + a, N - k + b) - betaln(a, b))

def fam_beta(n, x, rho):
    """Beta-binomial groups (Polya urn) with pairwise relatedness rho; returns (pC, pD)."""
    k = np.arange(n)
    if rho <= 0:
        p = binom.pmf(k, n - 1, x); return p, p
    s = (1 - rho) / rho; a, b = x * s, (1 - x) * s
    return bb_pmf(k, n - 1, a + 1, b), bb_pmf(k, n - 1, a, b + 1)

def fam_clonal(n, x, r):
    """Clonal mixture: with probability r the group is clonal, otherwise random."""
    P = np.array([0.0, x, 1.0]); w = np.array([r * (1 - x), 1 - r, r * x])
    return partner_dists(P, w, n, x)

def fam_founder(n, x, f):
    """Groups founded by f random founders; members are random offspring (relatedness 1/f)."""
    F = np.arange(f + 1)
    return partner_dists(F / f, binom.pmf(F, f, x), n, x)

FAMILIES = {'beta': fam_beta, 'clonal': fam_clonal, 'founder': fam_founder}

def group_dist(n, x, fam, par):
    """Distribution of J (0..n) for the beta-binomial or clonal family."""
    j = np.arange(n + 1)
    if fam == 'beta':
        if par <= 0: return binom.pmf(j, n, x)
        s = (1 - par) / par
        return bb_pmf(j, n, x * s, (1 - x) * s)
    if fam == 'clonal':
        return par * np.r_[1 - x, np.zeros(n - 1), x] + (1 - par) * binom.pmf(j, n, x)
    if fam == 'founder':
        F = np.arange(par + 1)
        return sum(binom.pmf(Fi, par, x) * binom.pmf(j, n, Fi / par) for Fi in F)
    raise ValueError(fam)

# ----------------------------------------------------------------------------- dynamics
def grad_fn(b, c, fam, par):
    n = len(b) - 1
    return lambda x: gradient(b, c, *FAMILIES[fam](n, x, par))

def rest_points(b, c, fam, par, G=1500):
    """Interior rest points as (x, 's' or 'u'), and whether x=0 and x=1 are stable."""
    g = grad_fn(b, c, fam, par)
    xs = np.linspace(1e-5, 1 - 1e-5, G); v = np.array([g(x) for x in xs]); out = []
    for i in range(G - 1):
        if v[i] * v[i + 1] < 0:
            out.append((brentq(g, xs[i], xs[i + 1]), 's' if v[i] > 0 else 'u'))
    return out, v[0] < 0, v[-1] > 0

def mean_fitness(b, c, x, fam, par):
    b = np.asarray(b, float)
    if x >= 1 - 1e-12: return b[-1] - c
    if x <= 1e-12: return b[0]
    return group_dist(len(b) - 1, x, fam, par) @ b - c * x

# ----------------------------------------------------------------------------- large founder groups
def founder_limit_gradient(phi, f, c, x):
    """Limit of the gradient in founder groups as colony size -> infinity (Eq. 5 of the main text)."""
    j = np.arange(f)
    return binom.pmf(j, f - 1, x) @ (phi((j + 1) / f) - phi(j / f)) - c

def founder_limit_rest(phi, f, c, G=4000):
    xs = np.linspace(1e-6, 1 - 1e-6, G)
    g = np.array([founder_limit_gradient(phi, f, c, x) for x in xs]); out = []
    for i in range(G - 1):
        if g[i] * g[i + 1] < 0:
            out.append((brentq(lambda x: founder_limit_gradient(phi, f, c, x), xs[i], xs[i + 1]),
                        's' if g[i] > 0 else 'u'))
    return out, g[0] < 0, g[-1] > 0

def step(u0):
    """Threshold benefit phi(u) = 1 if u > u0, 0 if u < u0, and 1/2 exactly at u0 (within a
    floating-point tolerance). The 1/2 matters only where phi is evaluated at u0 itself in a
    large-colony limit (founder_limit_gradient, and the analogous sum for mates): when the
    threshold is an exact multiple of 1/f, the two differences phi((j+1)/f) - phi(j/f) that
    straddle it must each carry half the jump, or the limit of the exact finite-n weight is
    not recovered (SI Appendix, Proposition 7)."""
    def phi(u):
        u = np.asarray(u, dtype=float)
        return np.where(u > u0 + 1e-9, 1.0, np.where(u < u0 - 1e-9, 0.0, 0.5))
    return phi

def threshold_index(u0, n):
    """Smallest integer m with m >= u0 * n, robust to floating-point error (e.g. 0.17 * 600)."""
    return int(np.ceil(round(u0 * n, 9)))

# ----------------------------------------------------------------------------- benefit functions
def ricker(n, ustar, k):
    u = np.arange(n + 1) / n
    return (u / ustar) ** k * np.exp(k * (1 - u / ustar))

def optimal_range(n=12, lo=3, hi=5):
    return np.array([1.0 if lo <= j <= hi else 0.0 for j in range(n + 1)])

def warburg(n=50, d=0.5, s1=10, h1=0.3, y=2, s2=10, h2=0.5):
    """Self-poisoning benefit of Archetti (2014): normalised piecewise logistic."""
    l1 = lambda jj: 1 / (1 + np.exp(s1 * (h1 - (jj / n) / d)))
    l2 = lambda jj, yy: yy / (1 + np.exp(s2 * (h2 - ((jj / n - d) / (1 - d)))))
    dn = d * n; b = np.empty(n + 1)
    for jj in range(n + 1):
        if jj < dn: b[jj] = (l1(jj) - l1(0)) / (l1(dn) - l1(0))
        else: b[jj] = 1 - (l2(jj, y) - l2(dn, y)) / (l2(n, 1) - l2(dn, 1))
    return b

def logistic_normalised(sigma, h):
    l0, l1 = 1 / (1 + np.exp(sigma * h)), 1 / (1 + np.exp(-sigma * (1 - h)))
    return lambda u: (1 / (1 + np.exp(-sigma * (np.asarray(u) - h))) - l0) / (l1 - l0)
```
