## Supplementary material for "Positive assortment can impair the evolution of public goods": mk1986.py

```
"""Matessi & Karlin (1986) sib-intruder model, diploid sibs, altruist allele A1 recessive [R1].
Genotypes 0=A0A0, 1=A0A1, 2=A1A1. Residents (prob alpha) are offspring of one random mating pair;
intruders (1-alpha) are random newborn (Hardy-Weinberg). A1A1 residents express altruism with prob p,
A1A1 intruders with prob q. Global fitness (generalized CCF model, a=0):
  phi_S(theta) = 1 + b h(theta),  phi_A(theta) = 1 + b h(theta) - c,  h = theta/(1+m theta).
Fixation of A1 is stable iff a rare A0 allele declines."""
import numpy as np
mend = {}
G = [(0,0),(0,1),(1,1)]  # alleles: 0=A0, 1=A1
for i,g1 in enumerate(G):
    for j,g2 in enumerate(G):
        off=np.zeros(3)
        for a in g1:
            for b_ in g2:
                off[a+b_] += 0.25
        mend[i,j]=off
def step(U, alpha, p, q, b, c, m):
    v = U[1]/2 + U[2]                       # A1 allele freq
    HW = np.array([(1-v)**2, 2*v*(1-v), v**2])
    h = lambda t: t/(1+m*t)
    out = np.zeros(3)
    for i in range(3):
        for j in range(3):
            Q = U[i]*U[j]
            if Q == 0: continue
            off = mend[i,j]
            theta = alpha*p*off[2] + (1-alpha)*q*HW[2]
            fS = 1 + b*h(theta); fA = fS - c
            res = alpha*off*np.array([fS, fS, p*fA+(1-p)*fS])
            intr = (1-alpha)*HW*np.array([fS, fS, q*fA+(1-q)*fS])
            out += Q*(res+intr)
    return out/out.sum()
def fixation_stable(alpha, p, q, b, c, m, eps=1e-5, gens=400):
    U = np.array([0, 2*eps, 1-2*eps])        # rare A0 in heterozygotes
    U = U/U.sum()
    u0 = U[0] + U[1]/2
    for _ in range(gens):
        U = step(U, alpha, p, q, b, c, m)
    u1 = U[0] + U[1]/2
    return u1 < u0, u1/u0

def rate(alpha, p, q, b, c, m, eps=1e-7, gens=200):
    """Growth rate of a rare non-altruist allele near fixation of altruism, with the perturbation
    renormalised every generation to avoid underflow."""
    U = np.array([0, 2 * eps, 1 - 2 * eps]); lam = None
    for _ in range(gens):
        V = step(U, alpha, p, q, b, c, m)
        u_old = U[0] + U[1] / 2; u_new = V[0] + V[1] / 2; lam = u_new / u_old
        pert = V[:2] * (eps / u_new); U = np.array([pert[0], pert[1], 1 - pert.sum()])
    return lam

def critical_bc(alpha, m, q=0.0, p=1.0, c=0.01, lo=0.5, hi=5000):
    """Critical benefit-to-cost ratio for stable fixation of the altruist allele (bisection)."""
    if rate(alpha, p, q, hi * c, c, m) >= 1: return np.inf
    for _ in range(40):
        mid = (lo + hi) / 2
        if rate(alpha, p, q, mid * c, c, m) < 1: hi = mid
        else: lo = mid
    return hi
```
