## Supplementary material for "Positive assortment can impair the evolution of public goods": plotstyle.py

```
import matplotlib
matplotlib.use('Agg')
import matplotlib.pyplot as plt
TEAL, ORANGE, PURPLE, INK, MUTED = "#00907A", "#D95F02", "#7570B3", "#222222", "#888888"
# Colour convention of the public goods papers: producers blue, non-producers gold, fitness pink.
PROD, PROD_DARK, PROD_LIGHT, PROD_PALE = "#1f84a6", "#135a72", "#57a5bf", "#b9dce6"
NONPROD = "#b8892a"
FIT, FIT_DARK, FIT_LIGHT = "#c8417f", "#8f2a5a", "#d9739f"
GREY = "#7a7a7a"
plt.rcParams.update({'font.family': ['Inter', 'DejaVu Sans'], 'font.size': 9, 'axes.spines.top': False,
                     'axes.spines.right': False, 'axes.edgecolor': MUTED, 'xtick.color': INK,
                     'ytick.color': INK, 'axes.labelcolor': INK, 'lines.linewidth': 2})
```
