## Supplementary material for "Positive assortment can impair the evolution of public goods": structures.py

```
"""Further population structures: colonies of a queen with several mates, and group fission."""
import numpy as np
from scipy.stats import binom, hypergeom

def patriline_mixture(f, q, mode='add'):
    """Local frequency p of producers among the workers of a colony headed by a diploid queen
    mated with f haploid males; q is the allele frequency. Given the queen's number of copies Q
    and the number M of males carrying the allele, workers are independent with probability p.
    mode: 'add' (produce with probability copies/2), 'dom' (dominant), 'rec' (recessive)."""
    Q, M = np.meshgrid(np.arange(3), np.arange(f + 1), indexing='ij'); Q = Q.ravel(); M = M.ravel()
    a, b = Q / 2, M / f
    p = {'add': (a + b) / 2, 'dom': 1 - (1 - a) * (1 - b), 'rec': a * b}[mode]
    w = binom.pmf(Q, 2, q) * binom.pmf(M, f, q)
    return p, w

def J_from_mixture(n, p, w):
    j = np.arange(n + 1)
    return (w[:, None] * binom.pmf(j[None, :], n, p[:, None])).sum(0)

def large_colony_gradient(p, w, phi, c):
    """Limit of the gradient as colony size -> infinity: E[(p - x) phi(p)] / (x (1 - x)) - c."""
    x = (p * w).sum()
    return ((p - x) * phi(p) * w).sum() / (x * (1 - x)) - c, x

def fission_kernel(n, x, m=0.0):
    """One cycle: each member reproduces once (group of 2n), the group splits at random into two
    groups of n (hypergeometric), then each member is replaced with probability m by an immigrant
    that is a producer with probability x. Returns the transition matrix on J = 0..n."""
    P = np.zeros((n + 1, n + 1)); k = np.arange(n + 1)
    for j in range(n + 1):
        split = hypergeom.pmf(k, 2 * n, 2 * j, n); out = np.zeros(n + 1)
        for i in range(n + 1):
            if split[i] < 1e-300: continue
            a = binom.pmf(np.arange(i + 1), i, (1 - m) + m * x)
            b = binom.pmf(np.arange(n - i + 1), n - i, m * x)
            out += split[i] * np.convolve(a, b)
        P[j] = out
    return P

def stationary(P):
    w, v = np.linalg.eig(P.T)
    s = np.real(v[:, np.argmin(abs(w - 1))]); return s / s.sum()
```
