## Supplementary material for "Positive assortment can impair the evolution of public goods": vd.py

```
"""Volunteer's dilemma: mixed strategies (relatedness as a weight) and pure strategies with assortment."""
import numpy as np
from scipy.special import poch
from scipy.optimize import brentq

def vd_mixed(n, cL, r):
    """Archetti (2009): equilibrium probability of volunteering z* and provision 1 - (1 - z*)^n."""
    z = 1 - (cL / (1 + (n - 1) * r)) ** (1 / (n - 1)) if cL < 1 + (n - 1) * r else 1.0
    return z, 1 - (1 - z) ** n

def vd_pure_beta(n, cL, rho):
    """Beta-binomial groups: stable frequency of volunteers and provision 1 - (1 - x) c/L."""
    if rho == 0: f = lambda x: (1 - x) ** (n - 1) - cL
    else:
        s = (1 - rho) / rho
        f = lambda x: (1 + (n - 1) * rho) * poch((1 - x) * s + 1, n - 1) / poch(s + 2, n - 1) - cL
    if f(1 - 1e-12) > 0: return 1.0, 1.0
    x = brentq(f, 1e-12, 1 - 1e-12); return x, 1 - (1 - x) * cL

def vd_pure_clonal(n, cL, r):
    v = (cL - r) / (1 - r)
    if v <= 0: return 1.0, 1.0
    x = 1 - v ** (1 / (n - 1)); return x, 1 - (1 - x) * cL
```
