## Supplementary figures and images for "Positive assortment can impair the evolution of public goods"

### fig1_weights.png

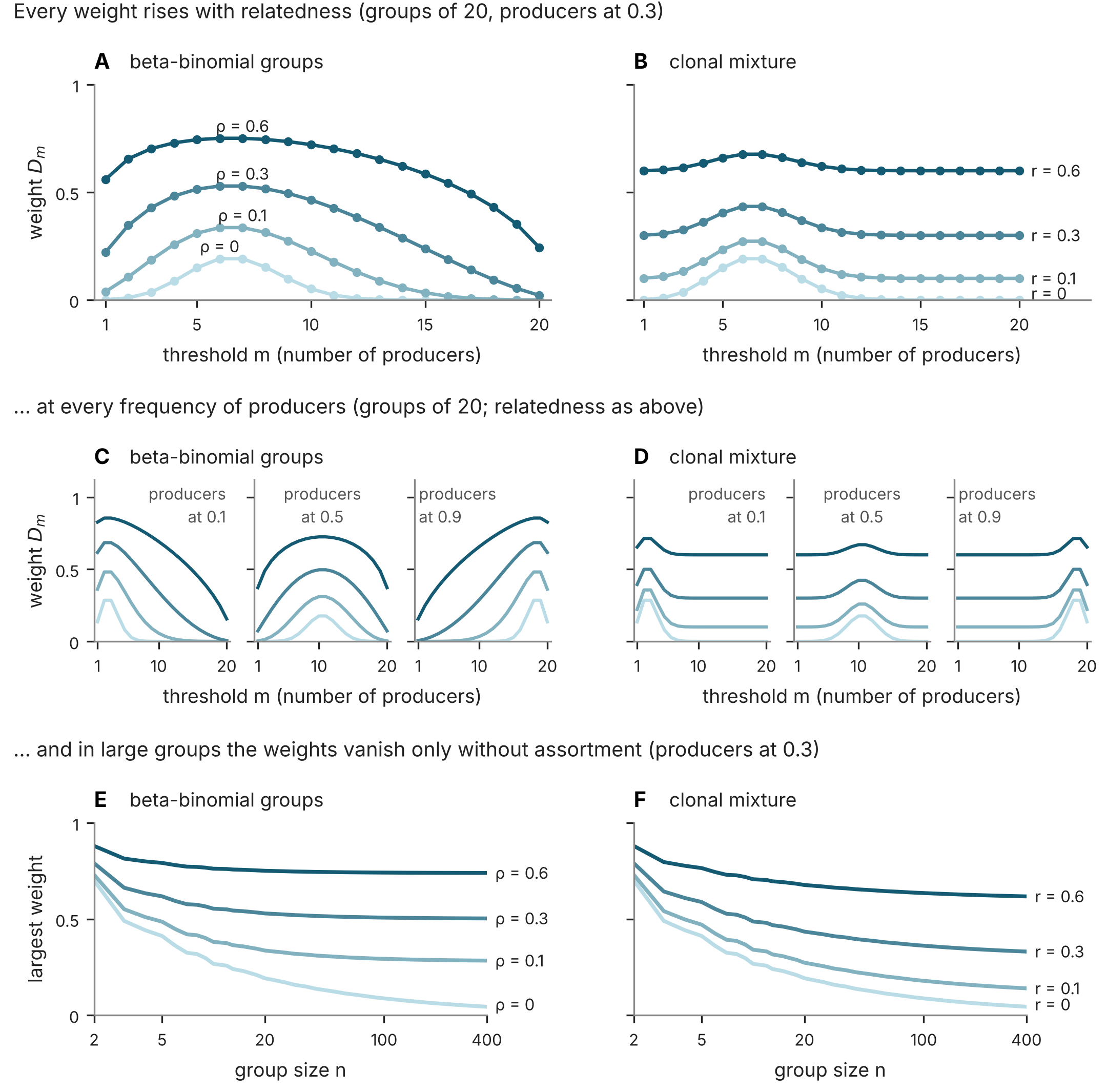

### fig2_founders.png

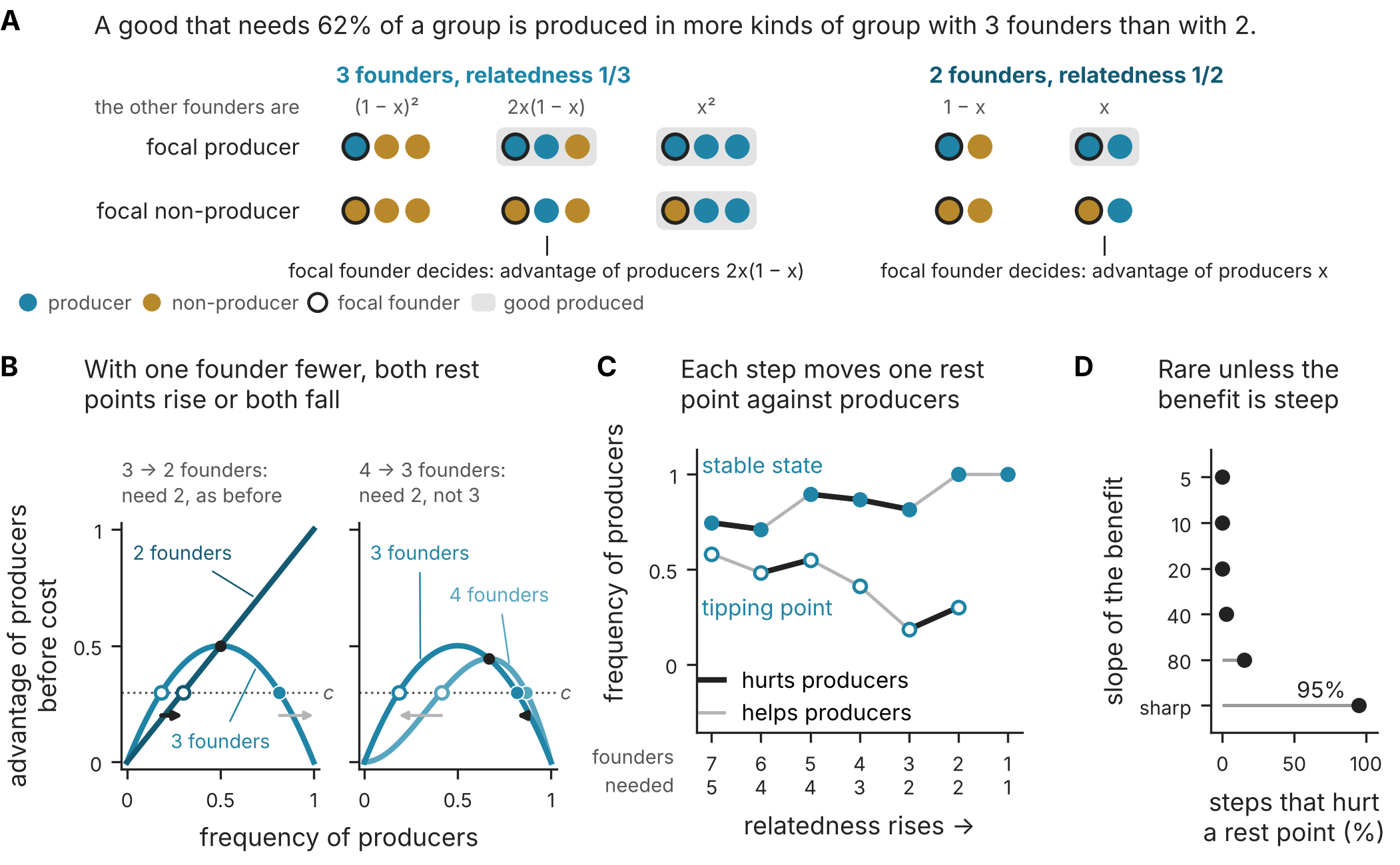

### fig3_declining_benefits.png

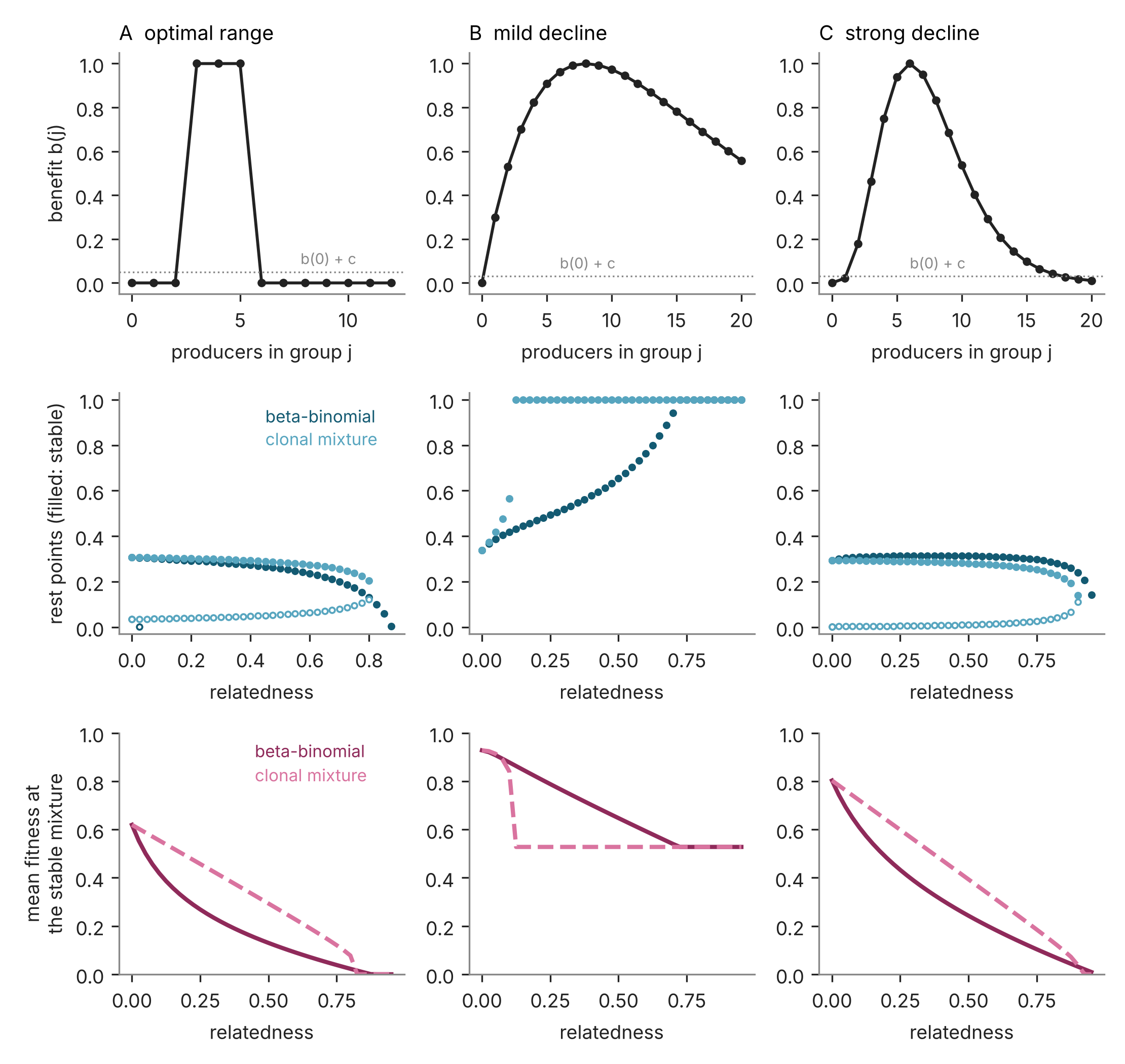

### fig4_largest_cost.png

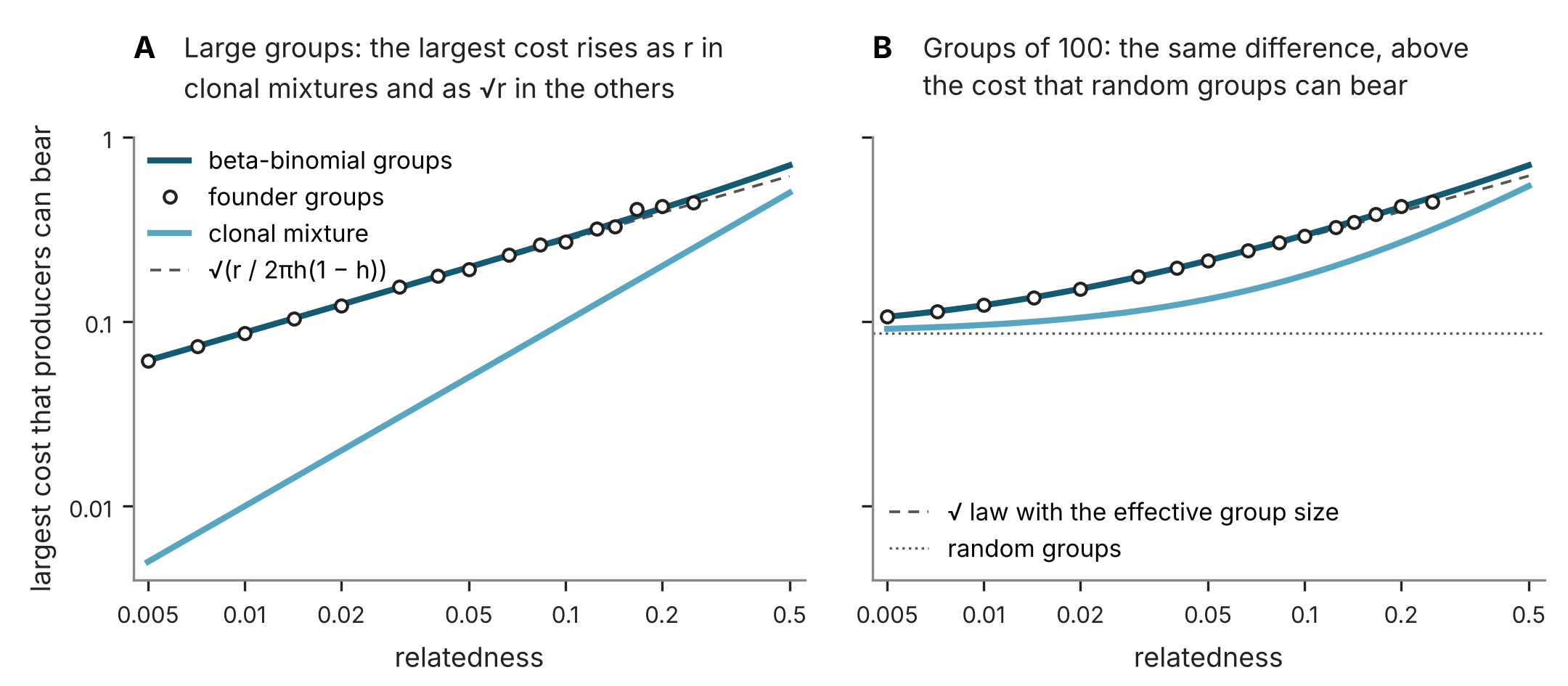

### fig_idea.png

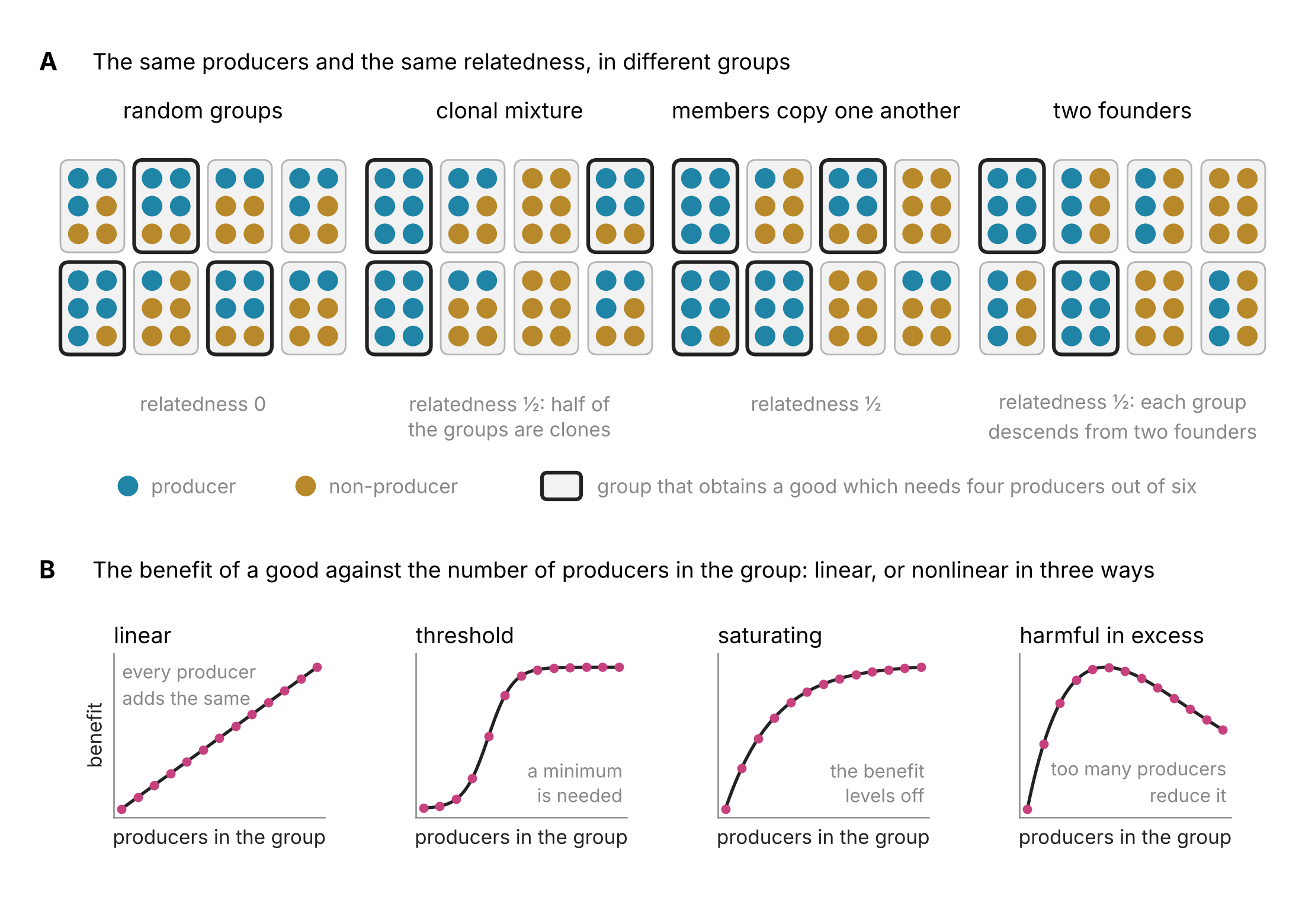

### fig_summary.png

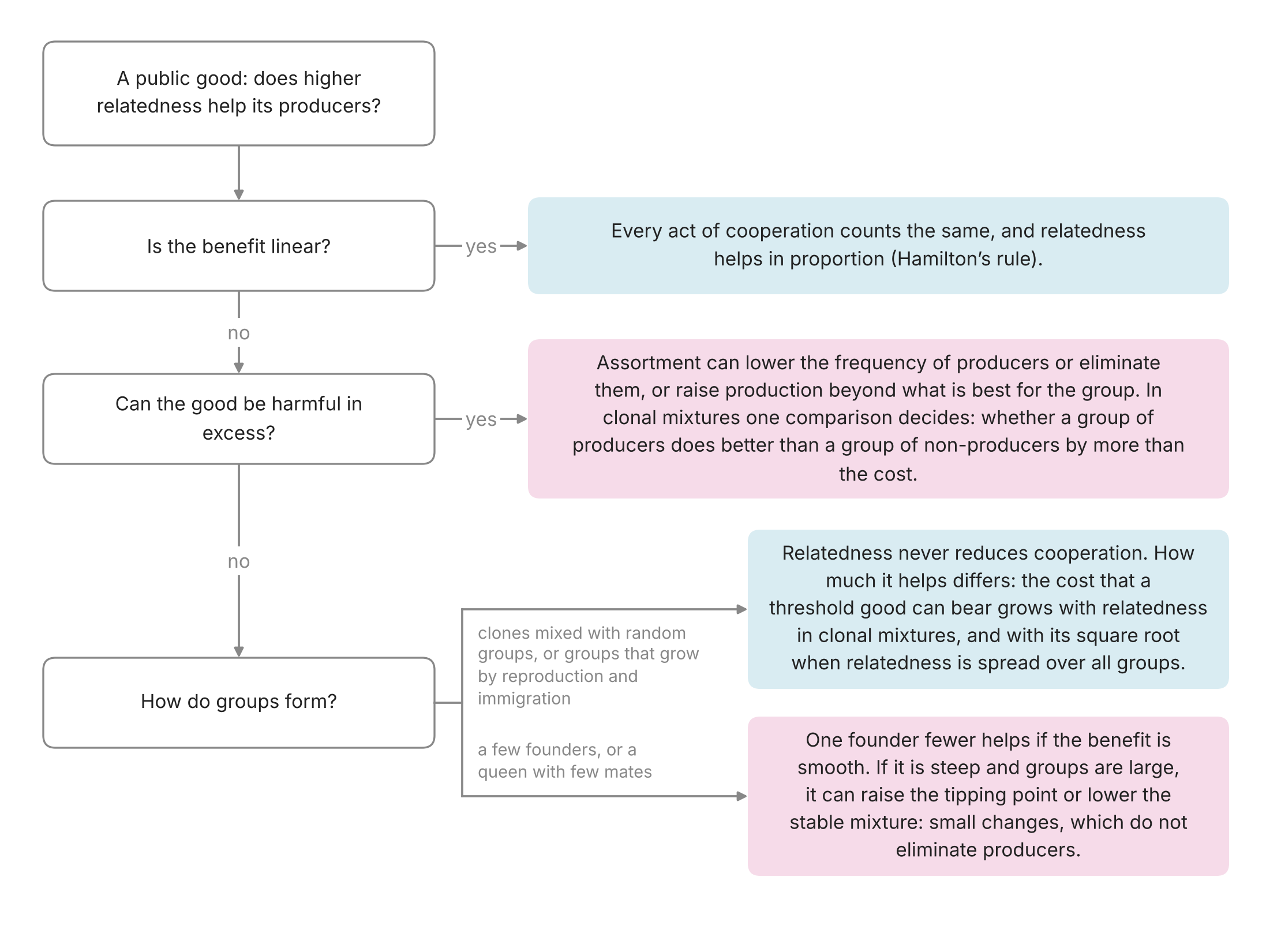

### figS1_warburg.png

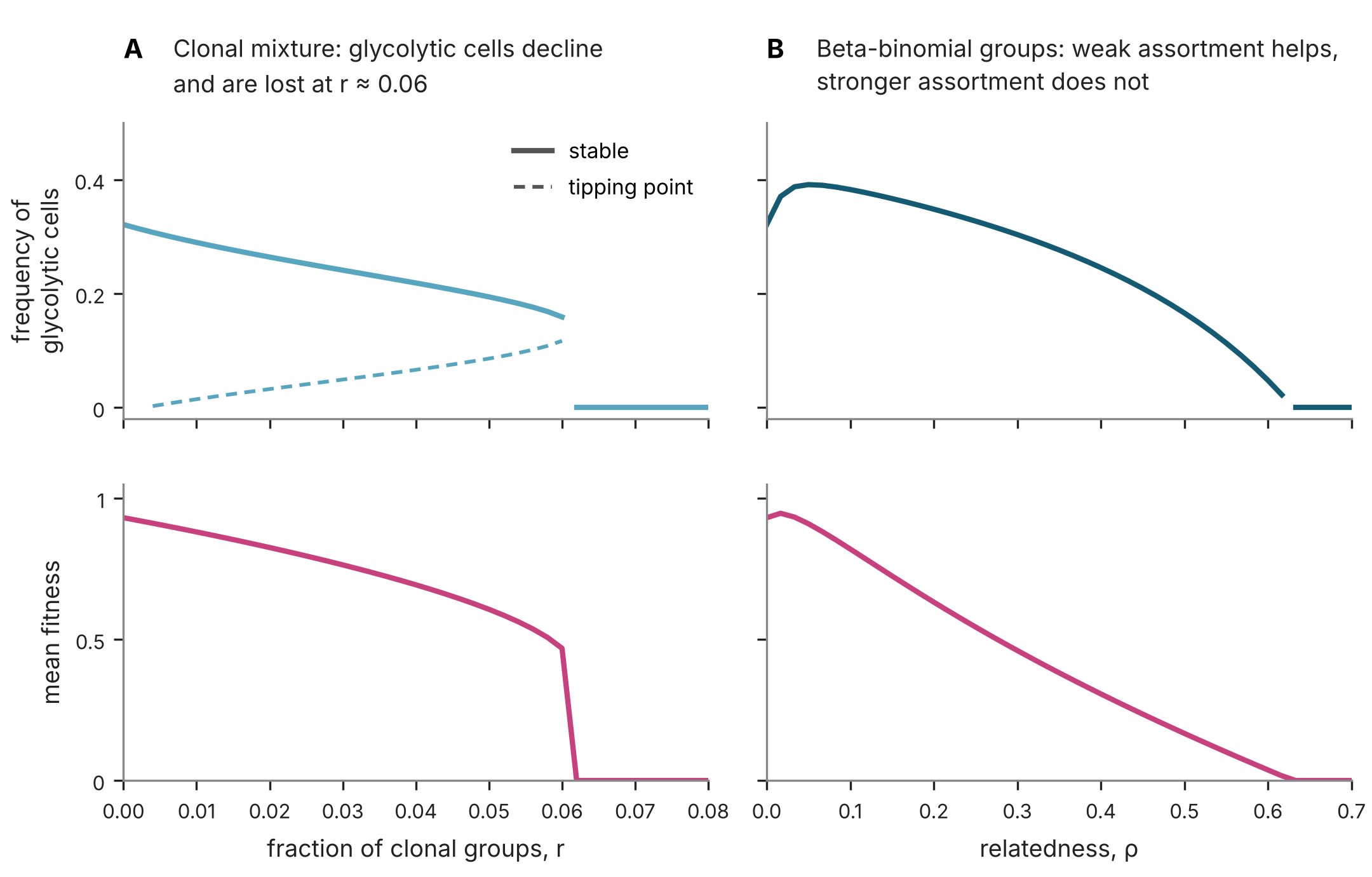

### figS2_founder_weights.png

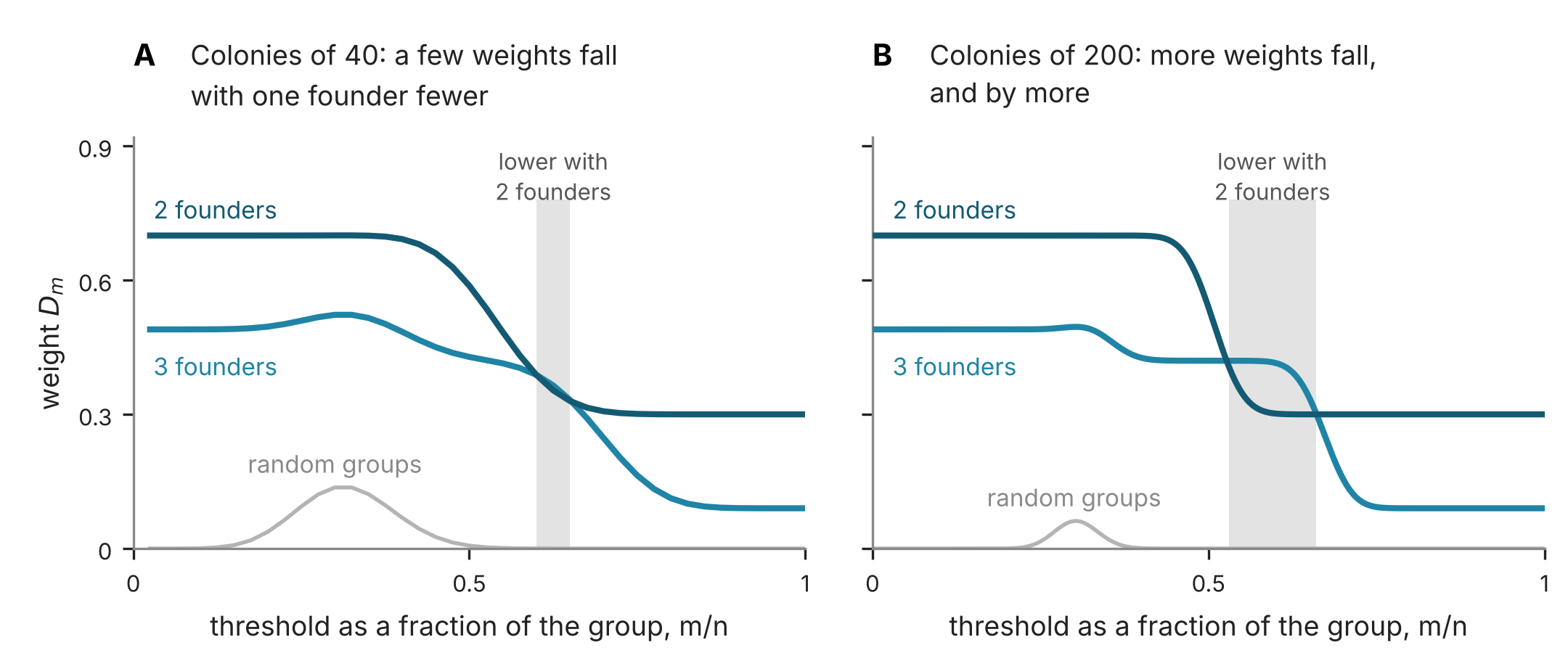

### figS3_slope.png

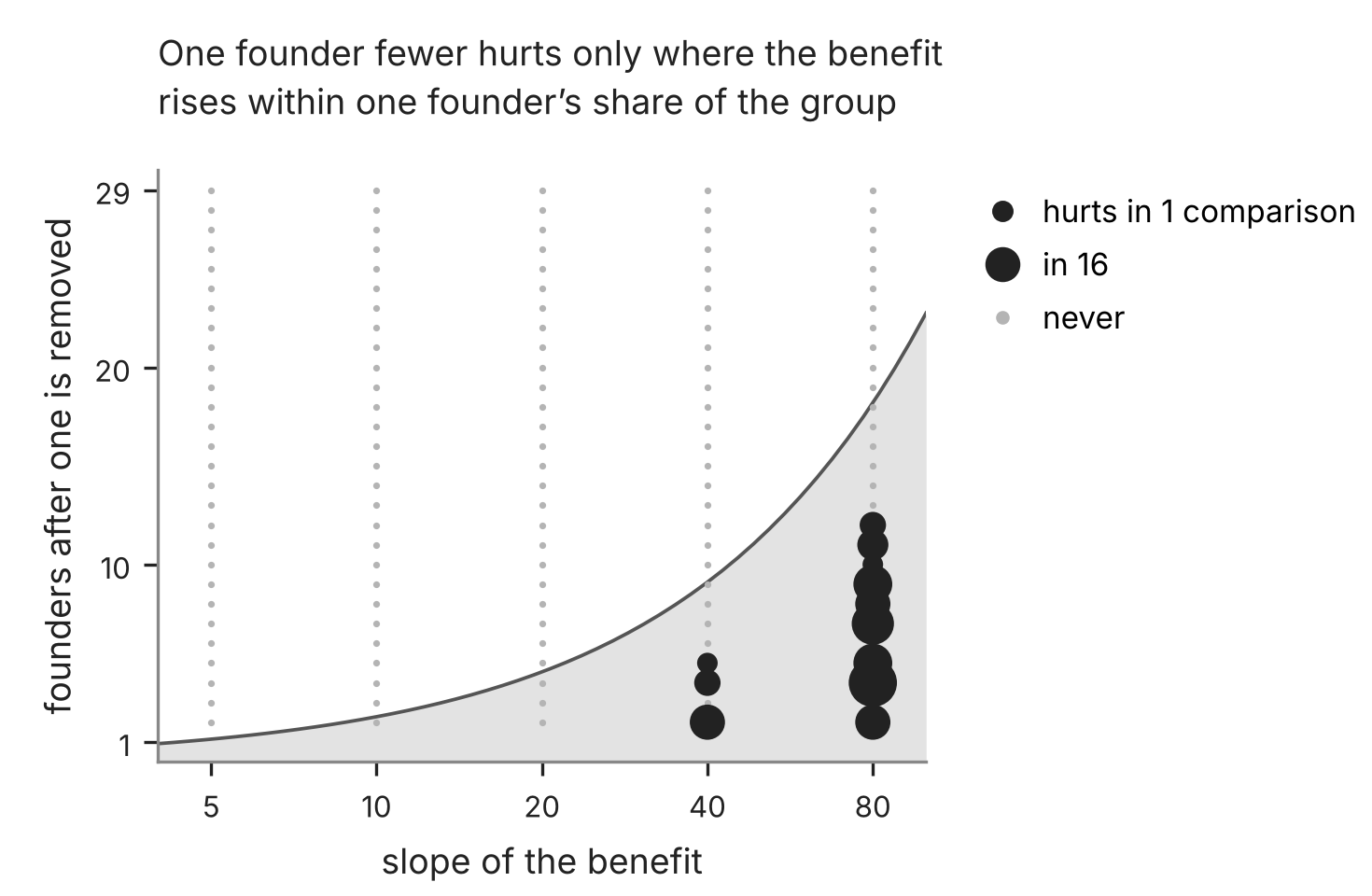

### figS4_rule_map.png

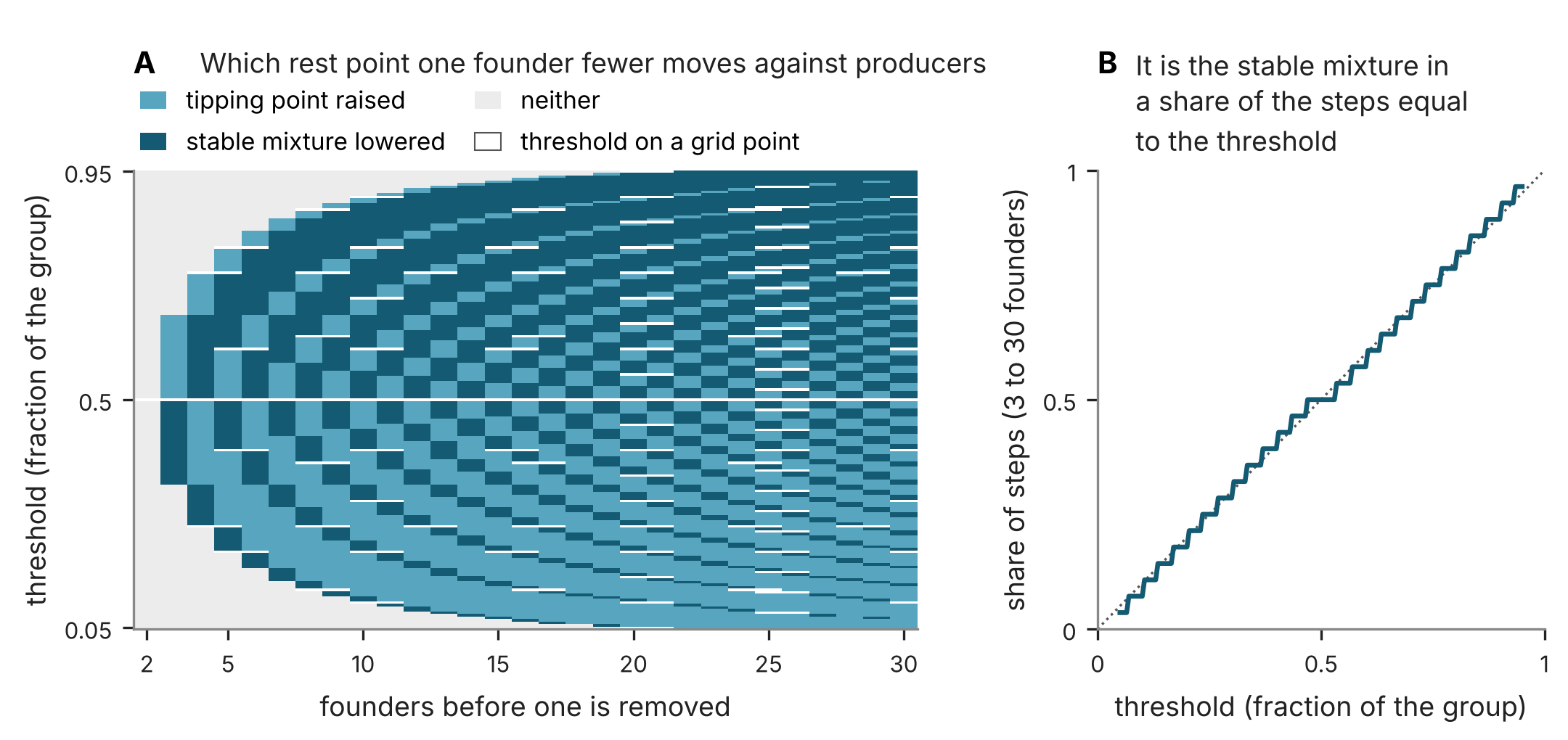

### figS5_colonies_mates.png

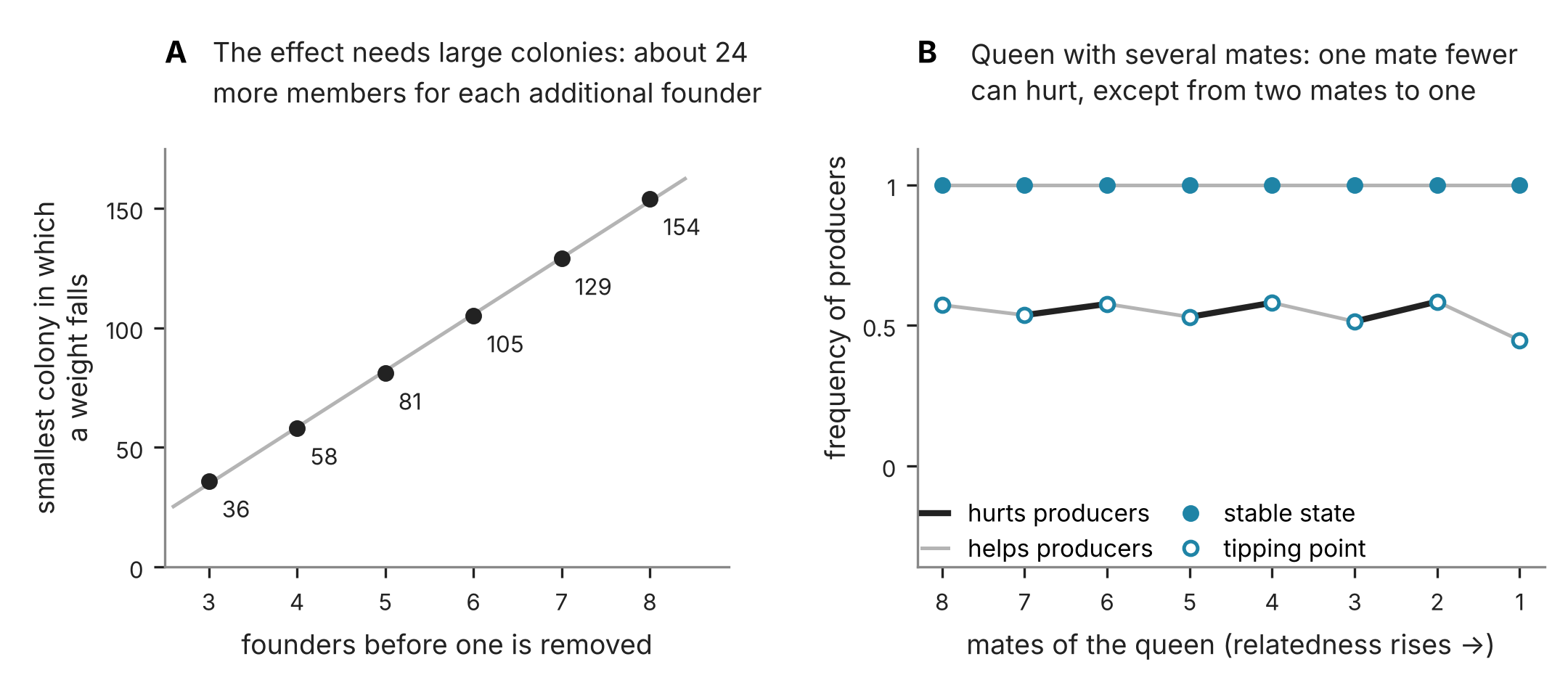

### figS6_provision.png

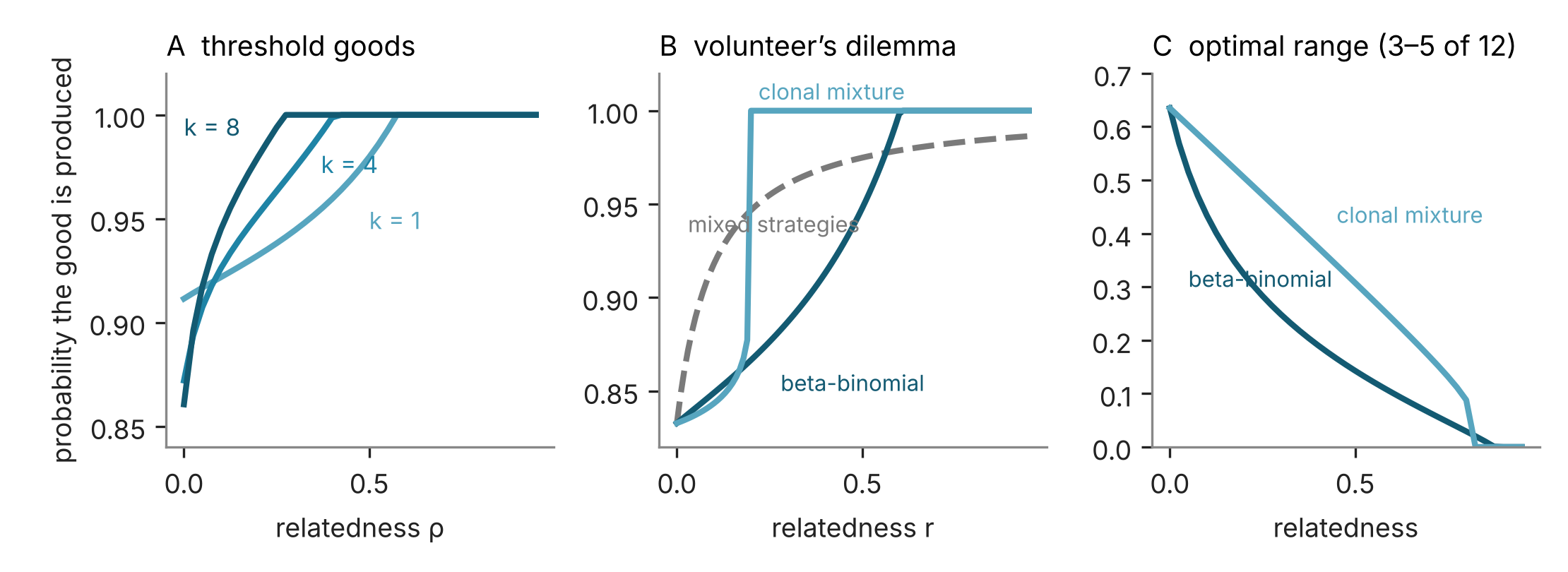

### figS7_matessi_karlin.png

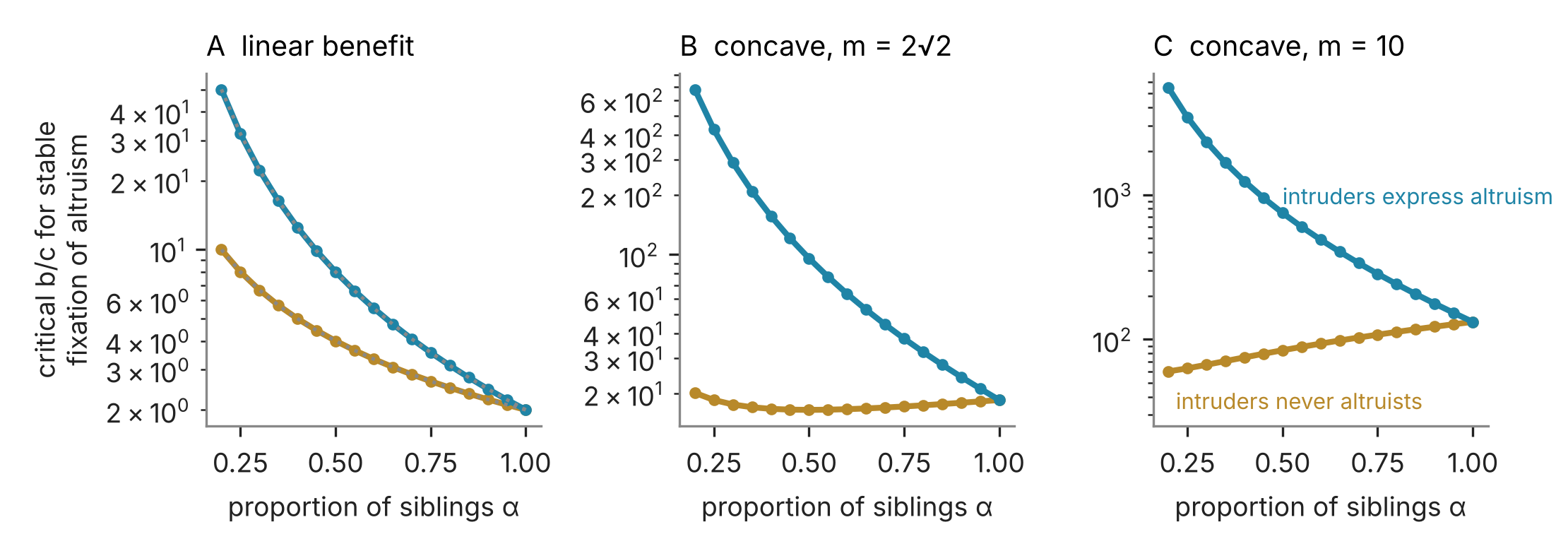
